# Genetic variation in root-crown traits and selection potential for white lupin as a dual-purpose grain and cover crop

**DOI:** 10.64898/2026.12.23.776465

**Authors:** Oluwaseye Gideon Oyebode, Mark Philip Castillo, Francis Manze, Sajid Hanif, Jagdeep Singh, Alvaro Sanz-Saez, Marnin Wolfe

## Abstract

White lupin (*Lupinus albus* L.) could combine grain production with root-mediated ecosystem services, but the genetics of its field root traits are poorly known. Root crowns of 230 accessions were phenotyped by shovelomics over two seasons on a sandy Ultisol, and 205 lines were genotyped. Root tips, maximum root number, number of holes, shallow angle frequency and average orientation had significant genetic variance across seasons (*P* < 0.05; *H²* = 0.17–0.25); diameter and fineness traits were mostly season-specific. Within plant type, grain yield was positively correlated with shallow angle frequency (*r* = 0.20) and negatively with root number and branching (*r* = −0.23 to −0.16). Plant type, not root traits, explained most variation in seed weight (62%) and alkaloid status (71%). To combine root traits linked to phosphorus (P) acquisition and erosion control on weathered, P-fixing soils, a Smith–Hazel Acid-soil Ecosystem-Service Potential Index (AESPI) of nine traits was built (*H²* = 0.28). GWAS found no stable loci, and genomic prediction accuracy for the index was low for AESPI. Selecting the top 20% in one season raised the AESPI by 0.36–0.39 SD in the other with no detectable change in grain yield. Soil-service root traits can thus be selected without a detectable yield penalty: shallow rooting and the AESPI are phenotypic selection targets for developing white lupin as a dual-purpose grain and cover crop, whereas marker-based selection will need larger panels.

**Plain Language Summary:** White lupin is a winter legume that can produce protein-rich grain while its roots protect the soil, fix nitrogen, and mobilize phosphorus. Roots of 230 white lupin lines were dug from field plots in Alabama in two seasons and compared with grain yield and DNA markers. Most root features changed from one season to the next, but a few were consistent, including the share of roots growing at shallow angles. Lines with more shallow roots and fewer, less branched roots tended to yield slightly more grain. A combined root score built from published links between roots and soil services was consistent across the two seasons, and selecting on it improved the score with no detectable change in grain yield. DNA markers could not yet predict the root score. These root features may be selected in the field alongside grain yield, once confirmed in other seasons and sites.

**Core Ideas:**

- Five count and angle root traits showed nominal genetic variance across two seasons.
- Shallow angle frequency was positively associated with grain yield within plant type.
- Plant type, not root architecture, accounted for seed weight and alkaloid status.
- A Smith–Hazel root index was heritable; selection caused no detectable yield change.
- GWAS found no stable loci, and genomic prediction accuracy for the index was low.

## 1. Introduction

In many annual cropping systems, soil left bare during winter fallow loses sediment and nutrients that degrade downstream water quality (Dabney et al., 2001). In the southeastern U.S.A., highly weathered soils bind phosphorus (P) to iron and aluminum oxides, while repeated poultry-litter applications build legacy P near the surface, where it is vulnerable to loss (Chakraborty et al., 2021; Waldrip et al., 2023). Conservation practices that avoid, control, or trap nutrient and sediment losses can reduce these losses (Osmond et al., 2019), and cover crops, which keep living roots in the soil through winter, are among the most effective. Yet cover crops are grown on a small share of U.S. cropland, although their use increased by 50% between 2012 and 2017 (Wallander et al., 2021), and farmers most often cite establishment cost and the lack of a direct financial return as reasons for not planting them (SARE/CTIC/ASTA, 2023). A winter crop that yields a marketable harvest while protecting the soil would lower this barrier.

Cover crops increase soil organic carbon, improve soil structure and infiltration, and recycle nutrients (Blanco-Canqui et al., 2015); they reduce nitrate leaching, most strongly on sandy soils and Ultisols (Thapa et al., 2018; Nouri et al., 2022), and have retained more P in the surface of sandy southeastern Ultisols (Ye et al., 2020). Roots contribute to many of these services by capturing nutrients that would otherwise leach, binding soil aggregates, creating channels for water and supplying carbon to soil (Freschet et al., 2021). Freschet et al. (2021) proposed that a small, functionally justified set of root traits can represent processes that are difficult to measure directly: for instance, root length and branching in topsoil determine how much soil is explored for immobile nutrients such as P (Lynch & Brown, 2001), and fine roots reinforce soil against erosion. Griffiths et al. (2022) applied this reasoning to cover crops and proposed that breeding could optimize root traits for specific services, and cover-crop cultivars differ in root architecture in ways that could guide such breeding (Wong et al., 2024). This requires knowing which root traits vary genetically, whether genotype rankings persist across environments, and whether the traits can be selected without reducing grain performance.

Winter-type white lupin (WL; *Lupinus albus* L., 2n = 50; Xu et al., 2020) is a candidate dual-purpose winter crop. Its seed contains up to 44% protein (Lucas et al., 2015), and the sweet-low alkaloid type can be grazed or harvested as forage (Bhardwaj et al., 2010). As a legume, it fixes N for the following crop: in a white lupin-winter wheat rotation, lupin fixed 111 kg N ha⁻¹, and wheat took up about 20% of the N in lupin residues in the first year (Kalembasa et al., 2020).

Under low P, WL forms cluster roots that release carboxylates and mobilize P from sparingly soluble forms (Lambers et al., 2013), which can improve the P nutrition of neighboring crops (Cu et al., 2005). Because it combines this P mobilization with symbiotic N fixation, WL is the model species for studying cluster roots and nutrient acquisition (Pueyo et al., 2021). Exudation alone, however, does not explain genotypic differences: among WL accessions, variation in P acquisition was unrelated to carboxylate release, cluster-root formation, or rhizosphere pH (Pearse et al., 2008), pointing to root architecture as an additional contributor. WL could therefore link a grain or forage income to nutrient retention and soil protection, provided cultivars combine competitive grain yield with suitable root systems.

Breeding for soil-based ecosystem services faces a phenotyping problem, because P mobilization and soil conservation cannot be measured on hundreds of breeding plots. Trait-based ecology uses measurable traits as indicators of the functions they drive (Garnier & Navas, 2012; Freschet et al., 2021), and researchers have used this approach to choose cover-crop species (Damour et al., 2015; Tribouillois et al., 2015). Shovelomics, the excavation and imaging of root crowns, now allows hundreds of field plots to be phenotyped (Trachsel et al., 2011; Burridge et al., 2016), and RhizoVision Explorer (RVE) extracts standardized traits from crown images (Seethepalli et al., 2020, 2021). Chromosome-scale reference genomes are available for WL (Hufnagel et al., 2020; Xu et al., 2020). Genome-wide association studies (GWAS) in WL have addressed anthracnose resistance (Alkemade et al., 2022; Schwertfirm et al., 2024), seed alkaloids and protein (Schwertfirm et al., 2024), calcareous-soil adaptation (Annicchiarico et al., 2023), drought (Pecetti et al., 2023) and frost (Nazzicari et al., 2025), but not root architecture. Field root traits are plastic, and whether genotype rankings for root crown traits persist across seasons in WL is not known. WL panels also combine determinate and indeterminate plant types that differ in growth habit, seed traits and alkaloid status, and root–yield relationships estimated across both types may reflect plant type rather than genetic variation within types.

Combining root traits with grain yield in selection raises a second problem. A single service depends on several traits (Lavorel & Garnier, 2002; Damour et al., 2015), and several services are expected from one cover crop (Finney & Kaye, 2017), so traits must be combined into one criterion. A practical route is to start from the ecosystem service most needed in the target system, select the root traits functionally linked to that service, and combine them in a selection index (Freschet et al., 2021). The Smith–Hazel index does this by weighting traits according to their economic value and their genetic and phenotypic (co)variances (Smith, 1936; Hazel, 1943; Céron-Rojas & Crossa, 2022), so traits with little repeatable genetic variance receive little weight. An index also allows root-weighted selection to be compared with selection for grain yield alone or with grain yield held constant, and its value depends on heritability and on responses that hold across seasons (Holland et al., 2003). Genomic prediction could make such an index usable in breeding (Griffin et al., 2025), but its accuracy should be judged against plant-type and phenotype-only baselines (Werner et al., 2020). Root-phenotyping reviews stress the need to connect root measurements to functions and to realistic breeding decisions (Griffiths et al., 2022; Griffin et al., 2025).

Although evaluated at one Alabama site, this study addresses a broader breeding problem: how to use field-measurable root traits in dual-purpose legumes when accession rankings shift between seasons and plant type confounds root–yield relationships. The two-season evaluation, with plant-type-conditioned correlations and a genetically weighted root index, can inform root-trait selection in WL and other winter legumes, whereas the soil-service value of the index requires direct field validation.

The goal of this study was to assess whether field root crown traits measured by shovelomics and RVE can support dual-purpose WL breeding. The objectives were to (1) estimate the genetic variance, heritability and between-season stability of 31 root crown traits, grain yield and 100-seed weight; (2) quantify the phenotypic and genetic relationships of root traits with grain yield, 100-seed weight and alkaloid status, across and within plant types; (3) describe population structure and linkage disequilibrium in the panel and test marker-based signal for root and positive-control traits by SNP heritability and GWAS; and (4) build an ecosystem-service potential index from literature-defined root traits with Smith–Hazel weights, and evaluate its heritability, expected and realized responses to selection with grain yield, and genomic predictability.

## 2. Materials and Methods

### 2.1 Plant material and field trials

The study evaluated a panel of 232 WL accessions of determinate and indeterminate plant types, including advanced breeding lines from the Auburn University program and plant introductions from the USDA National Plant Germplasm System (NPGS) (passport data in the data repository; see Data Availability Statement). Two hundred accessions were evaluated in 2023 (Year 1). In 2024 (Year 2), 32 accessions with poor seed were replaced with 32 others, so 200 accessions were again evaluated, and 168 were tested in both seasons.

The 2023 trial was planted on 28 Nov. 2023 and harvested on 19 June 2024, and the 2024 trial was planted on 11 Nov. 2024 and harvested on 22 June 2025, both at the Alabama Agricultural Experiment Station E.V. Smith Research Center, Plant Breeding Unit, Tallassee, Alabama (32.49°N, 85.89°W), on a Wickham sandy loam soil (Figure 1A and B). Daily weather data were obtained from NASA POWER with the EnvRtype R package (Costa-Neto et al., 2021; Figure S1).

**Figure 1.**
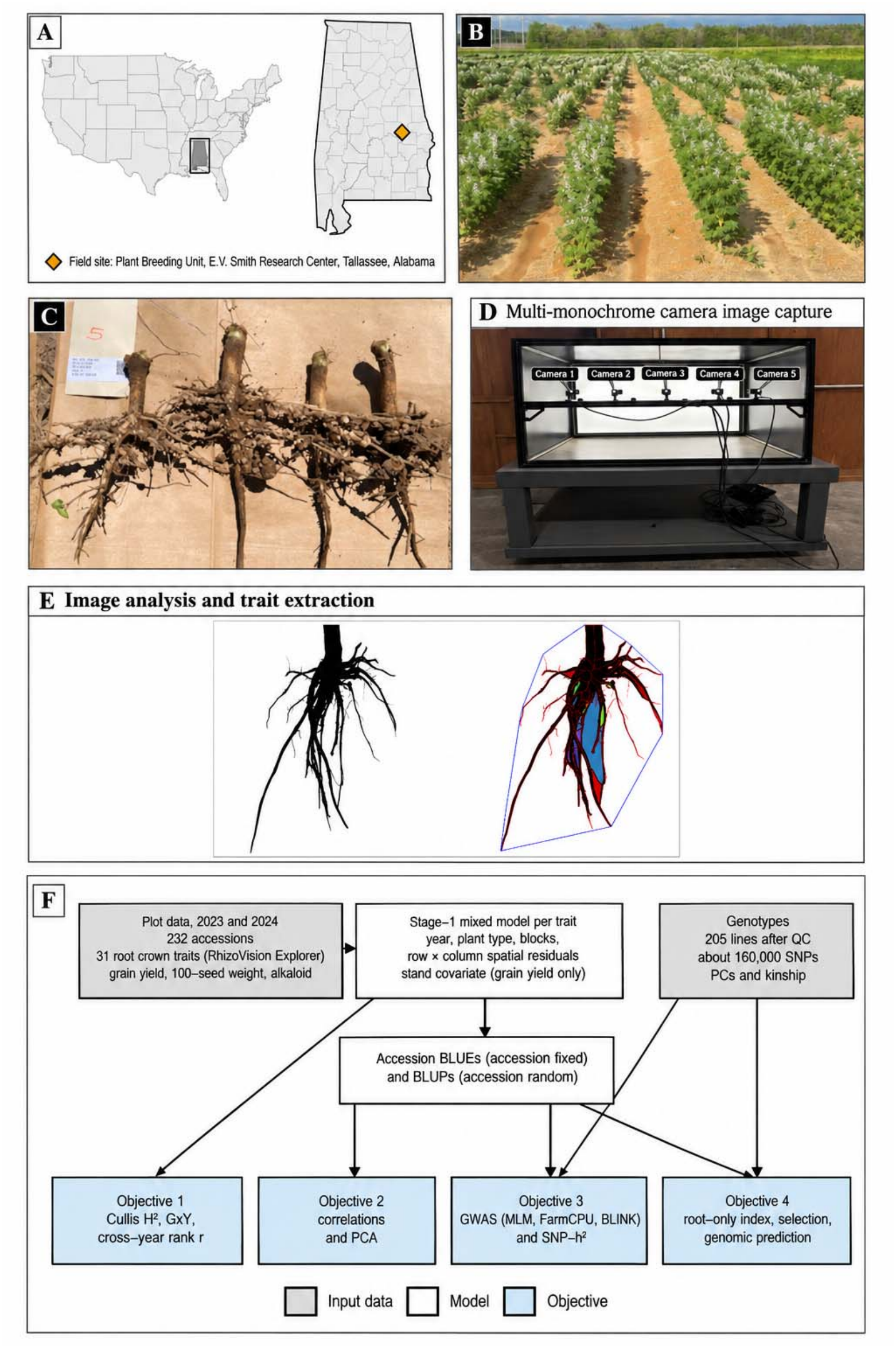
Field root crown phenotyping and analysis workflow for white lupin. (A) Location of the field site, Plant Breeding Unit, E.V. Smith Research Center, Tallassee, Alabama. (B) Field trial at flowering. (C) Root crowns excavated by shovelomics. (D) Imaging box with five monochrome cameras. (E) Segmented root crown image (left) and RhizoVision Explorer output (right); blue line, convex hull; red, root skeleton; colored areas, enclosed holes. (F) Analysis workflow from plot data and genotypes to the four objectives.

Each season comprised 400 two-row plots, 4.57 m long, on raised beds, arranged in a 20-row × 20-column grid with two replicates. In 2023, determinate and indeterminate accessions were randomized separately within each replicate, with determinate plots in the first six field rows, so plant type and field position could not be separated that season. In 2024, each replicate contained 20 incomplete blocks of 10 plots (six determinate and 14 indeterminate blocks). Weeds were controlled by mowing plot alleys, and no herbicides or pesticides were applied.

### 2.2 Phenotyping

In both seasons, at pod maturity, root crowns of five plants per plot were excavated (shovelomics; Trachsel et al., 2011; Burridge et al., 2016), cleaned, and imaged in a RhizoBox with five synchronized cameras under LED illumination (Figure 1C to F). Images were analyzed with RVE v2.0.3 (Seethepalli et al., 2021) using the same settings in both seasons (Table S1), and plot values were obtained by aggregation across the five camera views (Seethepalli et al., 2024). Thirty-one root traits were analyzed: 23 software outputs and eight derived traits (Table S1). The derived traits were branching intensity (root tips / total length), length:volume ratio (total length / volume), lower allocation ratio (lower root area / network area), gap index (number of holes × mean hole size / network area), fine- and coarse-root length fractions (length in diameter classes 1 and 2, or 4 and 5, / total length), circularity (4π × network area / perimeter²) and diameter diversity (Shannon index of root length across the five diameter classes).

Grain yield was harvested with an Almaco R1 plot combine and expressed in kg ha⁻¹; plots with five or fewer harvested plants were set to missing. Hundred-seed weight (HSW) was measured on a random sample of 100 seeds per plot. Alkaloid status was assessed at flowering with a Dragendorff spot test on flower sap (Raffauf, 1962) and scored per plot as present (1) or absent (0).

### 2.3 Variance components, heritability and between-season stability

Each trait was analyzed across seasons with a linear mixed model fitted by restricted maximum likelihood (REML) in ASReml-R 4.2 (Butler et al., 2017):

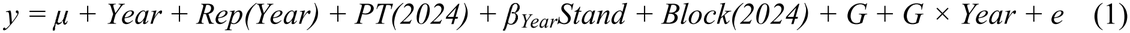

where *y* is the plot value, *PT* is plant type, β*_Year_Stand* is the stand covariate with a season-specific slope (grain yield only; Eq. 2), and *G* is the accession effect. Year, *Rep(Year)* and *PT(2024)* were fixed. In 2023 the replicate term had four levels (replicate × plant type), so plant type was contained in that term and was fitted separately only in 2024. Block(2024), *G* and *G × Year* were random, with variances σ*²_B_,* σ*²_G_* and σ*²_G×Y_*. The residual had a separate variance in each season and a separable first-order autoregressive correlation along rows and columns, AR1(row) × AR1(column) (Gilmour et al., 1997). A plot-level independent error (nugget) was added in each season when it lowered the Akaike information criterion. The stand covariate was fitted for grain yield only:

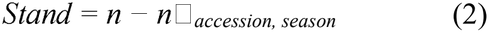

where *n* is the number of harvested plants in the plot and n□*_accession, season_* the mean of that accession in that season. This term removes plot-to-plot stand variation while leaving accession differences in establishment in the accession effect. Models with a stand count centered across seasons and with no stand covariate were fitted as a sensitivity analysis (Table S2). No stand covariate was fitted for root traits, 100-seed weight (HSW) or alkaloid status, because stand was counted at harvest, after root sampling. Single-season models used the same terms without *Year* and *G × Year*.

Outlier plots were identified within season from the residuals of an initial fit with the BH-MADR method (Bernal-Vasquez et al., 2016) and removed before refitting. Five right-skewed traits (length:volume ratio, gap index, median diameter, circularity and average hole size) were analyzed on the natural-log scale. Each variance component was tested by a likelihood-ratio test (LRT) against the model without it, with fixed effects unchanged, using a 50:50 mixture of χ²_0_ and χ²_1_ (Self & Liang, 1987; Stram & Lee, 1994):

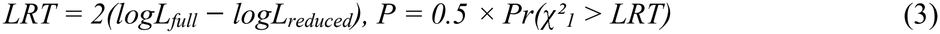

Broad-sense heritability on an entry-mean basis followed Cullis et al. (2006):

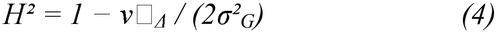

where v□_Δ_ is the mean prediction-error variance of pairwise differences between accession BLUPs. Combined *H*² refers to the accession main effect across seasons; season-specific *H²* and LRTs came from single-season models. Accession BLUEs were obtained from the same models with *G* fixed. Because plant type is nested within accession, BLUEs include the plant-type difference; the share of variation among accessions due to plant type was summarized as the coefficient of determination (*R²*) of plant type on combined accession BLUEs. This replaced a comparison of variance components because plant type was confounded with field position in 2023.

Between-season stability was estimated with an unstructured genetic model, in which the accession effects in the two seasons, *g_i_ = (g_i,2023_, g_i,2024_),* followed *N(0, G_0_),* with

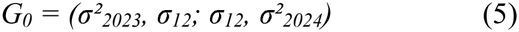

fitted as *corgh(Year):Accession* with the fixed and residual terms of Eq. 1. The between-season genetic correlation was *r_G_ =* σ*_12_ /* √(σ*²_2023_* σ*²_2024_).* Positive covariance *(H_0_:* σ*_12_ = 0 against* σ*_12_ > 0)* was tested by an LRT against a model with independent season variances *(idh(Year):Accession).* Because this test concerns an interior value, the *P* value was one-sided, *P = 0.5 × Pr(*χ*²_1_ > LRT)* when the estimate was positive. Confidence intervals for *r_G_* used a delta-method standard error on Fisher’s *z* scale. When a season variance was estimated at the boundary, the unstructured model was not identifiable; for these traits stability was judged from the compound-symmetry model of Eq. 1, with *r_G_ =* σ*²_G_ / (*σ*²_G_ +* σ*²_G×Y_)* and the LRT for σ*²_G_*. Cross-season predictability, the expected correlation between accession values in different seasons, was *r_G_* √*(H²_2023_ H²_2024_)*.

### 2.4 Relationships among root and agronomic traits

Pearson correlations were calculated among accession BLUEs of all root and agronomic traits, for combined and season-specific data, pooled and conditioned on plant type (correlation of residuals after regression on plant type). P values were adjusted within each matrix by the Benjamini–Hochberg procedure (Benjamini & Hochberg, 1995), and 95% confidence intervals used Fisher’s z transformation. The effect of each root trait on grain yield was expressed as kg ha⁻¹ per standard deviation of the root trait, from the regression of grain yield BLUEs on standardized root-trait BLUEs, with and without plant type.

Genetic correlations of each root trait with grain yield and HSW were estimated per season and across seasons from the variance of the sum of the two traits (Falconer & Mackay, 1996). Both traits were standardized on the plots where both were observed (*z_1_, z_2_*), and σ*²_G_ of z_1_, z_2_* and *z_1_ + z_2_* was estimated with the single-season models or Eq. 1. The genetic covariance was [σ*²_G_(z_1_ + z_2_) −* σ*²_G_(z_1_) −* σ*²_G_(z_2_)] / 2,* and *r_G_* was this covariance divided by √[σ*²_G_(z_1_)* σ*²_G_(z_2_)]. r_G_* was not estimated when either genetic variance was zero. Standard errors were approximated by the delta method, treating the three variance estimates as independent (Holland, 2006), and intervals for shallow angle frequency were obtained from 200 bootstrap resamples of accessions within season. Bivariate models with unstructured genetic and residual covariances did not converge for any trait pair, so no comparison between the two methods was possible; plant-type-conditioned correlations between accession BLUEs are shown alongside the genetic correlations (Figure 4).

Alkaloid status was analyzed within indeterminate accessions only, because 1 to 2% of determinate plots were bitter. A binomial generalized linear mixed model with a logit link was fitted with replicate fixed and accession (and, across seasons, accession × year) random. Heritability on the latent scale was *H²_latent_ =* σ*²_G_ / (*σ*²_G_ +* π*²/3), with* σ*²_G×Y_* added to the denominator across seasons; this scale is not comparable with Cullis H². Associations with root traits used the proportion of bitter plots per accession and Spearman correlations.

### 2.5 Genotyping, population structure, linkage disequilibrium and association mapping

Accessions were genotyped by low-pass whole-genome sequencing (about 3× coverage) at the HudsonAlpha Institute for Biotechnology, and SNPs were called and imputed against the WL reference genome (Hufnagel et al., 2020) with KHUFU (Korani et al., 2021). Genotypes were coded as the number of copies of the alternate allele (0, 1, 2) from the allele order in the HapMap file. Of the 230 analyzed accessions, 214 were genotyped. Lines were retained with heterozygosity ≤ 15% and missing calls ≤ 20%, and SNPs with missing calls ≤ 10%, heterozygosity ≤ 10% and the minor allele in at least 10 lines. After quality control, 205 lines and 173,996 SNPs remained, with no missing calls. The genomic relationship matrix followed VanRaden (2008) and was scaled to a mean diagonal of 1.

Ancestry proportions (*K = 5*) were taken from the ADMIXTURE v1.3.0 analysis (Alexander et al., 2009) of all genotyped accessions after LD pruning in PLINK (window 50 SNPs, step 10, *r²* = 0.1; Purcell et al., 2007). Genotype principal components were calculated from the relationship matrix of the 205 lines. Linkage disequilibrium was measured as r² between pairs of up to 800 randomly sampled SNPs per chromosome within 5 Mb, and the expected decay was fitted by nonlinear least squares to the Hill and Weir (1988) model. Background LD was the 95th percentile of r² between SNPs on different chromosomes.

Genome-wide association was conducted with the mixed linear model (MLM; Yu et al., 2006), FarmCPU (Liu et al., 2016) and BLINK (Huang et al., 2019) in GAPIT3 (Wang & Zhang, 2021). The MLM was

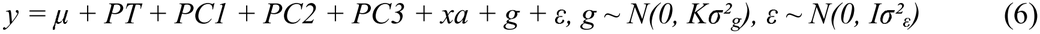

where y is the accession BLUE, x the SNP dosage, a the SNP effect, g the polygenic effect with K the relationship matrix, and ε the residual; FarmCPU and BLINK used the same covariates. All 31 root traits, grain yield, HSW, alkaloid status and the root indices (Section 2.6) were analyzed with combined BLUEs of the lines tested in both seasons and with BLUEs of each season. False discovery rate was controlled with the Benjamini–Hochberg procedure within each model across all traits and data sets (*q* ≤ 0.05). A Bonferroni threshold based on the effective number of independent tests (M_eff_; Gao et al., 2008) is shown for reference. Significant SNPs within the distance at which LD reached background were grouped into one locus, and for each lead SNP the minor-allele carriers by plant type and ancestry group, the direction of effect in each season and the extent of the block of SNPs with *r²* ≥ 0.5 were recorded. As positive controls, HSW and alkaloid status were also analyzed without the plant-type covariate and within indeterminate accessions, and the indices were analyzed within each plant type.

SNP-based heritability was estimated from accession BLUEs with a random accession effect with covariance Kσ²_g_:

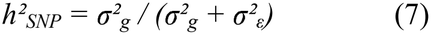

with plant type fixed (model A) or not fitted (model B), for combined and season-specific BLUEs. *h²_SNP_* was tested by an LRT against the model without the genomic effect, with the 50:50 mixture of Eq. 3. Standard errors were obtained by the delta method, and one-sided Wald P values are also reported (Table S8). h²_SNP_ is on the accession-mean scale and is not directly comparable with Cullis *H²*.

### 2.6 Root index and selection

#### 2.6.1 Trait screening

Root traits were screened for between-season stability and for their relationship with grain yield before a screened index was built. A trait passed when (1) σ*_12_* was positive (one-sided *P* < 0.05; Eq. 5, or the compound-symmetry LRT where the unstructured model was not identifiable), *r_G_* ≥ 0.4 and combined *H²* ≥ 0.1; (2) the 95% confidence interval of its genetic correlation with grain yield or HSW did not lie entirely on the unfavourable side in either season, after the index direction of the trait was applied; (3) it was not redundant with a trait already selected (plant-type-conditioned *|r|* > 0.7, keeping the more repeatable trait; steep angle frequency, average orientation and medium angle frequency were not combined with shallow angle frequency); and (4) its role in P acquisition or erosion control was supported in the literature. The *r_G_* cutoff was set relative to grain yield (*r_G_* ≈ 0.45) after preliminary results. Sensitivity was assessed with Benjamini–Hochberg adjustment of the stability test across the 31 root traits and with *r_G_* cutoffs from 0 to 0.7.

#### 2.6.2 Alabama Ecosystem-Service Potential Index (AESPI)

The AESPI combined the nine root traits chosen from the literature as proxies for two services (Table 1): phosphorus acquisition (total root length, branching intensity, shallow angle frequency, length:volume ratio, gap index and, with negative direction, lower allocation ratio; Lynch & Brown, 2001; Ge et al., 2000) and erosion control (fine-root length fraction, width:depth ratio and, with negative direction, median diameter; Freschet et al., 2021). The services themselves were not measured. Relative economic weights (a) gave each service half of the total, shared equally among its traits, with the sign of each trait’s direction. Index coefficients were derived by the Smith–Hazel method (Smith, 1936; Hazel, 1943):

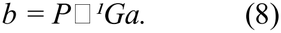

**Table 1.**
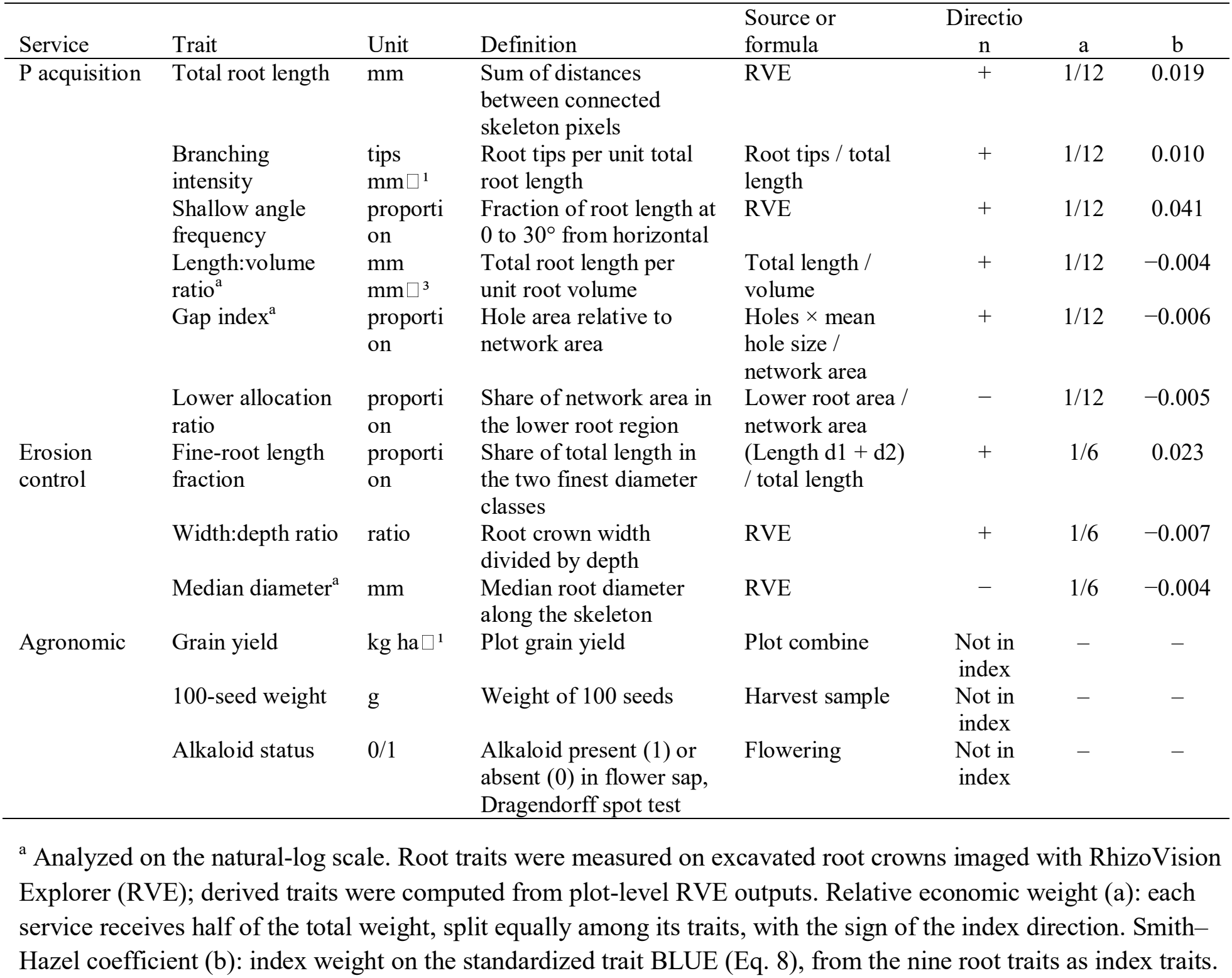
Root crown traits in the AESPI and agronomic traits analyzed.

| Service | Trait | Unit | Definition | Source or formula | Direction | a | b |
|---|---|---|---|---|---|---|---|
| P acquisition | Total root length | mm | Sum of distances between connected skeleton pixels | RVE | + | 1/12 | 0.019 |
|  | Branching intensity | tips mm<sup>−1</sup> | Root tips per unit total root length | Root tips / total length | + | 1/12 | 0.010 |
|  | Shallow angle frequency | proportion | Fraction of root length at 0 to 30° from horizontal | RVE | + | 1/12 | 0.041 |
|  | Length:volume ratio<sup>a</sup> | mm mm<sup>−3</sup> | Total root length per unit root volume | Total length / volume | + | 1/12 | −0.004 |
|  | Gap index<sup>a</sup> | proportion | Hole area relative to network area | Holes × mean hole size / network area | + | 1/12 | −0.006 |
|  | Lower allocation ratio | proportion | Share of network area in the lower root region | Lower root area / network area | − | 1/12 | −0.005 |
| Erosion control | Fine-root length fraction | proportion | Share of total length in the two finest diameter classes | (Length d1 + d2) / total length | + | 1/6 | 0.023 |
|  | Width:depth ratio | ratio | Root crown width divided by depth | RVE | + | 1/6 | −0.007 |
|  | Median diameter<sup>a</sup> | mm | Median root diameter along the skeleton | RVE | − | 1/6 | −0.004 |
| Agronomic | Grain yield | kg ha<sup>−1</sup> | Plot grain yield | Plot combine | Not in index | – | – |
|  | 100-seed weight | g | Weight of 100 seeds | Harvest sample | Not in index | – | – |
|  | Alkaloid status | 0/1 | Alkaloid present (1) or absent (0) in flower sap, Dragendorff spot test | Flowering | Not in index | – | – |

<sup>a</sup> Analyzed on the natural-log scale. Root traits were measured on excavated root crowns imaged with RhizoVision Explorer (RVE); derived traits were computed from plot-level RVE outputs. Relative economic weight (a): each service receives half of the total weight, split equally among its traits, with the sign of the index direction. Smith–Hazel coefficient (b): index weight on the standardized trait BLUE (Eq. 8), from the nine root traits as index traits.

where P and G are the phenotypic and genetic (co)variance matrices of the nine root traits, grain yield and HSW on the scale of accession means, expressed in phenotypic standard deviation units. Genetic variances were the σ*²_G_* of Eq. 1 and genetic covariances were obtained across seasons by the variance-of-sum method (Section 2.4); phenotypic (co)variances were those of combined BLUEs of accessions tested in both seasons. Grain yield and HSW contributed to *G* for the expected correlated responses but were not index traits; b was obtained from the rows and columns of *P* and *G* for the nine root traits. Matrices that were not positive definite were bent toward their mean eigenvalue (Hayes & Hill, 1981). Because b weights each trait by its genetic signal, traits without repeatable genetic variance receive little weight. The AESPI value of each accession was *b*′*z,* with z the vector of standardized trait BLUEs. A plot-level AESPI, with traits standardized within season, was analyzed with Eq. 1 and Eq. 5 to obtain its *H*² and between-season *r_G_*. The earlier nine-trait index with fixed weights, and an index of the traits that passed screening, were analyzed in the same way for comparison. Index coefficients and the evaluation of the index used the same two seasons, so the *H²,* between-season *r_G_* and realized responses reported for the AESPI are in-sample estimates and likely optimistic.

#### 2.6.3 Expected and realized responses

The accessions are near-inbred lines, so responses refer to selection among lines, with entry-mean H², genetic variances among lines and line genetic correlations. For the top 20% (selection intensity *i* = 1.40), the expected genetic gain from an index with coefficients b was (Falconer & Mackay, 1996)

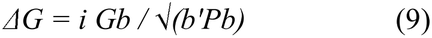

in phenotypic standard deviation units. Gains in grain yield, HSW and AESPI value were compared for selection on grain yield alone, on the AESPI, on combinations of the two with relative weights on the AESPI from 0 to 1 (a trade-off frontier, with grain yield, HSW and the nine root traits as index traits), and on a restricted index that held the expected gain in grain yield at zero (Kempthorne & Nordskog, 1959):

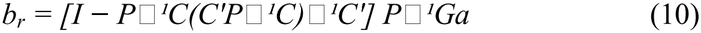

where *C* is the column of *G* for grain yield. Realized responses were evaluated across seasons: accessions tested in both seasons were selected (top 20%) on standardized BLUEs of one season, and the mean of the selected accessions was measured in the other season, in both directions. Strategies were grain yield alone, the AESPI, a composite of *0.6 z(grain yield) + 0.4 z(AESPI)* and the restricted index. Responses were compared with 1,000 random selections of the same size, 95% confidence intervals were obtained from 1,000 bootstrap resamples of accessions, and the proportion of determinate accessions among those selected was recorded.

### 2.7 Genomic prediction of the AESPI

The AESPI was predicted by GBLUP in rrBLUP (Endelman, 2011):

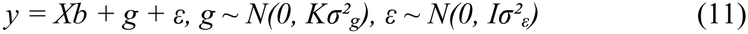

where Xb contains the intercept and, where fitted, plant type. Three models were compared: markers only, markers with plant type, and plant type only (prediction = mean of training accessions of the same plant type). Accessions were assigned to five folds stratified by plant type, repeated 20 times; trait standardization for the index used training accessions only. Accuracy was the Pearson correlation between observed and predicted values and was also expressed relative to √*H².* Selection concordance was the proportion of the observed top or bottom 20% recovered among the predicted top or bottom 20%. Prediction across seasons trained on 2023 BLUEs and predicted 2024 BLUEs of accessions tested in both seasons, with plant type alone and each accession’s own 2023 value as baselines. Prediction of accessions tested in only one season used the other season for training. Within-plant-type prediction was a sensitivity analysis.

### 2.8 Software and data availabilty

Analyses were conducted in R 4.4.1 (R Core Team, 2024). Mixed models were fitted with ASReml-R 4.2, association mapping with GAPIT3, and genomic prediction with rrBLUP; genotype coding and quality control, relationship matrices, LD decay, the effective number of tests and selection indices were computed in R. All code is deposited with the data available upon reasonable request from the authors.

## 3. Results

### 3.1 Genetic variance, heritability and between-season stability

Grain yield averaged 918 kg ha⁻¹ across accession BLUEs (839 kg ha ¹ for determinate and 961 kg ha ¹ for indeterminate accessions), and HSW averaged 22.4 g for determinate and 30.0 g for indeterminate accessions. The accession variance was significant for grain yield, HSW and alkaloid status in each season and across seasons (Table 2; Table S3). Combined H² was 0.41 for grain yield (0.73 in 2023 and 0.63 in 2024), 0.78 for HSW and 0.27 for alkaloid status. The accession × year variance was significant for all three traits (*P* ≤ 0.005). The between-season genetic correlation from the unstructured model was 0.45 (95% CI 0.22 to 0.62) for grain yield, 0.90 (0.75 to 0.96) for HSW and 0.39 (0.06 to 0.64) for alkaloid status, and cross-season predictability was 0.30, 0.68 and 0.20, respectively (Table 2; Table S4). For grain yield, H² was 0.40 without a stand covariate and 0.00 with a stand count centered across seasons, and accession BLUEs from the model without the covariate had a Spearman correlation of 0.98 with those from the primary model (Table S2).

**Table 2.** Heritability, significance of variance components and between-season stability of grain yield, 100-seed weight (HSW), alkaloid status, the five root traits with significant combined accession variance, the other AESPI traits and the AESPI.

| Trait | H<sup>2</sup> combined | H<sup>2</sup> 2023 | H<sup>2</sup> 2024 | *P*(G) | *P*(G×Y) | r<sub>G</sub> (95% CI) | *P* | Pred. | PT R<sup>2</sup> |
|---|---|---|---|---|---|---|---|---|---|
| Grain yield | 0.41 | 0.73 | 0.63 | <0.001 | <0.001 | 0.45 (0.22, 0.62) | <0.001 | 0.30 | 0.03 |
| 100-seed weight | 0.78 | 0.83 | 0.69 | <0.001 | 0.005 | 0.90 (0.75, 0.96) | <0.001 | 0.68 | 0.62 |
| Alkaloid status | 0.27 | 0.54 | 0.49 | 0.010 | <0.001 | 0.39 (0.06, 0.64) | 0.008 | 0.20 | 0.71 |
| Number of holes | 0.25 | 0.07 | 0.28 | 0.029 | 0.37 | 0.96<sup>a</sup> | 0.029 | 0.13 | 0.01 |
| Root tips | 0.23 | 0.30 | 0.18 | 0.038 | 0.42 | 0.58 (−0.41, 0.94) | 0.037 | 0.14 | 0.01 |
| Maximum number of roots | 0.20 | 0.19 | 0.11 | 0.046 | 0.50 | 0.96<sup>a</sup> | 0.045 | 0.14 | 0.02 |
| Shallow angle frequency† | 0.20 | 0.14 | 0.02 | 0.024 | 1.00 | 1.00<sup>a</sup> | 0.018 | 0.06 | 0.05 |
| Average orientation | 0.17 | 0.06 | 0.03 | 0.046 | 0.50 | 1.00<sup>a</sup> | 0.044 | 0.04 | 0.06 |
| Total root length† | 0.16 | 0.22 | 0.27 | 0.12 | 0.16 | 0.39 (−0.36, 0.84) | 0.12 | 0.10 | 0.03 |
| Branching intensity† | 0.00 | 0.36 | 0.21 | 1.00 | 0.001 | −0.24 (−0.66, 0.29) | 0.98 | −0.07 | 0.07 |
| Length:volume ratio† | 0.00 | 0.31 | 0.17 | 1.00 | 0.018 | −0.37 (−0.86, 0.48) | 0.83 | −0.08 | 0.42 |
| Gap index† | 0.00 | 0.20 | 0.00 | 1.00 | 0.23 | 0.00 (CS) | 0.54 | 0.00 | 0.55 |
| Lower allocation ratio† | 0.00 | 0.14 | 0.20 | 1.00 | 0.032 | −0.28 (−0.83, 0.54) | 0.75 | −0.05 | 0.05 |
| Fine-root length fraction† | 0.08 | 0.32 | 0.21 | 0.27 | 0.021 | 0.19 (−0.38, 0.65) | 0.26 | 0.05 | 0.39 |
| Width:depth ratio† | 0.06 | 0.19 | 0.02 | 0.31 | 0.37 | 0.49 (CS) | 0.45 | 0.06 | 0.03 |
| Median diameter† | 0.05 | 0.41 | 0.10 | 0.34 | 0.009 | 0.14 (−0.54, 0.71) | 0.35 | 0.03 | 0.43 |
| AESPI | 0.28 | 0.20 | 0.14 | 0.004 | 1.00 | 1.00<sup>a</sup> | 0.004 | 0.17 | 0.00 |

† Trait in the AESPI (Table 1). <sup>a</sup> Estimate at or near the boundary (not distinguishable from 1); confidence interval not estimable or spanning −1 to 1 because a season variance was near zero. H<sup>2</sup>: Cullis entry-mean heritability, combined and per season. *P*(G) and *P*(G×Y): likelihood-ratio tests of the accession and accession × year variances in the combined model. r<sub>G</sub>: between-season genetic correlation from the unstructured model (US) or, where the unstructured model was not identifiable, from the compound-symmetry model (CS); *P*: one-sided test of positive between-season covariance. Pred.: cross-season predictability, r<sub>G</sub> √(H<sup>2</sup><sub>2023</sub> H<sup>2</sup><sub>2024</sub>). PT R<sup>2</sup>: proportion of variation among accession BLUEs explained by plant type. *P* values are unadjusted; with Benjamini–Hochberg adjustment across the 31 root traits, q = 0.29 for the five root traits with *P*(G) < 0.05 (Table S3). For shallow angle frequency and average orientation, H<sup>2</sup> in 2024 was 0.02 and 0.03, so their tests of between-season covariance are weakly informative.

Of the 31 root traits, 20 had significant accession variance (*P* < 0.05) in at least one season and nine in both seasons (Table S3). Single-season H² ranged from 0.00 to 0.41 in 2023 and from 0.00 to 0.30 in 2024. Across seasons, the accession variance was significant (*P* < 0.05) for five traits: number of holes (*H²* = 0.25), root tips (0.23), maximum number of roots (0.20), shallow angle frequency (0.20) and average orientation (0.17) (Table 2; Figure 2). For these five traits, the accession × year variance was not significant (*P* ≥ 0.37), and the between-season covariance was positive in the unstructured model (one-sided *P* = 0.018 to 0.045), with r_G_ from 0.58 to 1.00. Their cross-season predictability ranged from 0.04 to 0.14. With Benjamini–Hochberg adjustment across the 31 root traits, q was 0.29 for each of these five traits (Table S3). The accession × year variance was significant for 14 root traits. Nine traits, including branching intensity, length:volume ratio, gap index, lower allocation ratio, average diameter, coarse-root length fraction and diameter diversity, had a combined accession variance estimated at zero, although seven of them had significant accession variance in at least one season (Table S3). After Benjamini–Hochberg adjustment across the 31 root traits, no trait had a significant between-season covariance (lowest q = 0.28; Table S4).

**Figure 2.**
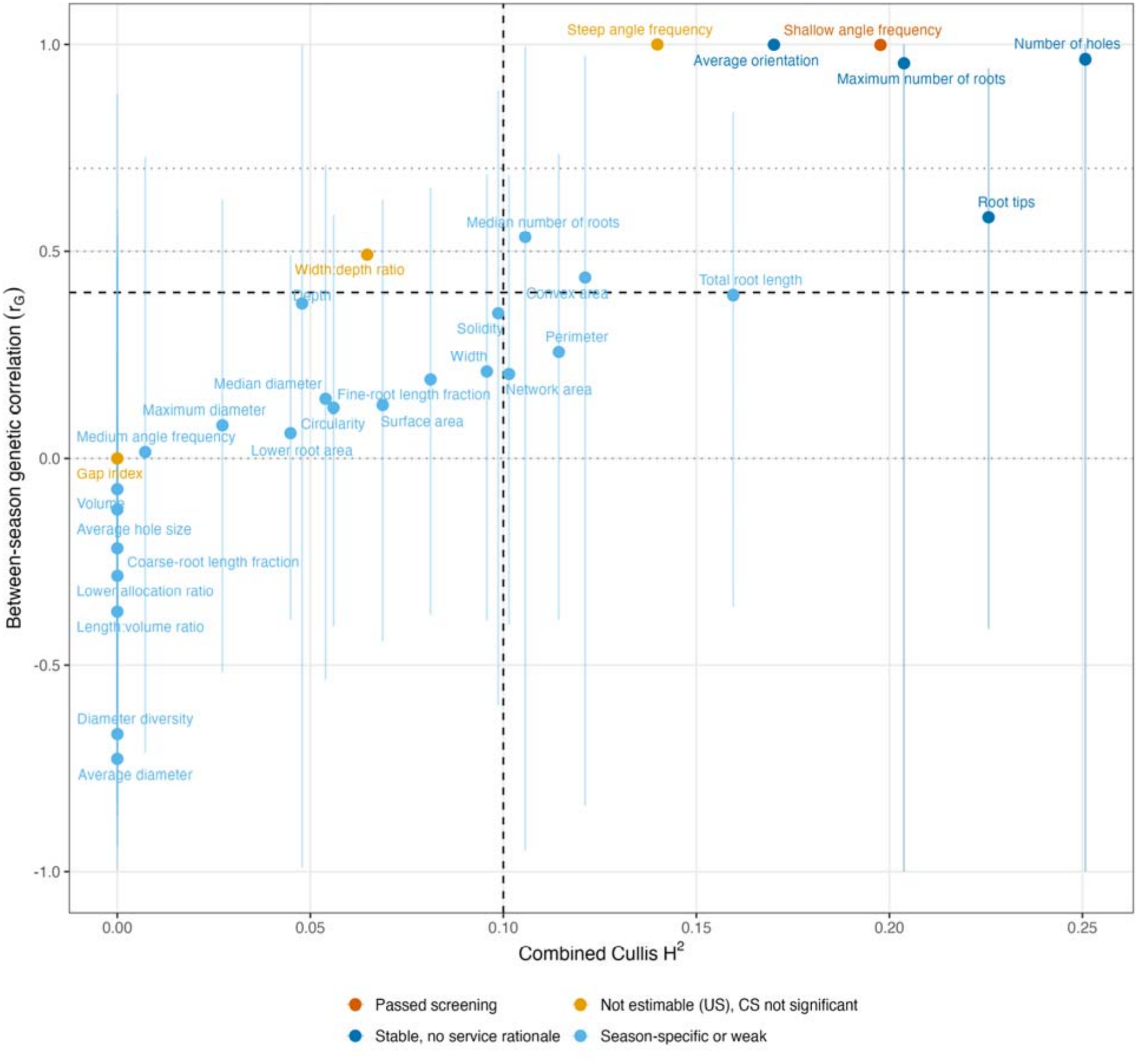
Combined Cullis *H²* and between-season genetic correlation (*r_G_,* with 95% CI) of the 31 root crown traits. Colors show the screening outcome of each trait. Dashed lines mark the screening cutoffs *(H²* = 0.1 and r_G_ = 0.4); dotted lines mark *r_G_*= 0, 0.5 and 0.7. Intervals spanning −1 to 1 indicate a season variance near zero.

Plant type accounted for 71% of the variation among accession BLUEs for alkaloid status, 62% for HSW and 3% for grain yield (Table 2). Among root traits, the plant-type *R²* was highest for gap index (0.55), coarse-root length fraction (0.46), median diameter (0.43), length:volume ratio (0.42) and fine-root length fraction (0.39), and was 0.05 or less for the five traits with significant combined accession variance (Table S3).

### 3.2 Relationships among root and agronomic traits

Of 465 pairwise correlations among the 31 root traits, 340 were significant (*q* < 0.05), and 54 had |*r*| > 0.7, mostly among size traits and among angle traits (Figure 3).

**Figure 3.**
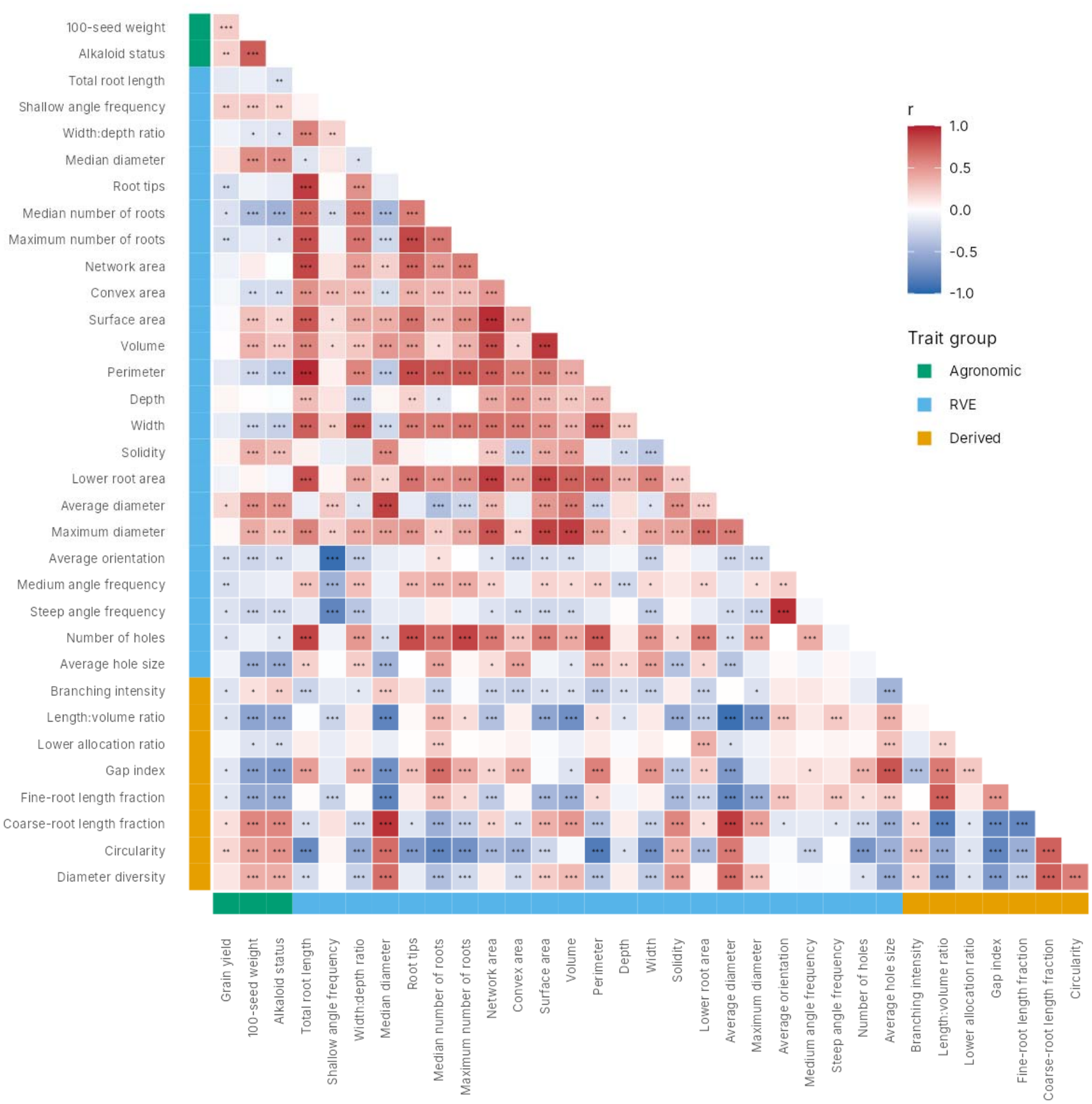
Pearson correlations among combined accession BLUEs of agronomic traits, RhizoVision Explorer (RVE) root traits and derived root traits, pooled over plant types. Colored bars along the axes mark the three trait groups. Asterisks show Benjamini–Hochberg q < 0.05 (*), < 0.01 (**) and < 0.001 (***).

Hundred-seed weight was correlated with 23 root traits and alkaloid status with 26 root traits in pooled data (q < 0.05), with |*r*| up to 0.60 and 0.64, respectively (Figure 3; Table S5). The largest pooled correlations with HSW were for gap index (*r* = −0.60), coarse-root length fraction (0.57), length:volume ratio (−0.57), median diameter (0.53) and fine-root length fraction (−0.53). After conditioning on plant type, |*r*| with HSW was at most 0.22 (two traits with q < 0.05: maximum diameter, *r* = 0.22, and volume, 0.16), and no root trait was correlated with alkaloid status (|*r*| ≤ 0.10) (Figure S2; Table S5). The correlation between HSW and alkaloid status was 0.75 in pooled data and 0.28 after conditioning on plant type.

Grain yield was correlated with 15 root traits in pooled data and with seven root traits after conditioning on plant type (q < 0.05; Table 3). After conditioning, the correlation was positive for shallow angle frequency (*r* = 0.20, q = 0.006) and negative for branching intensity (−0.23), root tips (−0.20), medium angle frequency (−0.18), maximum number of roots (−0.18), average orientation (−0.18) and number of holes (−0.16). Within plant type, one standard deviation of shallow angle frequency corresponded to 75 ± 25 kg ha ¹ of grain yield, and one standard deviation of the six negatively correlated traits corresponded to −58 to −85 kg ha ¹ (Table 3). With 223 accessions, the correlation detectable with 80% power at α = 0.05 was |*r*| = 0.19 (Table S5). Grain yield was correlated with HSW (*r* = 0.24 pooled and 0.19 conditioned) and with alkaloid status (0.21 and 0.15).

**Table 3.** Root traits correlated with grain yield after conditioning on plant type (q < 0.05).

| Root trait | *r* pooled | *r* conditioned (q) | Effect (kg ha<sup>−1</sup> SD<sup>−1</sup>) | r<sub>G</sub> 2023 | r<sub>G</sub> 2024 | r<sub>G</sub> combined |
|---|---|---|---|---|---|---|
| Shallow angle frequency | 0.23 | 0.20 (0.006) | 75 ± 25 | 0.57 | 0.60 | 0.59 |
| Branching intensity | −0.17 | −0.23 (0.002) | −85 ± 25 | −0.24 | −0.28 | n.e. |
| Root tips | −0.21 | −0.20 (0.007) | −71 ± 24 | −0.64 | −0.26 | −0.99 |
| Medium angle | −0.20 | −0.18 | −67 ± 24 | −0.52 | −0.72 | −0.82 |
| Root trait | *r* pooled | *r* conditioned (q) | Effect (kg ha<sup>−1</sup> SD<sup>−1</sup>) | r<sub>G</sub> 2023 | r<sub>G</sub> 2024 | r<sub>G</sub> combined |
| frequency |  | (0.012) |  |  |  |  |
| Maximum number of roots | −0.20 | −0.18 (0.014) | −66 ± 24 | −0.82 | −0.67 | −0.62 |
| Average orientation | −0.21 | −0.18 (0.015) | −67 ± 25 | −0.74 | −0.93 | −0.29 |
| Number of holes | −0.17 | −0.16 (0.033) | −58 ± 24 | −1.24<sup>a</sup> | −0.24 | −0.35 |

n.e., not estimable (combined genetic variance of the root trait estimated at zero). <sup>a</sup> Estimate outside −1 to 1. All delta-method 95% confidence intervals of r<sub>G</sub> included zero (Table S6). *r*: Pearson correlation between combined accession BLUEs, pooled and conditioned on plant type (residuals after regression on plant type), with Benjamini–Hochberg q. Effect: change in grain yield per standard deviation of the root trait within plant type (± SE). r<sub>G</sub>: genetic correlation with grain yield per season and across seasons (variance-of-sum method; Section 2.4).

### 3.3 Genetic correlations of root traits with grain yield and seed weight

Genetic correlations were estimable for 166 of the 186 root trait × agronomic trait × season combinations and fell within −1 to 1 for 155 (Figure 4; Table S6). Estimates were not obtained when the root trait had a genetic variance of zero, which occurred mainly for the combined data (23 of 31 traits estimable). Of the 22 root traits with an estimate for grain yield in 2023, 2024 and combined data, 15 had the same sign in all three: positive for shallow angle frequency and circularity, and negative for 13 traits, including root tips, maximum and median number of roots, medium angle frequency, average orientation, number of holes, total root length and the size traits (network area, surface area, perimeter, convex area, volume and width).

**Figure 4.**
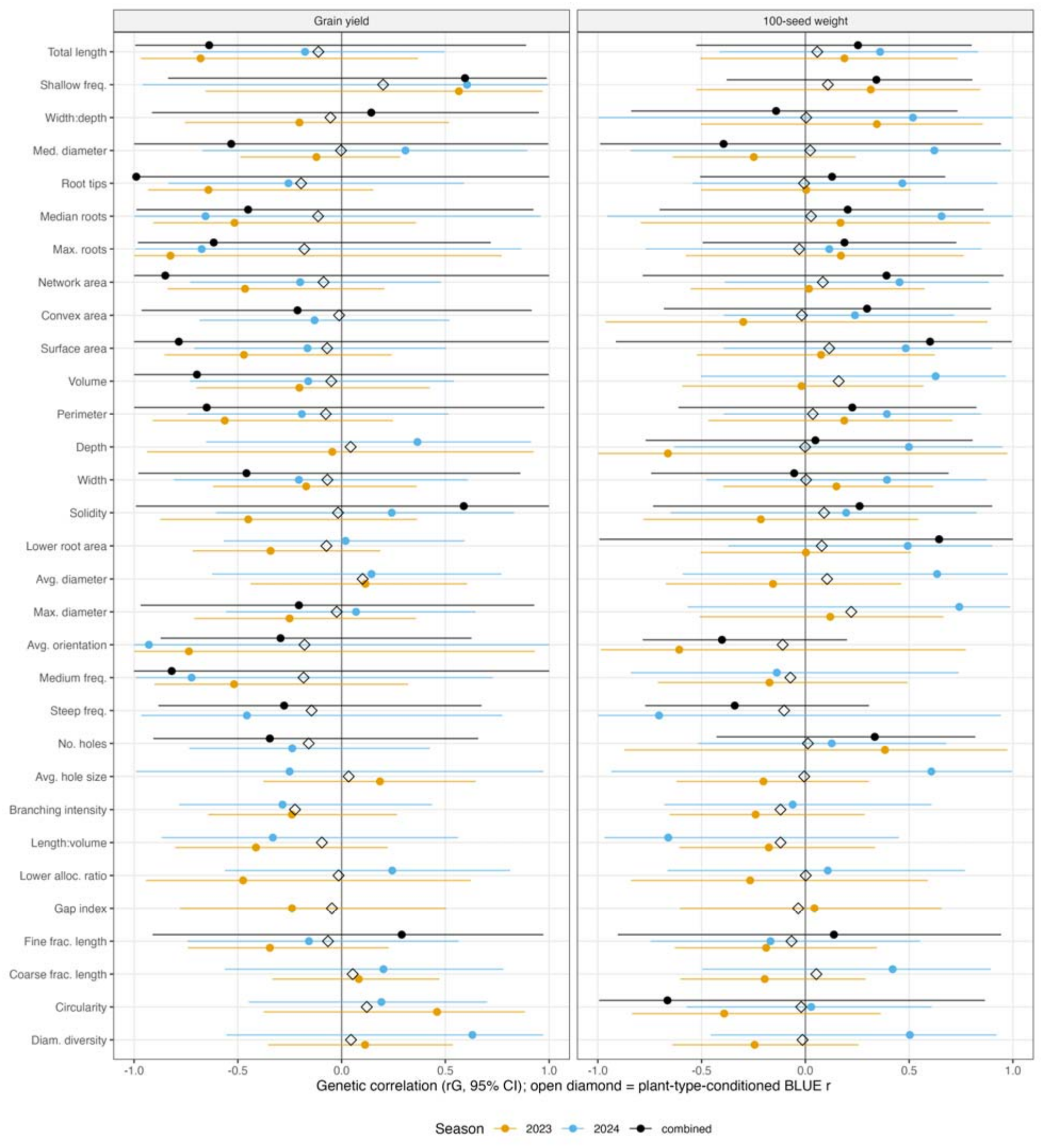
Genetic correlations (r_G_, 95% CI) of root crown traits with grain yield and 100-seed weight in 2023, in 2024 and across seasons, estimated by the variance-of-sum method. Open diamonds show the plant-type-conditioned correlation between accession BLUEs. Estimates outside −1 to 1, and traits with a genetic variance of zero, are not shown (Table S6). The genetic correlation of shallow angle frequency with grain yield was 0.57 in 2023, 0.60 in 2024 and 0.59 across seasons (Table 3). Shallow angle frequency had an H² of 0.02 in 2024 (Table 2). For maximum number of roots, the corresponding values were −0.82, −0.67 and −0.62; for medium angle frequency, −0.52, −0.72 and −0.82; and for average orientation, −0.74, −0.93 and −0.29. The 95% confidence intervals from the delta method included zero for all estimates. For shallow angle frequency, bootstrap intervals across accessions were 0.16 to >1 in 2024 and −0.23 to >1 in 2023 (Table S6). With HSW, 13 of 22 traits had the same sign in all three estimates, and the genetic correlations in the combined data ranged from −0.66 (circularity) to 0.64 (lower root area) among estimates within −1 to 1 (Figure 4; Table S6).

### 3.4 Alkaloid status

Bitter plots made up 1.7% and 0.8% of determinate plots and 75.4% and 84.1% of indeterminate plots in 2023 and 2024, respectively (Table S7). Within indeterminate accessions, H² on the latent scale was 0.24 in 2023, 0.16 in 2024 and 0.23 across seasons. The proportion of bitter plots per accession was not correlated with any root trait within indeterminate accessions (|ρ| ≤ 0.16, q ≥ 0.52; Table S7).

### 3.5 Population structure, linkage disequilibrium and marker-based signal

The geographic origin of the 205 genotyped lines is shown in Figure 5A. The first principal component explained 22.7% of the marker variation and the second 2.7%, and PC1 was correlated with plant type (*r* = −0.45) (Figure 5C). Ancestry groups at K = 5 differed in plant-type composition, and 44 lines were admixed (Figure 5B). Linkage disequilibrium decayed to half of its maximum fitted value at 93 kb and reached the background level (r² = 0.148) at 202 kb, with a median distance between adjacent SNPs of 259 bp (Figure 5D).

**Figure 5.**
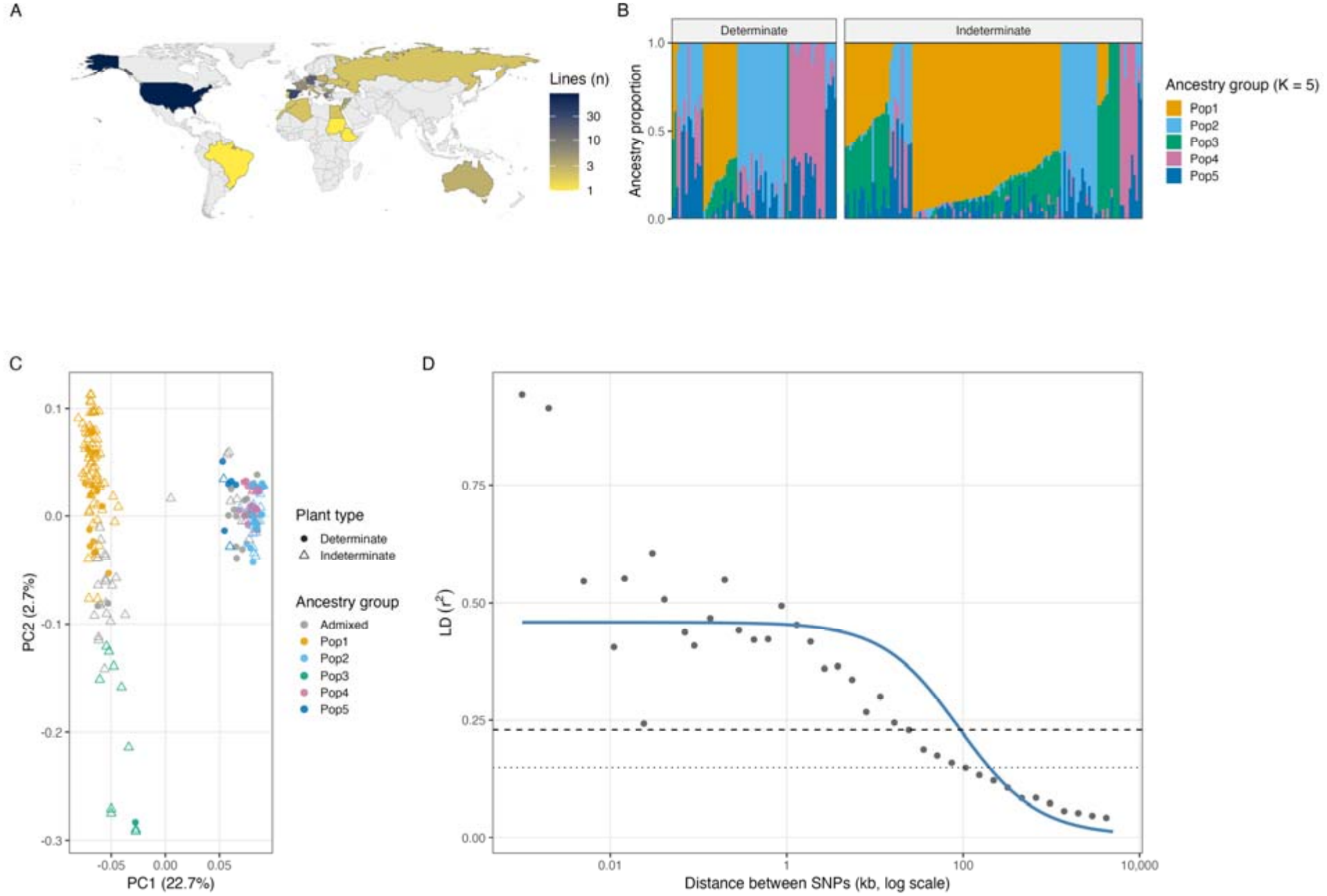
Origin, population structure and linkage disequilibrium of the 205 genotyped white lupin lines. (A) Country of origin; fill shows the number of lines per country (log scale); grey countries contributed no lines. (B) Ancestry proportions at K = 5, one bar per line, grouped by plant type. (C) First two principal components of the genomic relationship matrix, on equal axis scales; color, ancestry group with proportion ≥ 0.6 (grey, admixed); shape, plant type. (D) Decay of linkage disequilibrium (r²) with physical distance: points, binned means; line, Hill–Weir fit; dashed line, half of the maximum fitted r²; dotted line, background r² (95th percentile between chromosomes).

With plant type fixed, h²_SNP_ was significant (LRT *P* < 0.05) for root width (0.50 ± 0.17, *P* = 0.003), grain yield (0.46 ± 0.18, *P* = 0.002), alkaloid status (0.29 ± 0.16, *P* = 0.005), branching intensity (0.25 ± 0.19, *P* = 0.020) and convex area (0.21 ± 0.18, *P* = 0.049) (Figure S3; Table S8). For HSW, h²_SNP_ was 0.00 with plant type fixed and 0.15 ± 0.11 (*P* = 0.001) without plant type. With plant type fixed, h²_SNP_ was 0.00 for root tips, maximum number of roots and number of holes, and 0.12 to 0.13 (*P* ≥ 0.12) for shallow angle frequency and average orientation; without plant type, h²_SNP_ was significant for 14 root traits (Table S8).

Across 345 association scans (315 main and 30 sensitivity scans), the MLM detected no SNP at q ≤ 0.05 (Table S9). FarmCPU and BLINK detected 18 loci for seven traits, all of which also exceeded the M_eff_-based Bonferroni threshold (P = 1.64 × 10□□; M_eff_ = 30,447). Six loci were for alkaloid status (three from combined BLUEs), none on chromosome 18 and 12 were for six root traits (gap index, number of holes and steep angle frequency in 2023; average diameter, total root length and width:depth ratio in 2024), all from single-season data. Eleven of the 18 lead SNPs had a minor allele frequency below 0.10, and the direction of the SNP effect was the same in both seasons for 12. No SNP was detected for grain yield, HSW or any AESPI, including scans without the plant-type covariate and within each plant type (Figure S4; Figure S5; Table S9).

### 3.6 Root trait screening and the AESPI

Under the screening rule, shallow angle frequency was the only trait that met all four criteria; the four other traits with a stable accession variance (root tips, maximum number of roots, number of holes and average orientation) were not linked to P acquisition or erosion control in the literature used for Table 1 (Table S10). No trait passed when the stability test was adjusted by the Benjamini–Hochberg procedure, and shallow angle frequency remained the only trait at r_G_ cutoffs from 0 to 0.7 (Table S10). The earlier nine-trait index with fixed weights had a combined H² of 0.02 (*P* = 0.45).

In the AESPI, the coefficients were largest for shallow angle frequency (b = 0.041), fine-root length fraction (0.023), total root length (0.019) and branching intensity (0.010), and between −0.007 and −0.004 for the other five traits (Table 1). Four of the nine index traits had a combined genetic variance of zero, and three had a combined H² of 0.05 to 0.08 (Table 2). Genetic correlations among the index traits, grain yield and HSW were estimable for 21 of 55 pairs (Table S11). The index had a combined H² of 0.28 (*P* = 0.004), with H² of 0.20 in 2023 and 0.14 in 2024, and a between-season r_G_ of 1.00 (one-sided *P* = 0.004), an estimate at the upper bound for which no confidence interval could be estimated (Table 2). The index coefficients and these estimates were obtained from the same two seasons.

The expected response to selection of the top 20% on grain yield alone was 0.45 phenotypic standard deviations (SD) in grain yield, 0.08 SD in HSW and 0.019 in AESPI value (Table 4). Selection on the AESPI gave expected responses of 0.09 SD in grain yield (21% of the yield-only response), 0.11 SD in HSW and 0.065 in AESPI value. The restricted index held the expected grain yield response at zero and gave 0.18 SD in HSW and 0.063 in AESPI value. Along the trade-off frontier, the expected grain yield response was 0.51 SD for relative weights on the AESPI from 0 to 0.5, 0.48 SD at 0.8 and 0.41 SD at 0.9, and the AESPI value response increased from 0.026 to 0.059 over the same range (Figure 6C; Table 4).

**Table 4.** Expected genetic responses (Eq. 9) to selection of the top 20% (i = 1.40) among accessions, in phenotypic standard deviations (SD) of accession means.

| Selection on | Grain yield (SD) | HSW (SD) | AESPI value | Grain yield response (% of yield-only) |
|---|---|---|---|---|
| Grain yield only | 0.45 | 0.08 | 0.019 | 100 |
| AESPI | 0.09 | 0.11 | 0.065 | 21 |
| Dual-purpose index (0.5 / 0.5) | 0.51 | 0.16 | 0.033 | 114 |
| Restricted index | 0.00 | 0.18 | 0.063 | 0 |

AESPI value is Σ a × ΔG over the nine index traits. The dual-purpose index used grain yield, HSW and the nine root traits as index traits, with relative weights of 0.5 on grain yield and 0.5 on AESPI value; the restricted index held the expected grain yield response at zero. AESPI value is Σ a × ΔG in trait SD units and is not on the same scale as the realized AESPI responses in Figure 6D.

**Figure 6.**
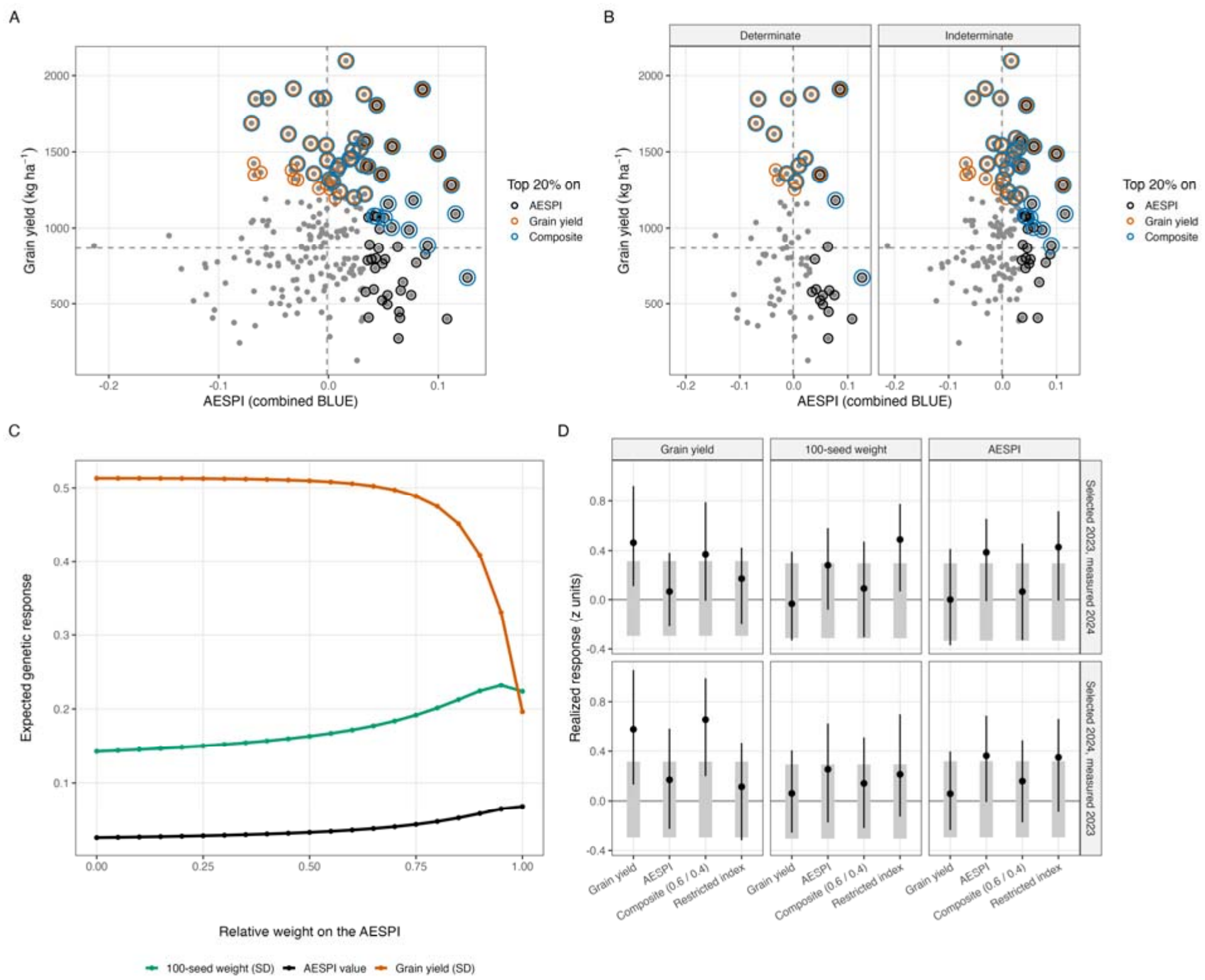
AESPI, grain yield and response to selection. (A) Combined BLUEs of the AESPI and grain yield of 221 accessions, divided at the medians (dashed lines); open circles of increasing size mark the top 20% selected on the AESPI (black), grain yield (red) and a composite of 0.6 z(grain yield) + 0.4 z(AESPI) (blue). (B) As A, by plant type. (C) Expected genetic responses (SD units) in grain yield and 100-seed weight, and expected AESPI value, with increasing relative weight on the AESPI; this frontier index used grain yield, 100-seed weight and the nine root traits as index traits, so at a weight of 1.0 it differs from the AESPI in Table 4. (D) Realized responses (z units) in the other season of accessions selected (top 20%) on one season’s BLUEs, by strategy (mean and 95% bootstrap CI); grey bars show the 2.5th to 97.5th percentiles of 1,000 random selections.

Across seasons, selection of the top 20% of 160 accessions on the 2023 AESPI increased the 2024 AESPI by 0.39 SD (95% CI −0.01 to 0.66), above the range of 1,000 random selections (−0.33 to 0.30); in the reverse direction, the response was 0.36 SD (−0.01 to 0.69; random range −0.30 to 0.32) (Figure 6D; Table S12). The response expected from the cross-season predictability of the AESPI (0.17) at i = 1.40 was 0.24 SD. The grain yield response to AESPI selection was 0.07 SD (−0.22 to 0.38) from 2023 to 2024 and 0.17 SD (−0.23 to 0.58) from 2024 to 2023, and the HSW response was 0.28 and 0.25 SD, all within the random range. Selection on grain yield alone gave grain yield responses of 0.46 and 0.58 SD and AESPI responses of 0.00 and 0.06 SD. The composite of 0.6 z(grain yield) + 0.4 z(AESPI) gave grain yield responses of 0.37 and 0.66 SD and AESPI responses of 0.07 and 0.16 SD. The restricted index gave AESPI responses of 0.43 SD (−0.01 to 0.72) and 0.35 SD, grain yield responses of 0.17 and 0.11 SD, and an HSW response of 0.49 SD (0.07 to 0.77) from 2023 to 2024. Determinate accessions made up 16% and 22% of those selected on the AESPI and 9% of those selected on the restricted index from 2023 to 2024, against 23% of all accessions.

Across 221 accessions with combined BLUEs, the AESPI was not correlated with grain yield (*r* = 0.08, *P* = 0.26; 0.08 after conditioning on plant type), HSW (0.06) or alkaloid status (0.03), and the mean index value was the same in both plant types (−0.004 and −0.003) (Figure 6A and B). Of these accessions, 57 (13 determinate and 44 indeterminate) were above the median for both the AESPI and grain yield, and 56 (23 and 33) were below the median for both (Figure 6A and B).

### 3.7 Genomic prediction of the AESPI

In five-fold cross-validation of 197 accessions, the prediction accuracy of the AESPI was 0.09 ± 0.04 with markers only, 0.04 ± 0.05 with markers and plant type and −0.10 ± 0.06 with plant type only (Figure S6; Table S13). Within plant type, the accuracy with markers was 0.01 for determinate and −0.05 for indeterminate accessions. Selection concordance for the top 20% was 0.16 with markers only, 0.17 with markers and plant type and 0.18 with plant type only. A model with markers and plant type trained on 2023 BLUEs predicted 2024 BLUEs with an accuracy of 0.07, against −0.02 for plant type only and 0.18 for each accession’s own 2023 BLUE. For accessions tested only in 2024 (n = 33), the accuracy was −0.14 with markers and plant type and −0.29 with plant type only; for accessions tested only in 2023 (n = 18), the values were 0.24 and −0.18.

## 4. Discussion

### 4.1 Most root crown traits were season-specific

Root crown traits varied among accessions within seasons, but most of that variation did not persist across seasons. Twenty of the 31 traits had significant accession variance in at least one season, yet only five had significant accession variance across seasons (none after multiplicity adjustment), and nine had a combined accession variance of zero, mostly diameter, fineness and allocation traits with significant accession × year interaction (Table 2; Figure 2). With 31 tests at P < 0.05, about 1.6 nominal results are expected by chance, so the five stable traits are candidates rather than established stable traits. Field root traits respond to soil water, nutrients and structure, and genotypes differ in this plasticity (Schneider & Lynch, 2020); deep-root traits of wheat likewise required evaluation in several field environments before genotypes could be ranked for breeding (Wasson et al., 2014). The traits that were stable across seasons were counts and angles (number of holes, root tips, maximum number of roots, shallow angle frequency and average orientation), whereas traits describing root thickness and the distribution of length among diameter classes changed rank between seasons. For shallow angle frequency and average orientation, H² in 2024 was 0.02 and 0.03, so the tests of their between-season covariance rest on small season variances and are weakly informative. For breeding, this means that selection on diameter and fineness traits from a single season is unlikely to be repeated in the next, and that these traits need multi-environment means before they are used. The stability estimates come from two seasons at one site, and in 2023 plant type could not be separated from field position (Section 2.1), so the season-specific traits may be stable under a wider set of environments, and the stable traits may not be stable across sites.

### 4.2 Shallow rooting and fewer, less branched roots were associated with grain yield

Within plant type, accessions with a greater share of roots at shallow angles yielded more grain, and accessions with more root tips, more roots and higher branching intensity yielded less (Table 3). The positive association of shallow angle frequency was the only positive one, was consistent in sign across the 2023, 2024 and combined genetic correlations, and corresponded to 75 kg ha⁻¹ per SD, about 8% of mean yield. Shallow basal root growth angle concentrates roots in the topsoil, where P is most available, and improves P acquisition in low-P soils (Ge et al., 2000; Lynch & Brown, 2001; Lynch, 2011; Miguel et al., 2015). The soils of the southeastern United States hold P bound to iron and aluminum oxides (Chakraborty et al., 2021), so topsoil foraging is a plausible explanation for the association, but soil P and plant P uptake were not measured in this study. The negative associations of root number and branching with yield agree with evidence that additional axial roots and lateral branches carry a metabolic cost, and that maize genotypes with fewer crown roots acquired more N and water under limitation (Saengwilai et al., 2014; Lynch, 2015; Gao & Lynch, 2016). Whether a similar cost operates in WL, which also forms cluster roots under low P (Lambers et al., 2013), remains to be tested.

The genetic correlations had wide confidence intervals that included zero, and several estimates for traits with small genetic variance fell outside −1 to 1 (Table 3; Figure 4). Genetic correlations involving traits with low heritability have large sampling errors (Holland, 2006), and shallow angle frequency had an H² of only 0.02 in 2024, and the variance-of-sum method used here treats the three variance estimates as independent when computing standard errors. In 2023, plant type was confounded with field position, so conditioning on plant type in that season is incomplete. The phenotypic correlations within plant type are therefore the primary evidence for the root–yield relationship, and the consistency of sign across seasons is the main support from the genetic correlations. With these caveats, no root trait proposed for P acquisition or erosion control showed a consistent unfavorable genetic correlation with grain yield, and the trait with the largest weight in the AESPI, shallow angle frequency, had a favorable one.

### 4.3 Plant type, not root architecture, accounted for seed weight and alkaloid status

Plant type explained most of the variation among accessions in HSW and alkaloid status but little of the variation in grain yield (Table 2). Determinate and indeterminate WL differ in branching habit, phenology and seed traits (Huyghe, 1997), and in this panel nearly all determinate plots were sweet, whereas most indeterminate plots were bitter (Table S7). Low alkaloid content in modern WL cultivars is controlled mainly by the *pauper* locus on chromosome 18 (Mancinotti et al., 2023), so the association of alkaloid status with plant type likely reflects the breeding history of the determinate lines rather than any link with plant architecture. The pooled correlations of root traits with HSW and alkaloid status (|*r*| up to 0.64) largely disappeared within plant type, with two traits remaining weakly correlated with HSW (|*r*| ≤ 0.22) (Figure 3; Figure S2), which shows that root–seed associations estimated across plant types reflect the plant-type contrast rather than genetic covariation within types. Analyses of WL panels that combine plant types should therefore condition on plant type, as was done here for the correlations, the GWAS and the genomic prediction baselines (Werner et al., 2020).

### 4.4 Marker-based signal was limited

With plant type fixed, marker-based heritability was significant for grain yield, root width, alkaloid status, branching intensity and convex area, but was near zero for the five root traits with stable accession variance; without plant type, many root traits had significant marker-based heritability, reflecting the plant-type contrast captured by the markers (Table S8). The panel had moderate structure, with PC1 associated with plant type, and LD reached background within about 200 kb (Figure 5), so the median spacing of 259 bp between SNPs was sufficient to tag most regions. The absence of MLM associations, and the single-season and mostly rare-variant loci detected by FarmCPU and BLINK, are consistent with the low heritability of the root traits and the size of the panel, both of which limit the power of GWAS (Korte & Farlow, 2013). Multiple-testing correction is conservative for the MLM (Kaler et al., 2020), and effects of loci detected in small panels are overestimated (Xu, 2003); loci detected in one season under field conditions often fail to replicate (Brachi et al., 2011). The 12 root-trait loci reported here (Table S9) are therefore candidates that require validation in independent populations, and no locus is proposed for marker-assisted selection. Of the two positive controls, alkaloid status yielded loci from combined BLUEs, but none was on chromosome 18, where the *pauper* locus lies (Mancinotti et al., 2023), and the scan without the plant-type covariate detected none. HSW (H² = 0.78) had no locus in any scan, including without the plant-type covariate, and its h²_SNP_ was 0.00 once plant type was fitted. The positive controls therefore did not perform as expected, and the absence of loci for root traits is best read as limited power of this panel and genotype data rather than as evidence against genetic control.

### 4.5 A literature-weighted Smith–Hazel index can be selected phenotypically

The AESPI combined nine root traits chosen from the literature as proxies for P acquisition and erosion control (Lynch & Brown, 2001; Freschet et al., 2021) with Smith–Hazel weights (Smith, 1936; Hazel, 1943). Because the weights scale with genetic variance and covariance, the index placed most weight on shallow angle frequency, fine-root length fraction, total root length and branching intensity, and little on the five traits without genetic variance across seasons (Table 1). The resulting index had a higher heritability than any of its component traits in these data, as expected when weights are estimated from the same data, and a significant between-season genetic covariance, with r_G_ at the upper bound of 1.00 and no estimable confidence interval, whereas the earlier index of the same traits with fixed weights had an H² of 0.02 (Table 2; Table 4). Combining functional choice of traits with genetic weighting therefore produced a selection criterion with more consistent ranking across seasons than the fixed-weight index or most single traits, within the two seasons used to derive it; this needs confirmation in independent seasons.

Selection on the AESPI in one season gave mean responses of the AESPI in the other season (0.36 to 0.39 SD) above the range of random selection, although both bootstrap confidence intervals included zero, and above the 0.24 SD expected from its cross-season predictability, consistent with weights estimated in the same seasons. Grain yield responses were small and uncertain (95% CI −0.22 to 0.38 and −0.23 to 0.58 SD, which do not exclude a loss of about 0.2 SD), and the AESPI was not correlated with grain yield, HSW, alkaloid status or plant type (Figure 6). Within this panel, AESPI selection therefore produced no detectable change in grain yield, and accessions with both high AESPI and high grain yield were present in both plant types. Along the expected-response frontier, placing up to half of the selection weight on the AESPI did not reduce the expected grain yield response, but the root value response at that weight was about half of that from the AESPI alone (Table 4; Figure 6C). The restricted index increased the AESPI and HSW while holding grain yield constant; its HSW response from 2023 to 2024 coincided with a low share of determinate accessions among those selected (9%, against 23% of all accessions), so it may reflect plant-type composition rather than a root–seed relationship. The restricted index illustrates how a breeding program could improve root traits without changing yield (Kempthorne & Nordskog, 1959; Céron-Rojas & Crossa, 2022).

Two limitations qualify these results. First, genetic correlations were estimable for only 21 of the 55 trait pairs, so the genetic covariance matrix was largely diagonal and the index weights mainly reflect the heritability of each trait and its economic weight. Second, the services themselves were not measured: the AESPI ranks accessions by root traits proposed as proxies for P acquisition and erosion control (Freschet et al., 2021; Griffiths et al., 2022), and its value depends on whether these traits deliver the services in the field. Measurements of P uptake, soil P and soil loss on accessions contrasting in the AESPI are needed before the index is used as a service criterion (Griffin et al., 2025).

### 4.6 Limitations

The study used one site and two seasons, so stability estimates apply to these environments. In 2023, plant type could not be separated from field position, which affects every plant-type-conditioned estimate for that season, including the root–yield correlations. Roots were sampled at pod maturity, whereas cover-crop services are delivered during winter vegetative growth; root models had no plant-density covariate, and phenology was not used as a covariate. No forage, P uptake or soil loss was measured, so the AESPI ranks accessions only by proposed proxies. Index weights, heritability and cross-season responses were estimated in the same two seasons and are optimistic. Confirmation in independent seasons and sites is needed.

### 4.7 Genomic prediction did not capture the index

Genomic prediction accuracy of the AESPI was 0.09 or less, and an accession’s own 2023 BLUE predicted its 2024 value better than markers with plant type (Section 3.7). Low accuracy is expected with 197 lines, an index H² of 0.28 and near-zero SNP heritability of its main component traits (Daetwyler et al., 2008), so genomic selection for root-based indices in WL will require larger training populations and more environments (Heffner et al., 2009), and high-throughput predictors such as spectral data used in phenomic selection may help (Rincent et al., 2018).

## 5. Conclusions

Field shovelomics of 230 WL accessions over two seasons showed that most root crown traits were season-specific, and that five count and angle traits had significant genetic variance across seasons (none after multiplicity adjustment). Within plant type, shallow angle frequency was positively associated with grain yield, and root number and branching were negatively associated, with no root trait proposed for P acquisition or erosion control showing a consistent unfavorable genetic correlation with yield (confidence intervals included zero). Plant type accounted for the variation in seed weight and alkaloid status and for their apparent associations with root traits. A Smith–Hazel index of nine literature-selected root traits was moderately heritable and gave positive mean responses to phenotypic selection across seasons with no detectable change in grain yield, although bootstrap intervals included zero and weights and evaluation used the same two seasons; GWAS and genomic prediction did not resolve it in this panel. Breeders of dual-purpose WL can therefore evaluate shallow root angle and the AESPI alongside grain yield within plant type, evaluate diameter and fineness traits across environments, and test whether the AESPI delivers P acquisition and erosion control in the field.

## Abbreviations

AESPI: Acid-soil Ecosystem-Service Potential Index;
AR1: first-order autoregressive;
BLINK: Bayesian-information and linkage-disequilibrium iteratively nested keyway;
BLUE: best linear unbiased estimate;
BLUP: best linear unbiased prediction;
FarmCPU: fixed and random model circulating probability unification;
GBLUP: genomic best linear unbiased prediction;
GWAS: genome-wide association study;
*G×Y*: genotype × year interaction;
*H*²: broad-sense heritability;
*h²_SNP_*: SNP-based heritability;
HSW: 100-seed weight;
LD: linkage disequilibrium;
LRT: likelihood-ratio test;
MLM: mixed linear model;
NPGS: USDA National Plant Germplasm System;
PC: principal component;
PT: plant type;
*r_G_*: genetic correlation;
REML: restricted maximum likelihood;
RVE: RhizoVision Explorer;
SD: standard deviation;
SNP: single-nucleotide polymorphism;
WL: white lupin.

## Author Contributions

**Oluwaseye Gideon Oyebode**: Conceptualization; data curation; formal analysis; funding acquisition; investigation; methodology; software; validation; visualization; writing – original draft; writing – review and editing. **Mark Philip Castillo**: Data curation; methodology; investigation; writing – review and editing. **Francis Manze**: methodology; investigation; writing – review and editing. **Sajid Hanif**: Investigation; writing – review and editing. **Jagdeep Singh**: Investigation; writing – review and editing. **Alvaro Sanz-Saez**: Conceptualization; funding acquisition; methodology; resources; supervision; writing – review and editing. **Marnin Wolfe**: Conceptualization; funding acquisition; methodology; project administration; resources; software; supervision; writing – review and editing.

## Acknowledgments

The authors gratefully acknowledge the staff of Auburn University’s E.V. Smith Research Center Plant Breeding Unit for their support. This work was supported by the Southern Sustainable Agriculture Research and Education (SARE) Graduate Student Grant (project GS24-315).

## Declaration of Generative AI Use

During preparation of this manuscript, the authors used an AI assistant (Claude, Anthropic) for R code debugging. The authors reviewed all output and take full responsibility for the content.

## Data Availability Statement

The white lupin low-pass whole-genome sequencing dataset is available through the NCBI Sequence Read Archive (SRA) under BioProject PRJNA1505808, titled “Genomic diversity and population genomics resource for white lupin breeding.” Plot-level root, grain yield, 100-seed weight and alkaloid data, accession passport data, all analysis code and result files are deposited in Zenodo (https://doi.org/[DOI to be added]).

## Supplemental Material

The Supplemental Material contains the following tables and figures.

**Table S1.** RhizoVision Explorer (RVE) settings (a) and definitions of the 31 root crown traits and three agronomic traits (b). RVE traits follow Seethepalli et al. (2021); derived traits were computed from plot-level RVE outputs. Traits marked with an asterisk were analyzed on the natural-log scale.

**Table S2.** Grain yield models with the season-specific stand covariate (primary model), a stand count centered across seasons and no stand covariate: number of plots, accession and accession × year variances, P value of the accession variance, Cullis H² (combined and per season) and Spearman correlation of accession BLUEs with the primary model.

**Table S3.** Variance components and heritability of all traits from the combined model (Eq. 1) and single-season models: accession and accession × year variances, unadjusted likelihood-ratio test P values, Benjamini–Hochberg q of the accession variance across the 31 root traits, Cullis H², number of outlier plots removed and plant-type R² on combined BLUEs.

**Table S4.** Between-season stability of all traits: season genetic variances from the unstructured model (Eq. 5), between-season genetic correlation (r_G_) with 95% CI, one-sided P and Benjamini–Hochberg q for positive covariance, model used (US, unstructured; CS, compound symmetry) and cross-season predictability.

**Table S5.** Pearson correlations of combined accession BLUEs of root traits with grain yield, 100-seed weight and alkaloid status, pooled and conditioned on plant type, with Benjamini–Hochberg q (a); and change in grain yield per SD of each root trait, pooled and within plant type, with the correlation detectable with 80% power (b).

**Table S6.** Genetic correlations (r_G_) of root traits with grain yield and 100-seed weight per season and across seasons, estimated by the variance-of-sum method, with SE and delta-method 95% CI (a); n.e., not estimable. Bootstrap intervals (accessions resampled within season) for shallow angle frequency (b).

**Table S7.** Alkaloid status: percentage of bitter plots by plant type and season (a); latent-scale heritability within indeterminate accessions (b); Spearman correlations between the proportion of bitter plots per accession and root trait BLUEs within indeterminate accessions (c).

**Table S8.** SNP-based heritability (h²_SNP_ ± SE) of all traits from accession BLUEs, with plant type fixed (model A) or not fitted (model B), for combined and single-season BLUEs, with likelihood-ratio test P (primary test) and one-sided Wald P.

**Table S9.** Genome-wide association: number of scans and of SNPs at q ≤ 0.05 by trait, data set, covariates and model (a); lead SNPs with position, minor allele frequency, P and q, minor-allele carriers by plant type, effect direction per season and extent of the linkage-disequilibrium block (b).

**Table S10.** Root trait screening: result of each criterion for the 31 root traits (a); number of traits passing under unadjusted and adjusted stability tests (b); traits passing at r_G_ cutoffs from 0 to 0.7 (c).

**Table S11.** Genetic (G, a) and phenotypic (P, b) (co)variance matrices, in SD units, of the nine AESPI traits, grain yield and 100-seed weight, used to compute the Smith–Hazel coefficients (Eq. 8). Off-diagonal genetic covariances that could not be estimated were set to zero.

**Table S12.** Expected genetic responses (SD units) in grain yield, 100-seed weight and AESPI value along the trade-off frontier, by relative weight on the AESPI, with grain yield, 100-seed weight and the nine root traits as index traits (a). Realized cross-season responses of each selection strategy (mean z of selected accessions in the other season), with 95% bootstrap CI, 2.5th to 97.5th percentiles of 1,000 random selections and percentage of determinate accessions selected (b).

**Table S13.** Genomic prediction of the AESPI: five-fold cross-validation (20 repeats) by model and subset, with mean accuracy (SD), accuracy divided by √H² and selection concordance (a); prediction of 2024 BLUEs from 2023 data (b); prediction of accessions tested in only one season (c).

**Figure S1.** Weather at the field site during the 2023–2024 and 2024–2025 seasons from planting to harvest: daily temperature (minimum to maximum ribbon, mean line), cumulative precipitation, vapor pressure deficit, shortwave solar radiation and cumulative growing degree days (base 0 °C). Data from NASA POWER via EnvRtype (Costa-Neto et al., 2021).

**Figure S2.** Pearson correlations among combined accession BLUEs after conditioning on plant type; layout as in Figure 3.

**Figure S3.** SNP-based heritability (with 95% CI) against combined Cullis H² for all traits, with plant type fixed (model A) and not fitted (model B). The dashed line is the 1:1 line.

**Figure S4.** Manhattan plots of combined BLUEs for (A) the AESPI, (B) the screened index (shallow angle frequency) and (C) the earlier fixed-weight nine-trait index. Colors show the association model (MLM, FarmCPU, BLINK); the dashed line is the M_eff_-based Bonferroni threshold; black circles mark SNPs at q ≤ 0.05.

**Figure S5.** Manhattan plots of the positive-control traits: (A) 100-seed weight and (B) alkaloid status, combined BLUEs without the plant-type covariate, and (C) proportion of bitter plots within indeterminate accessions. Symbols as in Figure S4.

**Figure S6.** Genomic prediction of the AESPI by five-fold cross-validation (20 repeats): (A) prediction accuracy by model, (B) accuracy divided by √H², (C) selection concordance for the top and bottom 20%, with the dashed line at the 0.2 expected by chance, and (D) accuracy of predicting 2024 BLUEs from 2023 data.

