## Supplementary tables and figures for "Genetic variation in root-crown traits and selection potential for white lupin as a dual-purpose grain and cover crop"

**Supplemental Material**

Root crown traits and a Smith–Hazel index for dual-purpose white lupin

**Table S1.** RhizoVision Explorer (RVE) settings (a) and definitions of the 31 root crown traits and three agronomic traits (b). RVE traits follow Seethepalli et al. (2021); derived traits were computed from plot-level RVE outputs. Traits marked with an asterisk were analyzed on the natural-log scale.

**(a) RhizoVision Explorer settings**

| Setting | Value |
| --- | --- |
| RhizoVision Explorer version | 2.0.3 |
| Root type | Whole root |
| Image thresholding level | 200 |
| Invert images | false |
| Keep largest component | true |
| Filter noisy components on background | false |
| Maximum background noisy component size | 0 |
| Filter noisy components on foreground | false |
| Maximum foreground noisy component size | 0 |
| Enable edge smoothing | true |
| Edge smoothing threshold | 4 |
| Enable root pruning | true |
| Root pruning threshold | 5 |
| Convert pixels to physical units | true |
| Pixels per mm | 15 |
| Pixel to millimetre conversion factor | 0.0666667 |
| Diameter range 1 (mm) | 0 to 0.03 |
| Diameter range 2 (mm) | 0.03 to 0.5 |
| Diameter range 3 (mm) | 0.5 to 2 |
| Diameter range 4 (mm) | 2 to 5 |
| Diameter range 5 (mm) | above 5 |
| Save segmented images | true |
| Segmented image file name suffix | _seg |
| Save processed feature images | true |
| Processed image file name suffix | _features |

**(b) Trait definitions**

| Trait | Unit | Definition | Source or formula |
| --- | --- | --- | --- |
| Total root length | mm | Sum of the lengths of all root skeleton segments | RVE |
| Branching intensity | tips mm⁻¹ | Root tips per unit total root length | Root tips / total root length |
| Shallow angle frequency | proportion | Fraction of root length oriented 0 to 30° from horizontal | RVE |
| Length:volume ratio* | mm mm⁻³ | Total root length per unit root volume | Total root length / volume |
| Gap index* | proportion | Area of enclosed holes relative to network area | Number of holes × average hole size / network area |
| Lower allocation ratio | proportion | Share of network area in the lower region of the root crown | Lower root area / network area |
| Fine-root length fraction | proportion | Share of total root length in the two finest diameter classes | Length in classes 1 and 2 / total root length |
| Width:depth ratio | ratio | Root crown width divided by depth | RVE |
| Median diameter* | mm | Median root diameter along the skeleton | RVE |
| Root tips | count | Number of root tips (skeleton end points) | RVE |
| Median number of roots | count | Median number of roots crossing horizontal lines through the image | RVE |
| Maximum number of roots | count | Maximum number of roots crossing any horizontal line | RVE |
| Network area | mm² | Area of all root pixels | RVE |
| Convex area | mm² | Area of the convex hull around the root crown | RVE |
| Surface area | mm² | Root surface area, with skeleton segments modeled as cylinders | RVE |
| Volume | mm³ | Root volume, with skeleton segments modeled as cylinders | RVE |
| Perimeter | mm | Length of the outline of the root network | RVE |
| Depth | mm | Vertical extent of the root crown | RVE |
| Width | mm | Horizontal extent of the root crown | RVE |
| Solidity | proportion | Network area divided by convex area | RVE |
| Lower root area | mm² | Network area in the lower region of the root crown | RVE |
| Average diameter | mm | Mean root diameter along the skeleton | RVE |
| Maximum diameter | mm | Maximum root diameter along the skeleton | RVE |
| Average orientation | degrees | Mean angle of root segments from horizontal | RVE |
| Medium angle frequency | proportion | Fraction of root length oriented 30 to 60° from horizontal | RVE |
| Steep angle frequency | proportion | Fraction of root length oriented 60 to 90° from horizontal | RVE |
| Number of holes | count | Number of background regions enclosed by roots | RVE |
| Average hole size* | mm² | Mean area of enclosed holes | RVE |
| Coarse-root length fraction | proportion | Share of total root length in the two coarsest diameter classes | Length in classes 4 and 5 / total root length |
| Circularity* | ratio | Compactness of the root network | 4π × network area / perimeter² |
| Diameter diversity | index | Shannon diversity of root length across the five diameter classes | −Σ p ln p over diameter classes |
| Grain yield | kg ha⁻¹ | Plot grain yield | Plot combine |
| 100-seed weight | g | Weight of 100 seeds | Harvest sample |
| Alkaloid status | 0/1 | Alkaloid present (1) or absent (0) in flower sap, Dragendorff spot test | Flowering |

**Table S2.** Grain yield models with the season-specific stand covariate (primary model), a stand count centered across seasons and no stand covariate: number of plots, accession and accession × year variances, P value of the accession variance, Cullis H² (combined and per season) and Spearman correlation of accession BLUEs with the primary model.

| Stand covariate | Plots | σ²G | σ²G×Y | P(G) | H² combined | H² 2023 | H² 2024 | Spearman r with primary |
| --- | --- | --- | --- | --- | --- | --- | --- | --- |
| Within accession and season (primary) | 765 | 46,800 | 53,000 | <0.001 | 0.41 | 0.73 | 0.63 | 1.00 |
| Centered across seasons | 765 | 0.0107 | 16,200 | 0.498 | 0.00 | 0.43 | 0.15 | 0.76 |
| None | 765 | 43,900 | 43,300 | <0.001 | 0.40 | 0.68 | 0.63 | 0.98 |

**Table S3.** Variance components and heritability of all traits from the combined model (Eq. 1) and single-season models: accession and accession × year variances, unadjusted likelihood-ratio test P values, Benjamini–Hochberg q of the accession variance across the 31 root traits, Cullis H², number of outlier plots removed and plant-type R² on combined BLUEs.

| Trait | Plots | σ²G | σ²G×Y | P(G) | q(G) | P(G×Y) | H² comb. | H² 2023 | P 2023 | H² 2024 | P 2024 | Outliers | PT R² |
| --- | --- | --- | --- | --- | --- | --- | --- | --- | --- | --- | --- | --- | --- |
| Grain yield | 765 | 46,800 | 53,000 | <0.001 |  | <0.001 | 0.41 | 0.73 | <0.001 | 0.63 | <0.001 | 0 | 0.03 |
| 100-seed weight | 788 | 6.34 | 0.801 | <0.001 |  | 0.005 | 0.78 | 0.83 | <0.001 | 0.69 | <0.001 | 4 | 0.62 |
| Alkaloid status | 793 | 0.0129 | 0.0217 | 0.010 |  | <0.001 | 0.27 | 0.54 | <0.001 | 0.49 | <0.001 | 0 | 0.71 |
| Total root length | 687 | 9,760 | 10,600 | 0.116 | 0.516 | 0.159 | 0.16 | 0.22 | 0.032 | 0.27 | 0.018 | 1 | 0.03 |
| Branching intensity | 685 | 0.00000000524 | 0.0000142 | 1.000 | 1.000 | 0.001 |  | 0.36 | 0.002 | 0.21 | 0.050 | 3 | 0.07 |
| Shallow angle frequency | 687 | 0.000134 | 0.00000000995 | 0.024 | 0.287 | 1.000 | 0.20 | 0.14 | 0.151 | 0.02 | 0.437 | 1 | 0.05 |
| Length:volume ratio* | 680 | 0.0000000956 | 0.0128 | 1.000 | 1.000 | 0.018 | 0.00 | 0.31 | 0.010 | 0.17 | 0.094 | 1 | 0.42 |
| Gap index* | 678 | 0.0000000645 | 0.0102 | 1.000 | 1.000 | 0.226 | 0.00 | 0.20 | 0.076 | 0.00 | 1.000 | 4 | 0.55 |
| Lower allocation ratio | 682 | 0.00000011 | 0.00107 | 1.000 | 1.000 | 0.032 | 0.00 | 0.14 | 0.146 | 0.20 | 0.060 | 4 | 0.05 |
| Fine-root length fraction | 688 | 0.0000331 | 0.000145 | 0.266 | 0.598 | 0.021 | 0.08 | 0.32 | 0.003 | 0.21 | 0.058 | 0 | 0.39 |
| Width:depth ratio | 686 | 0.0006 | 0.00062 | 0.311 | 0.598 | 0.374 | 0.06 | 0.19 | 0.071 | 0.02 | 0.481 | 2 | 0.03 |
| Median diameter* | 687 | 0.00052 | 0.00402 | 0.339 | 0.598 | 0.009 | 0.05 | 0.41 | <0.001 | 0.10 | 0.234 | 1 | 0.43 |
| Maximum number of roots | 687 | 0.597 | 0.000000211 | 0.046 | 0.287 | 0.497 | 0.20 | 0.19 | 0.070 | 0.11 | 0.222 | 1 | 0.02 |
| Root tips | 685 | 59.1 | 8.6 | 0.038 | 0.287 | 0.421 | 0.23 | 0.30 | 0.004 | 0.18 | 0.081 | 3 | 0.01 |
| Number of holes | 684 | 82.5 | 18.1 | 0.029 | 0.287 | 0.368 | 0.25 | 0.07 | 0.299 | 0.28 | 0.013 | 3 | 0.01 |
| Perimeter | 685 | 11,800 | 20,700 | 0.204 | 0.587 | 0.025 | 0.11 | 0.25 | 0.016 | 0.26 | 0.020 | 3 | 0.12 |
| Median number of roots | 686 | 0.0366 | 0.0288 | 0.221 | 0.587 | 0.339 | 0.11 | 0.17 | 0.096 | 0.06 | 0.353 | 2 | 0.29 |
| Solidity | 681 | 0.0000386 | 0.0000736 | 1.000 | 1.000 | 0.221 | 0.10 | 0.17 | 0.109 | 0.15 | 0.132 | 2 | 0.16 |
| Network area | 687 | 11,800 | 25,900 | 0.224 | 0.587 | 0.110 | 0.10 | 0.26 | 0.016 | 0.27 | 0.016 | 1 | 0.00 |
| Width | 687 | 20.7 | 62 | 0.227 | 0.587 | 0.063 | 0.10 | 0.32 | 0.003 | 0.20 | 0.090 | 1 | 0.10 |
| Convex area | 687 | 277,000 | 450,000 | 0.212 | 0.587 | 0.148 | 0.12 | 0.04 | 0.388 | 0.29 | 0.013 | 1 | 0.06 |
| Average orientation | 685 | 0.439 | 0.000000232 | 0.046 | 0.287 | 0.499 | 0.17 | 0.06 | 0.327 | 0.03 | 0.412 | 2 | 0.06 |
| Surface area | 686 | 291,000 | 1,190,000 | 0.302 | 0.598 | 0.059 | 0.07 | 0.26 | 0.020 | 0.27 | 0.017 | 2 | 0.08 |
| Circularity* | 687 | 0.00229 | 0.0165 | 0.330 | 0.598 | 0.012 | 0.06 | 0.23 | 0.026 | 0.27 | 0.022 | 1 | 0.34 |
| Depth | 688 | 6.37 | 20.9 | 0.363 | 0.598 | 0.224 | 0.05 | 0.02 | 0.413 | 0.16 | 0.130 | 0 | 0.00 |
| Maximum diameter | 688 | 0.072 | 0.849 | 0.407 | 0.614 | 0.028 | 0.03 | 0.23 | 0.036 | 0.28 | 0.011 | 0 | 0.11 |
| Lower root area | 686 | 3,930 | 36,000 | 0.366 | 0.598 | 0.010 | 0.04 | 0.33 | 0.002 | 0.30 | 0.009 | 0 | 0.00 |
| Medium angle frequency | 686 | 0.00000113 | 0.000063 | 0.487 | 0.614 | 0.106 | 0.01 | 0.21 | 0.058 | 0.14 | 0.157 | 0 | 0.01 |
| Steep angle frequency | 684 | 0.0000723 | 0.00000000537 | 0.076 | 0.394 | 0.493 | 0.14 | 0.00 | 0.498 | 0.05 | 0.357 | 2 | 0.06 |
| Average hole size* | 682 | 0.0000000319 | 0.0334 | 0.495 | 0.614 | 0.010 | 0.00 | 0.36 | 0.001 | 0.05 | 0.363 | 1 | 0.39 |
| Volume | 679 | 1.22 | 6,090,000 | 0.419 | 0.614 | 0.024 | 0.00 | 0.25 | 0.034 | 0.23 | 0.031 | 2 | 0.12 |
| Coarse-root length fraction | 688 | 0.00000000569 | 0.000597 | 0.491 | 0.614 | <0.001 | 0.00 | 0.39 | <0.001 | 0.21 | 0.054 | 0 | 0.46 |
| Average diameter | 687 | 0.000000109 | 0.0148 | 0.490 | 0.614 | 0.027 | 0.00 | 0.23 | 0.047 | 0.19 | 0.063 | 1 | 0.35 |
| Diameter diversity | 683 | 0.0000000297 | 0.000496 | 1.000 | 1.000 | <0.001 | 0.00 | 0.37 | 0.001 | 0.24 | 0.029 | 5 | 0.24 |

* natural-log scale. q(G), Benjamini–Hochberg across the 31 root traits.

**Table S4.** Between-season stability of all traits: season genetic variances from the unstructured model (Eq. 5), between-season genetic correlation (rG) with 95% CI, one-sided P and Benjamini–Hochberg q for positive covariance, model used (US, unstructured; CS, compound symmetry) and cross-season predictability.

| Trait | σ²G 2023 | σ²G 2024 | rG | 95% CI | One-sided P | q | Model | Predictability |
| --- | --- | --- | --- | --- | --- | --- | --- | --- |
| Grain yield | 85,200 | 141,000 | 0.45 | 0.22, 0.62 | <0.001 |  | US | 0.30 |
| 100-seed weight | 7.71 | 6.24 | 0.90 | 0.75, 0.96 | <0.001 |  | US | 0.68 |
| Alkaloid status | 0.0505 | 0.0254 | 0.39 | 0.06, 0.64 | 0.008 |  | US | 0.20 |
| Total root length | 37,900 | 17,200 | 0.39 | -0.36, 0.84 | 0.118 | 0.612 | US | 0.10 |
| Branching intensity | 0.0000226 | 0.00000942 | -0.24 | -0.66, 0.29 | 0.978 | 0.997 | US | -0.07 |
| Shallow angle frequency | 0.000356 | 0.0000726 | 1.00 | n.e. | 0.018 | 0.280 | US | 0.06 |
| Length:volume ratio | 0.0132 | 0.0123 | -0.37 | -0.86, 0.48 | 0.834 | 0.923 | US | -0.08 |
| Gap index | 0.0265 | 0.0000000605 | 0.00 | n.e. | 0.544 | 0.733 | CS | -0.00 |
| Lower allocation ratio | 0.000829 | 0.00159 | -0.28 | -0.83, 0.54 | 0.754 | 0.899 | US | -0.05 |
| Fine-root length fraction | 0.000219 | 0.000149 | 0.19 | -0.38, 0.65 | 0.259 | 0.670 | US | 0.05 |
| Width:depth ratio | 0.00509 | 0.000000113 | 0.49 | n.e. | 0.448 | 0.694 | CS | 0.06 |
| Median diameter | 0.00594 | 0.0019 | 0.14 | -0.54, 0.71 | 0.348 | 0.690 | US | 0.03 |
| Maximum number of roots | 1.29 | 0.363 | 0.96 | -1.00, 1.00 | 0.045 | 0.280 | US | 0.14 |
| Root tips | 271 | 45.9 | 0.58 | -0.41, 0.94 | 0.037 | 0.280 | US | 0.14 |
| Number of holes | 63.2 | 112 | 0.96 | -1.00, 1.00 | 0.029 | 0.280 | US | 0.13 |
| Perimeter | 86,800 | 26,200 | 0.26 | -0.39, 0.73 | 0.211 | 0.670 | US | 0.07 |
| Median number of roots | 0.188 | 0.0262 | 0.53 | -0.95, 1.00 | 0.224 | 0.670 | US | 0.06 |
| Solidity | 0.000114 | 0.000109 | 0.35 | -0.60, 0.89 | 0.500 | 0.705 | US | 0.05 |
| Network area | 105,000 | 28,000 | 0.20 | -0.40, 0.68 | 0.255 | 0.670 | US | 0.05 |
| Width | 234 | 41.3 | 0.21 | -0.39, 0.69 | 0.243 | 0.670 | US | 0.05 |
| Convex area | 537,000 | 749,000 | 0.44 | -0.84, 0.97 | 0.209 | 0.670 | US | 0.04 |
| Average orientation | 0.878 | 0.253 | 1.00 | n.e. | 0.044 | 0.280 | US | 0.04 |
| Surface area | 3,160,000 | 1,150,000 | 0.13 | -0.44, 0.63 | 0.325 | 0.690 | US | 0.03 |
| Circularity | 0.0178 | 0.0198 | 0.12 | -0.41, 0.59 | 0.330 | 0.690 | US | 0.03 |
| Depth | 8.85 | 34.3 | 0.37 | -0.99, 1.00 | 0.358 | 0.690 | US | 0.02 |
| Maximum diameter | 0.889 | 0.94 | 0.08 | -0.52, 0.63 | 0.406 | 0.690 | US | 0.02 |
| Lower root area | 93,000 | 27,500 | 0.06 | -0.39, 0.49 | 0.401 | 0.690 | US | 0.02 |
| Medium angle frequency | 0.000129 | 0.0000447 | 0.02 | -0.71, 0.73 | 0.487 | 0.705 | US | 0.00 |
| Steep angle frequency | 0.0000000144 | 0.0000343 | 1.00 | n.e. | 0.423 | 0.690 | CS | 0.00 |
| Average hole size | 0.0573 | 0.0112 | -0.12 | -0.74, 0.60 | 0.620 | 0.801 | US | -0.02 |
| Volume | 11,900,000 | 4,650,000 | -0.08 | -0.60, 0.49 | 0.743 | 0.899 | US | -0.02 |
| Coarse-root length fraction | 0.000793 | 0.000414 | -0.22 | -0.61, 0.27 | 0.820 | 0.923 | US | -0.06 |
| Average diameter | 0.0129 | 0.015 | -0.73 | -1.00, 0.88 | 0.949 | 0.997 | US | -0.15 |
| Diameter diversity | 0.000735 | 0.000323 | -0.67 | -0.94, 0.11 | 0.997 | 0.997 | US | -0.20 |

**Table S5.** Pearson correlations of combined accession BLUEs of root traits with grain yield, 100-seed weight and alkaloid status, pooled and conditioned on plant type, with Benjamini–Hochberg q (a); and change in grain yield per SD of each root trait, pooled and within plant type, with the correlation detectable with 80% power (b).

**(a) Correlations**

| Root trait | Agronomic trait | n | r pooled | q pooled | r conditioned | q conditioned |
| --- | --- | --- | --- | --- | --- | --- |
| Total root length | Grain yield | 223 | -0.14 | 0.058 | -0.11 | 0.146 |
| Total root length | 100-seed weight | 224 | -0.10 | 0.171 | 0.06 | 0.485 |
| Total root length | Alkaloid status | 224 | -0.19 | 0.008 | -0.08 | 0.292 |
| Shallow angle frequency | Grain yield | 223 | 0.23 | 0.001 | 0.20 | 0.006 |
| Shallow angle frequency | 100-seed weight | 224 | 0.24 | <0.001 | 0.11 | 0.160 |
| Shallow angle frequency | Alkaloid status | 224 | 0.21 | 0.003 | 0.03 | 0.750 |
| Width:depth ratio | Grain yield | 222 | -0.08 | 0.271 | -0.05 | 0.519 |
| Width:depth ratio | 100-seed weight | 223 | -0.14 | 0.043 | 0.00 | 0.967 |
| Width:depth ratio | Alkaloid status | 223 | -0.17 | 0.019 | -0.02 | 0.843 |
| Median diameter | Grain yield | 223 | 0.10 | 0.152 | -0.00 | 0.973 |
| Median diameter | 100-seed weight | 224 | 0.53 | <0.001 | 0.02 | 0.789 |
| Median diameter | Alkaloid status | 224 | 0.53 | <0.001 | -0.06 | 0.453 |
| Root tips | Grain yield | 222 | -0.21 | 0.003 | -0.20 | 0.007 |
| Root tips | 100-seed weight | 223 | -0.08 | 0.293 | -0.01 | 0.947 |
| Root tips | Alkaloid status | 223 | -0.12 | 0.092 | -0.08 | 0.288 |
| Median number of roots | Grain yield | 223 | -0.18 | 0.010 | -0.11 | 0.140 |
| Median number of roots | 100-seed weight | 224 | -0.41 | <0.001 | 0.03 | 0.747 |
| Median number of roots | Alkaloid status | 224 | -0.47 | <0.001 | -0.04 | 0.633 |
| Maximum number of roots | Grain yield | 223 | -0.20 | 0.005 | -0.18 | 0.014 |
| Maximum number of roots | 100-seed weight | 224 | -0.13 | 0.076 | -0.03 | 0.731 |
| Maximum number of roots | Alkaloid status | 224 | -0.17 | 0.016 | -0.10 | 0.191 |
| Network area | Grain yield | 223 | -0.08 | 0.282 | -0.09 | 0.268 |
| Network area | 100-seed weight | 224 | 0.09 | 0.235 | 0.08 | 0.283 |
| Network area | Alkaloid status | 224 | -0.01 | 0.909 | -0.09 | 0.249 |
| Convex area | Grain yield | 223 | -0.06 | 0.457 | -0.01 | 0.893 |
| Convex area | 100-seed weight | 224 | -0.21 | 0.003 | -0.02 | 0.843 |
| Convex area | Alkaloid status | 224 | -0.21 | 0.003 | 0.01 | 0.882 |
| Surface area | Grain yield | 223 | -0.02 | 0.785 | -0.07 | 0.385 |
| Surface area | 100-seed weight | 224 | 0.29 | <0.001 | 0.12 | 0.133 |
| Surface area | Alkaloid status | 224 | 0.19 | 0.007 | -0.09 | 0.230 |
| Volume | Grain yield | 223 | 0.01 | 0.909 | -0.05 | 0.545 |
| Volume | 100-seed weight | 224 | 0.36 | <0.001 | 0.16 | 0.030 |
| Volume | Alkaloid status | 224 | 0.25 | <0.001 | -0.09 | 0.250 |
| Perimeter | Grain yield | 222 | -0.12 | 0.086 | -0.08 | 0.340 |
| Perimeter | 100-seed weight | 223 | -0.25 | <0.001 | 0.04 | 0.677 |
| Perimeter | Alkaloid status | 223 | -0.33 | <0.001 | -0.07 | 0.367 |
| Depth | Grain yield | 223 | 0.04 | 0.566 | 0.04 | 0.601 |
| Depth | 100-seed weight | 224 | 0.01 | 0.908 | -0.00 | 0.987 |
| Depth | Alkaloid status | 224 | -0.02 | 0.803 | -0.06 | 0.482 |
| Width | Grain yield | 223 | -0.12 | 0.109 | -0.07 | 0.395 |
| Width | 100-seed weight | 224 | -0.25 | <0.001 | 0.00 | 0.970 |
| Width | Alkaloid status | 224 | -0.29 | <0.001 | -0.05 | 0.558 |
| Solidity | Grain yield | 223 | 0.05 | 0.497 | -0.02 | 0.843 |
| Solidity | 100-seed weight | 224 | 0.37 | <0.001 | 0.09 | 0.250 |
| Solidity | Alkaloid status | 224 | 0.31 | <0.001 | -0.08 | 0.334 |
| Lower root area | Grain yield | 223 | -0.07 | 0.324 | -0.07 | 0.362 |
| Lower root area | 100-seed weight | 224 | 0.05 | 0.517 | 0.08 | 0.319 |
| Lower root area | Alkaloid status | 224 | -0.05 | 0.491 | -0.10 | 0.201 |
| Average diameter | Grain yield | 223 | 0.18 | 0.013 | 0.10 | 0.193 |
| Average diameter | 100-seed weight | 224 | 0.52 | <0.001 | 0.10 | 0.177 |
| Average diameter | Alkaloid status | 224 | 0.50 | <0.001 | -0.01 | 0.935 |
| Maximum diameter | Grain yield | 223 | 0.03 | 0.691 | -0.02 | 0.786 |
| Maximum diameter | 100-seed weight | 224 | 0.39 | <0.001 | 0.22 | 0.002 |
| Maximum diameter | Alkaloid status | 224 | 0.26 | <0.001 | -0.03 | 0.709 |
| Average orientation | Grain yield | 223 | -0.21 | 0.003 | -0.18 | 0.015 |
| Average orientation | 100-seed weight | 224 | -0.26 | <0.001 | -0.11 | 0.155 |
| Average orientation | Alkaloid status | 224 | -0.22 | 0.002 | -0.03 | 0.744 |
| Medium angle frequency | Grain yield | 222 | -0.20 | 0.006 | -0.18 | 0.012 |
| Medium angle frequency | 100-seed weight | 223 | -0.13 | 0.076 | -0.07 | 0.367 |
| Medium angle frequency | Alkaloid status | 223 | -0.09 | 0.229 | 0.00 | 0.960 |
| Steep angle frequency | Grain yield | 223 | -0.18 | 0.012 | -0.14 | 0.052 |
| Steep angle frequency | 100-seed weight | 224 | -0.26 | <0.001 | -0.10 | 0.186 |
| Steep angle frequency | Alkaloid status | 224 | -0.23 | <0.001 | -0.04 | 0.629 |
| Number of holes | Grain yield | 223 | -0.17 | 0.014 | -0.16 | 0.033 |
| Number of holes | 100-seed weight | 224 | -0.09 | 0.234 | 0.01 | 0.891 |
| Number of holes | Alkaloid status | 224 | -0.15 | 0.033 | -0.10 | 0.209 |
| Average hole size | Grain yield | 222 | -0.08 | 0.301 | 0.03 | 0.694 |
| Average hole size | 100-seed weight | 223 | -0.50 | <0.001 | -0.01 | 0.955 |
| Average hole size | Alkaloid status | 223 | -0.52 | <0.001 | 0.07 | 0.419 |
| Branching intensity | Grain yield | 223 | -0.17 | 0.017 | -0.22 | 0.002 |
| Branching intensity | 100-seed weight | 224 | 0.15 | 0.041 | -0.12 | 0.116 |
| Branching intensity | Alkaloid status | 224 | 0.22 | 0.001 | -0.01 | 0.870 |
| Length:volume ratio | Grain yield | 223 | -0.18 | 0.013 | -0.09 | 0.224 |
| Length:volume ratio | 100-seed weight | 224 | -0.57 | <0.001 | -0.12 | 0.117 |
| Length:volume ratio | Alkaloid status | 224 | -0.54 | <0.001 | 0.05 | 0.577 |
| Lower allocation ratio | Grain yield | 223 | -0.05 | 0.514 | -0.01 | 0.870 |
| Lower allocation ratio | 100-seed weight | 224 | -0.17 | 0.017 | 0.00 | 0.982 |
| Lower allocation ratio | Alkaloid status | 224 | -0.19 | 0.006 | -0.02 | 0.777 |
| Gap index | Grain yield | 222 | -0.15 | 0.037 | -0.05 | 0.573 |
| Gap index | 100-seed weight | 223 | -0.60 | <0.001 | -0.03 | 0.692 |
| Gap index | Alkaloid status | 223 | -0.64 | <0.001 | 0.00 | 0.965 |
| Fine-root length fraction | Grain yield | 223 | -0.15 | 0.032 | -0.07 | 0.416 |
| Fine-root length fraction | 100-seed weight | 224 | -0.53 | <0.001 | -0.07 | 0.407 |
| Fine-root length fraction | Alkaloid status | 224 | -0.53 | <0.001 | 0.01 | 0.903 |
| Coarse-root length fraction | Grain yield | 223 | 0.15 | 0.037 | 0.05 | 0.519 |
| Coarse-root length fraction | 100-seed weight | 224 | 0.57 | <0.001 | 0.05 | 0.520 |
| Coarse-root length fraction | Alkaloid status | 224 | 0.56 | <0.001 | -0.05 | 0.570 |
| Circularity | Grain yield | 223 | 0.19 | 0.006 | 0.12 | 0.113 |
| Circularity | 100-seed weight | 224 | 0.46 | <0.001 | -0.02 | 0.821 |
| Circularity | Alkaloid status | 224 | 0.50 | <0.001 | 0.01 | 0.891 |
| Diameter diversity | Grain yield | 223 | 0.12 | 0.096 | 0.05 | 0.585 |
| Diameter diversity | 100-seed weight | 224 | 0.38 | <0.001 | -0.01 | 0.876 |
| Diameter diversity | Alkaloid status | 224 | 0.38 | <0.001 | -0.07 | 0.386 |

**(b) Grain yield per SD of root trait**

| Root trait | n | kg/ha per SD (pooled) | kg/ha per SD (within plant type) | Detectable \|r\| (80% power) |
| --- | --- | --- | --- | --- |
| Total root length | 223 | -50 ± 25 | -41 ± 25 | 0.19 |
| Branching intensity | 223 | -62 ± 24 | -85 ± 25 | 0.19 |
| Shallow angle frequency | 223 | 84 ± 24 | 75 ± 25 | 0.19 |
| Length:volume ratio | 223 | -65 ± 24 | -46 ± 32 | 0.19 |
| Gap index | 222 | -55 ± 25 | -25 ± 37 | 0.19 |
| Lower allocation ratio | 223 | -18 ± 25 | -5 ± 25 | 0.19 |
| Fine-root length fraction | 223 | -56 ± 25 | -31 ± 32 | 0.19 |
| Width:depth ratio | 222 | -30 ± 25 | -20 ± 25 | 0.19 |
| Median diameter | 223 | 38 ± 25 | -1 ± 32 | 0.19 |
| Root tips | 222 | -76 ± 24 | -71 ± 24 | 0.19 |
| Median number of roots | 223 | -67 ± 24 | -49 ± 29 | 0.19 |
| Maximum number of roots | 223 | -73 ± 24 | -66 ± 24 | 0.19 |
| Network area | 223 | -29 ± 25 | -32 ± 24 | 0.19 |
| Convex area | 223 | -20 ± 25 | -4 ± 26 | 0.19 |
| Surface area | 223 | -8 ± 25 | -26 ± 25 | 0.19 |
| Volume | 223 | 3 ± 25 | -19 ± 26 | 0.19 |
| Perimeter | 222 | -46 ± 25 | -29 ± 26 | 0.19 |
| Depth | 223 | 16 ± 25 | 16 ± 25 | 0.19 |
| Width | 223 | -43 ± 25 | -26 ± 26 | 0.19 |
| Solidity | 223 | 19 ± 25 | -7 ± 27 | 0.19 |
| Lower root area | 223 | -27 ± 25 | -27 ± 24 | 0.19 |
| Circularity | 223 | 71 ± 24 | 54 ± 30 | 0.19 |
| Average diameter | 223 | 65 ± 24 | 46 ± 30 | 0.19 |
| Maximum diameter | 223 | 11 ± 25 | -9 ± 26 | 0.19 |
| Coarse-root length fraction | 223 | 55 ± 25 | 27 ± 33 | 0.19 |
| Diameter diversity | 223 | 44 ± 25 | 19 ± 28 | 0.19 |
| Average orientation | 223 | -78 ± 24 | -67 ± 25 | 0.19 |
| Medium angle frequency | 222 | -72 ± 24 | -67 ± 24 | 0.19 |
| Steep angle frequency | 223 | -66 ± 24 | -54 ± 25 | 0.19 |
| Number of holes | 223 | -64 ± 24 | -58 ± 24 | 0.19 |
| Average hole size | 222 | -28 ± 25 | 16 ± 32 | 0.19 |

**Table S6.** Genetic correlations (rG) of root traits with grain yield and 100-seed weight per season and across seasons, estimated by the variance-of-sum method, with SE and delta-method 95% CI (a); n.e., not estimable. Bootstrap intervals (accessions resampled within season) for shallow angle frequency (b).

**(a) Genetic correlations**

| Root trait | With | Season | rG | SE | 95% CI |
| --- | --- | --- | --- | --- | --- |
| Total root length | Grain yield | 2023 | -0.68 | 0.33 | -0.97, 0.37 |
| Branching intensity | Grain yield | 2023 | -0.24 | 0.25 | -0.64, 0.27 |
| Shallow angle frequency | Grain yield | 2023 | 0.57 | 0.50 | -0.66, 0.97 |
| Length:volume ratio | Grain yield | 2023 | -0.41 | 0.28 | -0.80, 0.22 |
| Gap index | Grain yield | 2023 | -0.24 | 0.38 | -0.78, 0.50 |
| Lower allocation ratio | Grain yield | 2023 | -0.47 | 0.49 | -0.94, 0.62 |
| Fine-root length fraction | Grain yield | 2023 | -0.35 | 0.27 | -0.74, 0.23 |
| Width:depth ratio | Grain yield | 2023 | -0.20 | 0.38 | -0.76, 0.52 |
| Median diameter | Grain yield | 2023 | -0.12 | 0.21 | -0.49, 0.28 |
| Root tips | Grain yield | 2023 | -0.64 | 0.27 | -0.93, 0.15 |
| Median number of roots | Grain yield | 2023 | -0.52 | 0.35 | -0.91, 0.36 |
| Maximum number of roots | Grain yield | 2023 | -0.82 | 0.36 | -1.00, 0.77 |
| Network area | Grain yield | 2023 | -0.47 | 0.29 | -0.84, 0.21 |
| Convex area | Grain yield | 2023 | -1.10 | 0.76 | -1.00, 1.00 |
| Surface area | Grain yield | 2023 | -0.47 | 0.30 | -0.85, 0.24 |
| Volume | Grain yield | 2023 | -0.20 | 0.32 | -0.70, 0.43 |
| Perimeter | Grain yield | 2023 | -0.56 | 0.31 | -0.91, 0.25 |
| Depth | Grain yield | 2023 | -0.04 | 0.85 | -0.94, 0.93 |
| Width | Grain yield | 2023 | -0.17 | 0.27 | -0.62, 0.36 |
| Solidity | Grain yield | 2023 | -0.45 | 0.35 | -0.87, 0.36 |
| Lower root area | Grain yield | 2023 | -0.34 | 0.25 | -0.72, 0.19 |
| Circularity | Grain yield | 2023 | 0.46 | 0.36 | -0.38, 0.88 |
| Average diameter | Grain yield | 2023 | 0.11 | 0.30 | -0.44, 0.61 |
| Maximum diameter | Grain yield | 2023 | -0.25 | 0.30 | -0.71, 0.36 |
| Coarse-root length fraction | Grain yield | 2023 | 0.08 | 0.22 | -0.33, 0.47 |
| Diameter diversity | Grain yield | 2023 | 0.11 | 0.24 | -0.35, 0.54 |
| Average orientation | Grain yield | 2023 | -0.74 | 0.61 | -1.00, 0.93 |
| Medium angle frequency | Grain yield | 2023 | -0.52 | 0.34 | -0.90, 0.32 |
| Steep angle frequency | Grain yield | 2023 | n.e. |  |  |
| Number of holes | Grain yield | 2023 | -1.24 | 0.53 | -1.00, 1.00 |
| Average hole size | Grain yield | 2023 | 0.18 | 0.29 | -0.38, 0.65 |
| Total root length | 100-seed weight | 2023 | 0.19 | 0.37 | -0.51, 0.73 |
| Branching intensity | 100-seed weight | 2023 | -0.24 | 0.26 | -0.65, 0.29 |
| Shallow angle frequency | 100-seed weight | 2023 | 0.32 | 0.42 | -0.53, 0.84 |
| Length:volume ratio | 100-seed weight | 2023 | -0.18 | 0.26 | -0.61, 0.34 |
| Gap index | 100-seed weight | 2023 | 0.04 | 0.38 | -0.60, 0.66 |
| Lower allocation ratio | 100-seed weight | 2023 | -0.27 | 0.45 | -0.84, 0.59 |
| Fine-root length fraction | 100-seed weight | 2023 | -0.19 | 0.27 | -0.63, 0.34 |
| Width:depth ratio | 100-seed weight | 2023 | 0.34 | 0.41 | -0.50, 0.85 |
| Median diameter | 100-seed weight | 2023 | -0.25 | 0.24 | -0.64, 0.24 |
| Root tips | 100-seed weight | 2023 | 0.00 | 0.28 | -0.50, 0.51 |
| Median number of roots | 100-seed weight | 2023 | 0.17 | 0.62 | -0.79, 0.89 |
| Maximum number of roots | 100-seed weight | 2023 | 0.17 | 0.41 | -0.58, 0.76 |
| Network area | 100-seed weight | 2023 | 0.02 | 0.33 | -0.55, 0.58 |
| Convex area | 100-seed weight | 2023 | -0.30 | 0.78 | -0.96, 0.88 |
| Surface area | 100-seed weight | 2023 | 0.08 | 0.33 | -0.52, 0.62 |
| Volume | 100-seed weight | 2023 | -0.02 | 0.34 | -0.59, 0.57 |
| Perimeter | 100-seed weight | 2023 | 0.19 | 0.34 | -0.47, 0.71 |
| Depth | 100-seed weight | 2023 | -0.66 | 0.84 | -1.00, 0.97 |
| Width | 100-seed weight | 2023 | 0.15 | 0.28 | -0.40, 0.62 |
| Solidity | 100-seed weight | 2023 | -0.21 | 0.40 | -0.78, 0.55 |
| Lower root area | 100-seed weight | 2023 | 0.00 | 0.29 | -0.51, 0.51 |
| Circularity | 100-seed weight | 2023 | -0.39 | 0.34 | -0.84, 0.36 |
| Average diameter | 100-seed weight | 2023 | -0.16 | 0.33 | -0.67, 0.46 |
| Maximum diameter | 100-seed weight | 2023 | 0.12 | 0.34 | -0.51, 0.67 |
| Coarse-root length fraction | 100-seed weight | 2023 | -0.20 | 0.24 | -0.60, 0.29 |
| Diameter diversity | 100-seed weight | 2023 | -0.24 | 0.25 | -0.64, 0.26 |
| Average orientation | 100-seed weight | 2023 | -0.61 | 0.56 | -0.98, 0.77 |
| Medium angle frequency | 100-seed weight | 2023 | -0.17 | 0.35 | -0.71, 0.49 |
| Steep angle frequency | 100-seed weight | 2023 | n.e. |  |  |
| Number of holes | 100-seed weight | 2023 | 0.38 | 0.76 | -0.87, 0.97 |
| Average hole size | 100-seed weight | 2023 | -0.20 | 0.25 | -0.62, 0.31 |
| Total root length | Grain yield | 2024 | -0.18 | 0.36 | -0.72, 0.50 |
| Branching intensity | Grain yield | 2024 | -0.28 | 0.36 | -0.78, 0.44 |
| Shallow angle frequency | Grain yield | 2024 | 0.60 | 0.85 | -0.96, 1.00 |
| Length:volume ratio | Grain yield | 2024 | -0.33 | 0.44 | -0.87, 0.56 |
| Gap index | Grain yield | 2024 | n.e. |  |  |
| Lower allocation ratio | Grain yield | 2024 | 0.24 | 0.42 | -0.56, 0.81 |
| Fine-root length fraction | Grain yield | 2024 | -0.16 | 0.40 | -0.74, 0.57 |
| Width:depth ratio | Grain yield | 2024 | -2.47 | 5.42 | -1.00, 1.00 |
| Median diameter | Grain yield | 2024 | 0.31 | 0.52 | -0.67, 0.89 |
| Root tips | Grain yield | 2024 | -0.26 | 0.45 | -0.83, 0.59 |
| Median number of roots | Grain yield | 2024 | -0.66 | 0.79 | -1.00, 0.96 |
| Maximum number of roots | Grain yield | 2024 | -0.67 | 0.59 | -0.99, 0.87 |
| Network area | Grain yield | 2024 | -0.20 | 0.35 | -0.73, 0.48 |
| Convex area | Grain yield | 2024 | -0.13 | 0.35 | -0.68, 0.52 |
| Surface area | Grain yield | 2024 | -0.16 | 0.36 | -0.71, 0.50 |
| Volume | Grain yield | 2024 | -0.16 | 0.38 | -0.73, 0.54 |
| Perimeter | Grain yield | 2024 | -0.19 | 0.38 | -0.74, 0.52 |
| Depth | Grain yield | 2024 | 0.37 | 0.51 | -0.65, 0.91 |
| Width | Grain yield | 2024 | -0.21 | 0.45 | -0.81, 0.61 |
| Solidity | Grain yield | 2024 | 0.24 | 0.46 | -0.61, 0.83 |
| Lower root area | Grain yield | 2024 | 0.02 | 0.34 | -0.57, 0.59 |
| Circularity | Grain yield | 2024 | 0.19 | 0.33 | -0.45, 0.70 |
| Average diameter | Grain yield | 2024 | 0.14 | 0.44 | -0.62, 0.77 |
| Maximum diameter | Grain yield | 2024 | 0.07 | 0.35 | -0.56, 0.65 |
| Coarse-root length fraction | Grain yield | 2024 | 0.20 | 0.41 | -0.56, 0.78 |
| Diameter diversity | Grain yield | 2024 | 0.63 | 0.42 | -0.56, 0.97 |
| Average orientation | Grain yield | 2024 | -0.93 | 0.65 | -1.00, 1.00 |
| Medium angle frequency | Grain yield | 2024 | -0.72 | 0.45 | -0.99, 0.73 |
| Steep angle frequency | Grain yield | 2024 | -0.46 | 0.62 | -0.97, 0.77 |
| Number of holes | Grain yield | 2024 | -0.24 | 0.33 | -0.73, 0.42 |
| Average hole size | Grain yield | 2024 | -0.25 | 1.15 | -0.99, 0.97 |
| Total root length | 100-seed weight | 2024 | 0.36 | 0.36 | -0.41, 0.83 |
| Branching intensity | 100-seed weight | 2024 | -0.06 | 0.39 | -0.68, 0.61 |
| Shallow angle frequency | 100-seed weight | 2024 | 1.61 | 1.12 | -1.00, 1.00 |
| Length:volume ratio | 100-seed weight | 2024 | -0.66 | 0.37 | -0.97, 0.45 |
| Gap index | 100-seed weight | 2024 | n.e. |  |  |
| Lower allocation ratio | 100-seed weight | 2024 | 0.11 | 0.46 | -0.66, 0.77 |
| Fine-root length fraction | 100-seed weight | 2024 | -0.17 | 0.39 | -0.75, 0.55 |
| Width:depth ratio | 100-seed weight | 2024 | 0.52 | 1.42 | -1.00, 1.00 |
| Median diameter | 100-seed weight | 2024 | 0.62 | 0.61 | -0.84, 0.99 |
| Root tips | 100-seed weight | 2024 | 0.47 | 0.45 | -0.54, 0.93 |
| Median number of roots | 100-seed weight | 2024 | 0.66 | 0.77 | -0.95, 1.00 |
| Maximum number of roots | 100-seed weight | 2024 | 0.12 | 0.57 | -0.77, 0.85 |
| Network area | 100-seed weight | 2024 | 0.45 | 0.36 | -0.39, 0.88 |
| Convex area | 100-seed weight | 2024 | 0.24 | 0.32 | -0.39, 0.72 |
| Surface area | 100-seed weight | 2024 | 0.48 | 0.37 | -0.40, 0.90 |
| Volume | 100-seed weight | 2024 | 0.63 | 0.40 | -0.50, 0.97 |
| Perimeter | 100-seed weight | 2024 | 0.39 | 0.36 | -0.39, 0.85 |
| Depth | 100-seed weight | 2024 | 0.50 | 0.50 | -0.63, 0.95 |
| Width | 100-seed weight | 2024 | 0.39 | 0.40 | -0.48, 0.87 |
| Solidity | 100-seed weight | 2024 | 0.20 | 0.48 | -0.65, 0.83 |
| Lower root area | 100-seed weight | 2024 | 0.49 | 0.36 | -0.37, 0.90 |
| Circularity | 100-seed weight | 2024 | 0.03 | 0.35 | -0.57, 0.61 |
| Average diameter | 100-seed weight | 2024 | 0.63 | 0.44 | -0.59, 0.97 |
| Maximum diameter | 100-seed weight | 2024 | 0.74 | 0.37 | -0.57, 0.99 |
| Coarse-root length fraction | 100-seed weight | 2024 | 0.42 | 0.42 | -0.50, 0.89 |
| Diameter diversity | 100-seed weight | 2024 | 0.50 | 0.40 | -0.46, 0.92 |
| Average orientation | 100-seed weight | 2024 | -1.05 | 0.78 | -1.00, 1.00 |
| Medium angle frequency | 100-seed weight | 2024 | -0.14 | 0.54 | -0.84, 0.74 |
| Steep angle frequency | 100-seed weight | 2024 | -0.70 | 0.67 | -1.00, 0.94 |
| Number of holes | 100-seed weight | 2024 | 0.13 | 0.35 | -0.52, 0.68 |
| Average hole size | 100-seed weight | 2024 | 0.61 | 0.78 | -0.94, 1.00 |
| Total root length | Grain yield | combined | -0.64 | 0.66 | -0.99, 0.89 |
| Branching intensity | Grain yield | combined | n.e. |  |  |
| Shallow angle frequency | Grain yield | combined | 0.59 | 0.62 | -0.84, 0.99 |
| Length:volume ratio | Grain yield | combined | n.e. |  |  |
| Gap index | Grain yield | combined | n.e. |  |  |
| Lower allocation ratio | Grain yield | combined | n.e. |  |  |
| Fine-root length fraction | Grain yield | combined | 0.29 | 0.85 | -0.91, 0.97 |
| Width:depth ratio | Grain yield | combined | 0.14 | 0.85 | -0.91, 0.95 |
| Median diameter | Grain yield | combined | -0.53 | 1.36 | -1.00, 1.00 |
| Root tips | Grain yield | combined | -0.99 | 0.55 | -1.00, 1.00 |
| Median number of roots | Grain yield | combined | -0.45 | 0.85 | -0.99, 0.92 |
| Maximum number of roots | Grain yield | combined | -0.62 | 0.51 | -0.98, 0.72 |
| Network area | Grain yield | combined | -0.85 | 0.83 | -1.00, 1.00 |
| Convex area | Grain yield | combined | -0.21 | 0.87 | -0.96, 0.92 |
| Surface area | Grain yield | combined | -0.78 | 0.89 | -1.00, 1.00 |
| Volume | Grain yield | combined | -0.70 | 1.13 | -1.00, 1.00 |
| Perimeter | Grain yield | combined | -0.65 | 0.88 | -1.00, 0.98 |
| Depth | Grain yield | combined | -1.30 |  |  |
| Width | Grain yield | combined | -0.46 | 0.72 | -0.98, 0.86 |
| Solidity | Grain yield | combined | 0.59 | 1.13 | -0.99, 1.00 |
| Lower root area | Grain yield | combined | -1.13 | 1.23 | -1.00, 1.00 |
| Circularity | Grain yield | combined | 1.12 | 1.32 | -1.00, 1.00 |
| Average diameter | Grain yield | combined | n.e. |  |  |
| Maximum diameter | Grain yield | combined | -0.21 | 0.91 | -0.97, 0.93 |
| Coarse-root length fraction | Grain yield | combined | n.e. |  |  |
| Diameter diversity | Grain yield | combined | n.e. |  |  |
| Average orientation | Grain yield | combined | -0.29 | 0.48 | -0.87, 0.63 |
| Medium angle frequency | Grain yield | combined | -0.82 | 1.83 | -1.00, 1.00 |
| Steep angle frequency | Grain yield | combined | -0.28 | 0.52 | -0.88, 0.67 |
| Number of holes | Grain yield | combined | -0.35 | 0.52 | -0.91, 0.66 |
| Average hole size | Grain yield | combined | n.e. |  |  |
| Total root length | 100-seed weight | combined | 0.25 | 0.40 | -0.53, 0.80 |
| Branching intensity | 100-seed weight | combined | n.e. |  |  |
| Shallow angle frequency | 100-seed weight | combined | 0.34 | 0.34 | -0.38, 0.80 |
| Length:volume ratio | 100-seed weight | combined | n.e. |  |  |
| Gap index | 100-seed weight | combined | n.e. |  |  |
| Lower allocation ratio | 100-seed weight | combined | n.e. |  |  |
| Fine-root length fraction | 100-seed weight | combined | 0.14 | 0.82 | -0.90, 0.94 |
| Width:depth ratio | 100-seed weight | combined | -0.14 | 0.54 | -0.84, 0.73 |
| Median diameter | 100-seed weight | combined | -0.39 | 0.94 | -0.99, 0.94 |
| Root tips | 100-seed weight | combined | 0.13 | 0.35 | -0.51, 0.67 |
| Median number of roots | 100-seed weight | combined | 0.20 | 0.53 | -0.70, 0.86 |
| Maximum number of roots | 100-seed weight | combined | 0.19 | 0.36 | -0.49, 0.73 |
| Network area | 100-seed weight | combined | 0.39 | 0.63 | -0.78, 0.95 |
| Convex area | 100-seed weight | combined | 0.30 | 0.53 | -0.68, 0.89 |
| Surface area | 100-seed weight | combined | 0.60 | 0.73 | -0.91, 0.99 |
| Volume | 100-seed weight | combined | 1.01 | 1.01 | -1.00, 1.00 |
| Perimeter | 100-seed weight | combined | 0.23 | 0.46 | -0.61, 0.82 |
| Depth | 100-seed weight | combined | 0.05 | 0.54 | -0.77, 0.81 |
| Width | 100-seed weight | combined | -0.05 | 0.46 | -0.74, 0.69 |
| Solidity | 100-seed weight | combined | 0.26 | 0.57 | -0.73, 0.90 |
| Lower root area | 100-seed weight | combined | 0.64 | 1.06 | -0.99, 1.00 |
| Circularity | 100-seed weight | combined | -0.66 | 0.60 | -0.99, 0.87 |
| Average diameter | 100-seed weight | combined | n.e. |  |  |
| Maximum diameter | 100-seed weight | combined | 1.58 | 1.38 | -1.00, 1.00 |
| Coarse-root length fraction | 100-seed weight | combined | n.e. |  |  |
| Diameter diversity | 100-seed weight | combined | n.e. |  |  |
| Average orientation | 100-seed weight | combined | -0.40 | 0.27 | -0.78, 0.20 |
| Medium angle frequency | 100-seed weight | combined | -1.59 | 1.93 | -1.00, 1.00 |
| Steep angle frequency | 100-seed weight | combined | -0.34 | 0.30 | -0.77, 0.31 |
| Number of holes | 100-seed weight | combined | 0.33 | 0.36 | -0.43, 0.82 |
| Average hole size | 100-seed weight | combined | n.e. |  |  |

**(b) Bootstrap intervals**

| Root trait | With | Season | Successful resamples | Median rG | 2.5% | 97.5% |
| --- | --- | --- | --- | --- | --- | --- |
| Shallow angle frequency | Grain yield | 2,023 | 172 | 0.38 | -0.23 | 1.29 |
| Shallow angle frequency | Grain yield | 2,024 | 148 | 0.69 | 0.16 | 2.66 |
| Shallow angle frequency | 100-seed weight | 2,023 | 156 | 0.37 | -0.12 | 1.16 |
| Shallow angle frequency | 100-seed weight | 2,024 | 134 | 0.71 | 0.20 | 2.67 |

**Table S7.** Alkaloid status: percentage of bitter plots by plant type and season (a); latent-scale heritability within indeterminate accessions (b); Spearman correlations between the proportion of bitter plots per accession and root trait BLUEs within indeterminate accessions (c).

**(a) Bitter plots by plant type**

| Plant type | Bitter plots 2023 (%) | Bitter plots 2024 (%) |
| --- | --- | --- |
| Determinate | 1.7 | 0.8 |
| Indeterminate | 75.4 | 84.1 |

**(b) Latent-scale heritability, indeterminate accessions**

| Data | Plots | Accessions | σ²G (latent) | H² (latent) |
| --- | --- | --- | --- | --- |
| 2023 | 280 | 141 | 1.06 | 0.24 |
| 2024 | 277 | 139 | 0.63 | 0.16 |
| combined | 557 | 149 | 0.97 | 0.23 |

**(c) Correlation with root traits**

| Root trait | n | ρ | P | q |
| --- | --- | --- | --- | --- |
| Total root length | 144 | 0.05 | 0.556 | 0.805 |
| Branching intensity | 144 | -0.13 | 0.108 | 0.523 |
| Shallow angle frequency | 144 | 0.10 | 0.257 | 0.582 |
| Length:volume ratio | 144 | -0.15 | 0.069 | 0.523 |
| Gap index | 144 | 0.04 | 0.605 | 0.805 |
| Lower allocation ratio | 144 | -0.04 | 0.634 | 0.805 |
| Fine-root length fraction | 144 | -0.09 | 0.261 | 0.582 |
| Width:depth ratio | 144 | 0.16 | 0.061 | 0.523 |
| Median diameter | 144 | -0.03 | 0.764 | 0.817 |
| Root tips | 144 | 0.01 | 0.908 | 0.926 |
| Median number of roots | 144 | 0.11 | 0.197 | 0.582 |
| Maximum number of roots | 144 | -0.04 | 0.675 | 0.805 |
| Network area | 144 | 0.11 | 0.185 | 0.582 |
| Convex area | 144 | 0.15 | 0.079 | 0.523 |
| Surface area | 144 | 0.10 | 0.235 | 0.582 |
| Volume | 144 | 0.13 | 0.118 | 0.523 |
| Perimeter | 144 | 0.06 | 0.485 | 0.792 |
| Depth | 144 | 0.03 | 0.739 | 0.817 |
| Width | 144 | 0.13 | 0.118 | 0.523 |
| Solidity | 144 | 0.04 | 0.622 | 0.805 |
| Lower root area | 144 | 0.09 | 0.300 | 0.582 |
| Circularity | 144 | -0.04 | 0.606 | 0.805 |
| Average diameter | 144 | 0.07 | 0.405 | 0.739 |
| Maximum diameter | 144 | 0.17 | 0.038 | 0.523 |
| Coarse-root length fraction | 144 | 0.04 | 0.670 | 0.805 |
| Diameter diversity | 144 | 0.03 | 0.712 | 0.817 |
| Average orientation | 144 | -0.09 | 0.273 | 0.582 |
| Medium angle frequency | 143 | -0.07 | 0.433 | 0.746 |
| Steep angle frequency | 144 | -0.09 | 0.289 | 0.582 |
| Number of holes | 144 | 0.01 | 0.926 | 0.926 |
| Average hole size | 144 | 0.09 | 0.296 | 0.582 |

**Table S8.** SNP-based heritability (h²SNP ± SE) of all traits from accession BLUEs, with plant type fixed (model A) or not fitted (model B), for combined and single-season BLUEs, with likelihood-ratio test P (primary test) and one-sided Wald P.

| Trait | Data | Model | n | h²SNP ± SE | LRT P | Wald P |
| --- | --- | --- | --- | --- | --- | --- |
| Grain yield | 2023 | A | 168 | 0.28 ± 0.18 | 0.069 | 0.063 |
| Grain yield | 2023 | B | 168 | 0.22 ± 0.18 | 0.173 | 0.108 |
| Grain yield | 2024 | A | 180 | 0.36 ± 0.17 | 0.021 | 0.018 |
| Grain yield | 2024 | B | 180 | 0.33 ± 0.17 | 0.029 | 0.025 |
| Grain yield | combined | A | 150 | 0.46 ± 0.18 | 0.002 | 0.005 |
| Grain yield | combined | B | 150 | 0.46 ± 0.18 | 0.002 | 0.005 |
| 100-seed weight | 2023 | A | 173 | 0.06 ± 0.13 | 1.000 | 0.334 |
| 100-seed weight | 2023 | B | 173 | 0.19 ± 0.11 | <0.001 | 0.048 |
| 100-seed weight | 2024 | A | 180 | 0.12 ± 0.14 | 0.244 | 0.202 |
| 100-seed weight | 2024 | B | 180 | 0.19 ± 0.12 | <0.001 | 0.058 |
| 100-seed weight | combined | A | 150 | 0.00 ± 0.00 | 1.000 | 0.500 |
| 100-seed weight | combined | B | 150 | 0.14 ± 0.11 | <0.001 | 0.093 |
| Alkaloid status | 2023 | A | 173 | 0.37 ± 0.15 | 0.001 | 0.008 |
| Alkaloid status | 2023 | B | 173 | 0.17 ± 0.11 | <0.001 | 0.056 |
| Alkaloid status | 2024 | A | 180 | 0.17 ± 0.15 | 0.032 | 0.127 |
| Alkaloid status | 2024 | B | 180 | 0.16 ± 0.09 | <0.001 | 0.042 |
| Alkaloid status | combined | A | 150 | 0.29 ± 0.16 | 0.005 | 0.039 |
| Alkaloid status | combined | B | 150 | 0.14 ± 0.09 | <0.001 | 0.060 |
| Total root length | 2023 | A | 167 | 0.00 ± 0.17 | 1.000 | 0.500 |
| Total root length | 2023 | B | 167 | 0.00 ± 0.06 | 1.000 | 0.500 |
| Total root length | 2024 | A | 180 | 0.11 ± 0.12 | 0.041 | 0.182 |
| Total root length | 2024 | B | 180 | 0.00 ± 0.00 | 1.000 | 0.500 |
| Total root length | combined | A | 150 | 0.00 ± 0.07 | 1.000 | 0.500 |
| Total root length | combined | B | 150 | 0.00 ± 0.15 | 1.000 | 0.500 |
| Branching intensity | 2023 | A | 167 | 0.02 ± 0.10 | 0.475 | 0.413 |
| Branching intensity | 2023 | B | 167 | 0.00 ± 0.00 | 1.000 | 0.500 |
| Branching intensity | 2024 | A | 180 | 0.08 ± 0.13 | 0.155 | 0.254 |
| Branching intensity | 2024 | B | 180 | 0.03 ± 0.06 | 0.277 | 0.347 |
| Branching intensity | combined | A | 150 | 0.25 ± 0.19 | 0.020 | 0.091 |
| Branching intensity | combined | B | 150 | 0.00 ± 0.00 | 1.000 | 0.500 |
| Shallow angle frequency | 2023 | A | 167 | 0.28 ± 0.17 | 0.016 | 0.054 |
| Shallow angle frequency | 2023 | B | 167 | 0.29 ± 0.17 | 0.005 | 0.046 |
| Shallow angle frequency | 2024 | A | 180 | 0.10 ± 0.14 | 0.188 | 0.236 |
| Shallow angle frequency | 2024 | B | 180 | 0.15 ± 0.14 | 0.020 | 0.145 |
| Shallow angle frequency | combined | A | 150 | 0.12 ± 0.18 | 0.119 | 0.242 |
| Shallow angle frequency | combined | B | 150 | 0.16 ± 0.17 | 0.024 | 0.178 |
| Length:volume ratio | 2023 | A | 166 | 0.00 ± 0.05 | 1.000 | 0.500 |
| Length:volume ratio | 2023 | B | 166 | 0.15 ± 0.12 | <0.001 | 0.106 |
| Length:volume ratio | 2024 | A | 180 | 0.39 ± 0.18 | 0.065 | 0.016 |
| Length:volume ratio | 2024 | B | 180 | 0.11 ± 0.12 | 0.018 | 0.178 |
| Length:volume ratio | combined | A | 150 | 0.13 ± 0.15 | 0.191 | 0.189 |
| Length:volume ratio | combined | B | 150 | 0.12 ± 0.10 | 0.004 | 0.131 |
| Gap index | 2023 | A | 166 | 0.41 ± 0.20 | 0.129 | 0.018 |
| Gap index | 2023 | B | 166 | 0.35 ± 0.17 | <0.001 | 0.022 |
| Gap index | 2024 | A | 180 | 0.21 ± 0.15 | 0.021 | 0.087 |
| Gap index | 2024 | B | 180 | 0.06 ± 0.09 | 0.096 | 0.250 |
| Gap index | combined | A | 150 | 0.20 ± 0.21 | 0.349 | 0.166 |
| Gap index | combined | B | 150 | 0.13 ± 0.11 | 0.003 | 0.130 |
| Lower allocation ratio | 2023 | A | 166 | 0.19 ± 0.20 | 0.263 | 0.171 |
| Lower allocation ratio | 2023 | B | 166 | 0.24 ± 0.17 | 0.002 | 0.078 |
| Lower allocation ratio | 2024 | A | 179 | 0.50 ± 0.18 | 0.090 | 0.002 |
| Lower allocation ratio | 2024 | B | 179 | 0.51 ± 0.18 | 0.092 | 0.002 |
| Lower allocation ratio | combined | A | 150 | 0.00 ± 0.00 | 1.000 | 0.500 |
| Lower allocation ratio | combined | B | 150 | 0.03 ± 0.08 | 0.276 | 0.349 |
| Fine-root length fraction | 2023 | A | 167 | 0.00 ± 0.00 | 1.000 | 0.500 |
| Fine-root length fraction | 2023 | B | 167 | 0.04 ± 0.08 | 0.204 | 0.307 |
| Fine-root length fraction | 2024 | A | 180 | 0.00 ± 0.00 | 1.000 | 0.500 |
| Fine-root length fraction | 2024 | B | 180 | 0.10 ± 0.10 | 0.009 | 0.165 |
| Fine-root length fraction | combined | A | 150 | 0.00 ± 0.00 | 1.000 | 0.500 |
| Fine-root length fraction | combined | B | 150 | 0.09 ± 0.10 | 0.020 | 0.180 |
| Width:depth ratio | 2023 | A | 166 | 0.00 ± 0.00 | 1.000 | 0.500 |
| Width:depth ratio | 2023 | B | 166 | 0.02 ± 0.06 | 0.278 | 0.352 |
| Width:depth ratio | 2024 | A | 180 | 0.42 ± 0.16 | 0.009 | 0.005 |
| Width:depth ratio | 2024 | B | 180 | 0.44 ± 0.16 | 0.009 | 0.003 |
| Width:depth ratio | combined | A | 150 | 0.25 ± 0.20 | 0.153 | 0.101 |
| Width:depth ratio | combined | B | 150 | 0.30 ± 0.20 | 0.145 | 0.062 |
| Median diameter | 2023 | A | 167 | 0.00 ± 0.00 | 1.000 | 0.500 |
| Median diameter | 2023 | B | 167 | 0.04 ± 0.07 | 0.169 | 0.297 |
| Median diameter | 2024 | A | 180 | 0.26 ± 0.16 | 0.021 | 0.050 |
| Median diameter | 2024 | B | 180 | 0.06 ± 0.09 | 0.090 | 0.245 |
| Median diameter | combined | A | 150 | 0.04 ± 0.12 | 0.409 | 0.381 |
| Median diameter | combined | B | 150 | 0.09 ± 0.10 | 0.023 | 0.184 |
| Maximum number of roots | 2023 | A | 167 | 0.00 ± 0.05 | 0.469 | 0.470 |
| Maximum number of roots | 2023 | B | 167 | 0.04 ± 0.08 | 0.208 | 0.307 |
| Maximum number of roots | 2024 | A | 180 | 0.14 ± 0.13 | 0.023 | 0.137 |
| Maximum number of roots | 2024 | B | 180 | 0.00 ± 0.07 | 1.000 | 0.500 |
| Maximum number of roots | combined | A | 150 | 0.00 ± 0.18 | 1.000 | 0.500 |
| Maximum number of roots | combined | B | 150 | 0.00 ± 0.08 | 1.000 | 0.500 |
| Root tips | 2023 | A | 167 | 0.00 ± 0.17 | 1.000 | 0.500 |
| Root tips | 2023 | B | 167 | 0.00 ± 0.06 | 1.000 | 0.500 |
| Root tips | 2024 | A | 179 | 0.04 ± 0.08 | 0.170 | 0.290 |
| Root tips | 2024 | B | 179 | 0.00 ± 0.04 | 1.000 | 0.500 |
| Root tips | combined | A | 150 | 0.00 ± 0.17 | 1.000 | 0.500 |
| Root tips | combined | B | 150 | 0.00 ± 0.06 | 1.000 | 0.500 |
| Number of holes | 2023 | A | 167 | 0.05 ± 0.09 | 0.205 | 0.308 |
| Number of holes | 2023 | B | 167 | 0.00 ± 0.05 | 1.000 | 0.500 |
| Number of holes | 2024 | A | 180 | 0.14 ± 0.13 | 0.016 | 0.138 |
| Number of holes | 2024 | B | 180 | 0.00 ± 0.00 | 1.000 | 0.500 |
| Number of holes | combined | A | 150 | 0.00 ± 0.14 | 1.000 | 0.500 |
| Number of holes | combined | B | 150 | 0.00 ± 0.18 | 1.000 | 0.500 |
| Perimeter | 2023 | A | 167 | 0.00 ± 0.16 | 1.000 | 0.500 |
| Perimeter | 2023 | B | 167 | 0.01 ± 0.05 | 0.344 | 0.388 |
| Perimeter | 2024 | A | 179 | 0.11 ± 0.12 | 0.028 | 0.171 |
| Perimeter | 2024 | B | 179 | 0.00 ± 0.09 | 1.000 | 0.500 |
| Perimeter | combined | A | 150 | 0.00 ± 0.07 | 0.473 | 0.470 |
| Perimeter | combined | B | 150 | 0.02 ± 0.08 | 0.355 | 0.385 |
| Median number of roots | 2023 | A | 167 | 0.01 ± 0.06 | 0.365 | 0.399 |
| Median number of roots | 2023 | B | 167 | 0.12 ± 0.10 | 0.003 | 0.128 |
| Median number of roots | 2024 | A | 180 | 0.04 ± 0.11 | 0.378 | 0.356 |
| Median number of roots | 2024 | B | 180 | 0.13 ± 0.12 | 0.017 | 0.144 |
| Median number of roots | combined | A | 150 | 0.00 ± 0.09 | 1.000 | 0.500 |
| Median number of roots | combined | B | 150 | 0.14 ± 0.12 | 0.004 | 0.119 |
| Solidity | 2023 | A | 166 | 0.00 ± 0.00 | 1.000 | 0.500 |
| Solidity | 2023 | B | 166 | 0.07 ± 0.09 | 0.054 | 0.227 |
| Solidity | 2024 | A | 180 | 0.00 ± 0.00 | 1.000 | 0.500 |
| Solidity | 2024 | B | 180 | 0.00 ± 0.00 | 1.000 | 0.500 |
| Solidity | combined | A | 150 | 0.00 ± 0.00 | 1.000 | 0.500 |
| Solidity | combined | B | 150 | 0.05 ± 0.09 | 0.186 | 0.298 |
| Network area | 2023 | A | 167 | 0.00 ± 0.00 | 1.000 | 0.500 |
| Network area | 2023 | B | 167 | 0.00 ± 0.04 | 1.000 | 0.500 |
| Network area | 2024 | A | 180 | 0.12 ± 0.14 | 0.067 | 0.199 |
| Network area | 2024 | B | 180 | 0.04 ± 0.10 | 0.304 | 0.345 |
| Network area | combined | A | 150 | 0.00 ± 0.06 | 1.000 | 0.500 |
| Network area | combined | B | 150 | 0.02 ± 0.07 | 0.340 | 0.374 |
| Width | 2023 | A | 167 | 0.00 ± 0.08 | 1.000 | 0.500 |
| Width | 2023 | B | 167 | 0.01 ± 0.04 | 0.439 | 0.448 |
| Width | 2024 | A | 180 | 0.39 ± 0.16 | 0.002 | 0.008 |
| Width | 2024 | B | 180 | 0.40 ± 0.16 | 0.012 | 0.008 |
| Width | combined | A | 150 | 0.50 ± 0.17 | 0.003 | 0.002 |
| Width | combined | B | 150 | 0.40 ± 0.18 | 0.041 | 0.015 |
| Convex area | 2023 | A | 167 | 0.08 ± 0.11 | 0.093 | 0.243 |
| Convex area | 2023 | B | 167 | 0.01 ± 0.05 | 0.437 | 0.437 |
| Convex area | 2024 | A | 180 | 0.10 ± 0.13 | 0.166 | 0.222 |
| Convex area | 2024 | B | 180 | 0.00 ± 0.08 | 1.000 | 0.500 |
| Convex area | combined | A | 150 | 0.21 ± 0.18 | 0.049 | 0.118 |
| Convex area | combined | B | 150 | 0.25 ± 0.18 | 0.128 | 0.084 |
| Average orientation | 2023 | A | 167 | 0.27 ± 0.18 | 0.037 | 0.069 |
| Average orientation | 2023 | B | 167 | 0.28 ± 0.17 | 0.007 | 0.057 |
| Average orientation | 2024 | A | 180 | 0.17 ± 0.17 | 0.229 | 0.161 |
| Average orientation | 2024 | B | 180 | 0.17 ± 0.16 | 0.102 | 0.154 |
| Average orientation | combined | A | 150 | 0.13 ± 0.18 | 0.145 | 0.241 |
| Average orientation | combined | B | 150 | 0.15 ± 0.17 | 0.031 | 0.181 |
| Surface area | 2023 | A | 167 | 0.00 ± 0.00 | 1.000 | 0.500 |
| Surface area | 2023 | B | 167 | 0.01 ± 0.04 | 0.340 | 0.386 |
| Surface area | 2024 | A | 180 | 0.11 ± 0.15 | 0.081 | 0.217 |
| Surface area | 2024 | B | 180 | 0.09 ± 0.14 | 0.157 | 0.267 |
| Surface area | combined | A | 150 | 0.00 ± 0.08 | 1.000 | 0.500 |
| Surface area | combined | B | 150 | 0.06 ± 0.09 | 0.087 | 0.247 |
| Circularity | 2023 | A | 167 | 0.02 ± 0.09 | 0.383 | 0.398 |
| Circularity | 2023 | B | 167 | 0.22 ± 0.16 | 0.001 | 0.088 |
| Circularity | 2024 | A | 180 | 0.11 ± 0.13 | 0.069 | 0.183 |
| Circularity | 2024 | B | 180 | 0.04 ± 0.08 | 0.212 | 0.312 |
| Circularity | combined | A | 150 | 0.15 ± 0.19 | 0.324 | 0.206 |
| Circularity | combined | B | 150 | 0.14 ± 0.15 | 0.019 | 0.164 |
| Depth | 2023 | A | 167 | 0.00 ± 0.05 | 1.000 | 0.500 |
| Depth | 2023 | B | 167 | 0.02 ± 0.06 | 0.313 | 0.369 |
| Depth | 2024 | A | 180 | 0.05 ± 0.09 | 0.150 | 0.280 |
| Depth | 2024 | B | 180 | 0.04 ± 0.07 | 0.172 | 0.296 |
| Depth | combined | A | 150 | 0.01 ± 0.06 | 0.424 | 0.436 |
| Depth | combined | B | 150 | 0.00 ± 0.05 | 0.457 | 0.462 |
| Maximum diameter | 2023 | A | 167 | 0.00 ± 0.00 | 1.000 | 0.500 |
| Maximum diameter | 2023 | B | 167 | 0.02 ± 0.05 | 0.257 | 0.345 |
| Maximum diameter | 2024 | A | 180 | 0.34 ± 0.19 | 0.028 | 0.032 |
| Maximum diameter | 2024 | B | 180 | 0.29 ± 0.18 | 0.010 | 0.060 |
| Maximum diameter | combined | A | 150 | 0.00 ± 0.14 | 1.000 | 0.500 |
| Maximum diameter | combined | B | 150 | 0.06 ± 0.09 | 0.120 | 0.266 |
| Lower root area | 2023 | A | 166 | 0.00 ± 0.00 | 1.000 | 0.500 |
| Lower root area | 2023 | B | 166 | 0.00 ± 0.00 | 1.000 | 0.500 |
| Lower root area | 2024 | A | 180 | 0.11 ± 0.16 | 0.142 | 0.238 |
| Lower root area | 2024 | B | 180 | 0.00 ± 0.04 | 1.000 | 0.500 |
| Lower root area | combined | A | 150 | 0.00 ± 0.19 | 1.000 | 0.500 |
| Lower root area | combined | B | 150 | 0.00 ± 0.19 | 1.000 | 0.500 |
| Medium angle frequency | 2023 | A | 167 | 0.18 ± 0.15 | 0.011 | 0.111 |
| Medium angle frequency | 2023 | B | 167 | 0.13 ± 0.14 | 0.038 | 0.181 |
| Medium angle frequency | 2024 | A | 179 | 0.11 ± 0.15 | 0.156 | 0.223 |
| Medium angle frequency | 2024 | B | 179 | 0.20 ± 0.16 | 0.014 | 0.105 |
| Medium angle frequency | combined | A | 150 | 0.07 ± 0.11 | 0.085 | 0.242 |
| Medium angle frequency | combined | B | 150 | 0.07 ± 0.10 | 0.063 | 0.233 |
| Steep angle frequency | 2023 | A | 167 | 0.18 ± 0.18 | 0.129 | 0.159 |
| Steep angle frequency | 2023 | B | 167 | 0.20 ± 0.16 | 0.012 | 0.112 |
| Steep angle frequency | 2024 | A | 180 | 0.13 ± 0.16 | 0.361 | 0.211 |
| Steep angle frequency | 2024 | B | 180 | 0.08 ± 0.15 | 1.000 | 0.302 |
| Steep angle frequency | combined | A | 150 | 0.16 ± 0.19 | 0.133 | 0.194 |
| Steep angle frequency | combined | B | 150 | 0.16 ± 0.17 | 0.027 | 0.163 |
| Average hole size | 2023 | A | 166 | 0.00 ± 0.00 | 1.000 | 0.500 |
| Average hole size | 2023 | B | 166 | 0.10 ± 0.10 | 0.009 | 0.162 |
| Average hole size | 2024 | A | 180 | 0.22 ± 0.18 | 0.198 | 0.111 |
| Average hole size | 2024 | B | 180 | 0.22 ± 0.16 | 0.006 | 0.088 |
| Average hole size | combined | A | 150 | 0.00 ± 0.00 | 1.000 | 0.500 |
| Average hole size | combined | B | 150 | 0.11 ± 0.12 | 0.017 | 0.167 |
| Volume | 2023 | A | 166 | 0.00 ± 0.00 | 1.000 | 0.500 |
| Volume | 2023 | B | 166 | 0.13 ± 0.09 | 0.088 | 0.080 |
| Volume | 2024 | A | 180 | 0.02 ± 0.07 | 0.362 | 0.393 |
| Volume | 2024 | B | 180 | 0.20 ± 0.15 | 1.000 | 0.096 |
| Volume | combined | A | 150 | 0.00 ± 0.15 | 1.000 | 0.500 |
| Volume | combined | B | 150 | 0.05 ± 0.08 | 0.126 | 0.248 |
| Coarse-root length fraction | 2023 | A | 167 | 0.00 ± 0.00 | 1.000 | 0.500 |
| Coarse-root length fraction | 2023 | B | 167 | 0.13 ± 0.14 | 0.010 | 0.170 |
| Coarse-root length fraction | 2024 | A | 180 | 0.14 ± 0.15 | 0.067 | 0.166 |
| Coarse-root length fraction | 2024 | B | 180 | 0.03 ± 0.06 | 0.143 | 0.278 |
| Coarse-root length fraction | combined | A | 150 | 0.00 ± 0.00 | 1.000 | 0.500 |
| Coarse-root length fraction | combined | B | 150 | 0.09 ± 0.10 | 0.012 | 0.165 |
| Average diameter | 2023 | A | 167 | 0.00 ± 0.05 | 0.491 | 0.500 |
| Average diameter | 2023 | B | 167 | 0.18 ± 0.15 | <0.001 | 0.112 |
| Average diameter | 2024 | A | 180 | 0.19 ± 0.18 | 0.219 | 0.139 |
| Average diameter | 2024 | B | 180 | 0.05 ± 0.08 | 0.126 | 0.272 |
| Average diameter | combined | A | 150 | 0.14 ± 0.17 | 0.278 | 0.204 |
| Average diameter | combined | B | 150 | 0.11 ± 0.11 | 0.009 | 0.158 |
| Diameter diversity | 2023 | A | 167 | 0.00 ± 0.00 | 1.000 | 0.500 |
| Diameter diversity | 2023 | B | 167 | 0.22 ± 0.18 | 0.004 | 0.111 |
| Diameter diversity | 2024 | A | 180 | 0.35 ± 0.21 | 0.212 | 0.043 |
| Diameter diversity | 2024 | B | 180 | 0.05 ± 0.09 | 0.193 | 0.305 |
| Diameter diversity | combined | A | 150 | 0.34 ± 0.22 | 0.134 | 0.059 |
| Diameter diversity | combined | B | 150 | 0.12 ± 0.13 | 0.019 | 0.186 |

Model A, plant type fixed; model B, plant type not fitted.

**Table S9.** Genome-wide association: number of scans and of SNPs at q ≤ 0.05 by trait, data set, covariates and model (a); lead SNPs with position, minor allele frequency, P and q, minor-allele carriers by plant type, effect direction per season and extent of the linkage-disequilibrium block (b).

**(a) Scans**

| Trait | Data | Covariates | Subset | Model | Scans | n | SNPs q ≤ 0.05 | Minimum P |
| --- | --- | --- | --- | --- | --- | --- | --- | --- |
| 100-seed weight | 2023 | PT+PC | all | BLINK | 1 | 173 | 0 | 7.0e-06 |
| 100-seed weight | 2023 | PT+PC | all | FarmCPU | 1 | 173 | 0 | 7.0e-06 |
| 100-seed weight | 2023 | PT+PC | all | MLM | 1 | 173 | 0 | 2.0e-06 |
| 100-seed weight | 2024 | PT+PC | all | BLINK | 1 | 180 | 0 | 2.0e-05 |
| 100-seed weight | 2024 | PT+PC | all | FarmCPU | 1 | 180 | 0 | 2.0e-05 |
| 100-seed weight | 2024 | PT+PC | all | MLM | 1 | 180 | 0 | 4.4e-05 |
| 100-seed weight | combined | PC | all | BLINK | 1 | 150 | 0 | 1.0e-05 |
| 100-seed weight | combined | PC | all | FarmCPU | 1 | 150 | 0 | 1.0e-05 |
| 100-seed weight | combined | PC | all | MLM | 1 | 150 | 0 | 2.0e-05 |
| 100-seed weight | combined | PT+PC | all | BLINK | 1 | 150 | 0 | 1.6e-05 |
| 100-seed weight | combined | PT+PC | all | FarmCPU | 1 | 150 | 0 | 1.6e-05 |
| 100-seed weight | combined | PT+PC | all | MLM | 1 | 150 | 0 | 1.6e-05 |
| 100-seed weight | indeterminate | PC | Indeterminate | BLINK | 1 | 115 | 0 | 2.3e-06 |
| 100-seed weight | indeterminate | PC | Indeterminate | FarmCPU | 1 | 115 | 0 | 2.3e-06 |
| 100-seed weight | indeterminate | PC | Indeterminate | MLM | 1 | 115 | 0 | 1.5e-05 |
| AESPI | combined | PT+PC | all | BLINK | 1 | 150 | 0 | 8.3e-06 |
| AESPI | combined | PT+PC | all | FarmCPU | 1 | 150 | 0 | 8.3e-06 |
| AESPI | combined | PT+PC | all | MLM | 1 | 150 | 0 | 2.0e-05 |
| AESPI | combined Determinate | PC | Determinate | BLINK | 1 | 35 | 0 | 1.0e-06 |
| AESPI | combined Determinate | PC | Determinate | FarmCPU | 1 | 35 | 0 | 1.4e-06 |
| AESPI | combined Determinate | PC | Determinate | MLM | 1 | 35 | 0 | 5.5e-04 |
| AESPI | combined Indeterminate | PC | Indeterminate | BLINK | 1 | 115 | 0 | 1.3e-05 |
| AESPI | combined Indeterminate | PC | Indeterminate | FarmCPU | 1 | 115 | 0 | 1.3e-05 |
| AESPI | combined Indeterminate | PC | Indeterminate | MLM | 1 | 115 | 0 | 4.9e-05 |
| Alkaloid status | 2023 | PT+PC | all | BLINK | 1 | 173 | 1 | 1.7e-12 |
| Alkaloid status | 2023 | PT+PC | all | FarmCPU | 1 | 173 | 2 | 6.0e-12 |
| Alkaloid status | 2023 | PT+PC | all | MLM | 1 | 173 | 0 | 2.9e-08 |
| Alkaloid status | 2024 | PT+PC | all | BLINK | 1 | 180 | 1 | 2.6e-10 |
| Alkaloid status | 2024 | PT+PC | all | FarmCPU | 1 | 180 | 0 | 2.4e-07 |
| Alkaloid status | 2024 | PT+PC | all | MLM | 1 | 180 | 0 | 3.4e-06 |
| Alkaloid status | combined | PC | all | BLINK | 1 | 150 | 0 | 4.0e-06 |
| Alkaloid status | combined | PC | all | FarmCPU | 1 | 150 | 0 | 4.0e-06 |
| Alkaloid status | combined | PC | all | MLM | 1 | 150 | 0 | 6.1e-05 |
| Alkaloid status | combined | PT+PC | all | BLINK | 1 | 150 | 1 | 4.8e-10 |
| Alkaloid status | combined | PT+PC | all | FarmCPU | 1 | 150 | 2 | 4.4e-10 |
| Alkaloid status | combined | PT+PC | all | MLM | 1 | 150 | 0 | 1.4e-06 |
| Alkaloid_prop_Ind | indeterminate | PC | Indeterminate | BLINK | 1 | 131 | 0 | 4.7e-06 |
| Alkaloid_prop_Ind | indeterminate | PC | Indeterminate | FarmCPU | 1 | 131 | 0 | 4.7e-06 |
| Alkaloid_prop_Ind | indeterminate | PC | Indeterminate | MLM | 1 | 131 | 0 | 2.9e-05 |
| Average diameter | 2023 | PT+PC | all | BLINK | 1 | 167 | 0 | 2.2e-05 |
| Average diameter | 2023 | PT+PC | all | FarmCPU | 1 | 167 | 0 | 2.2e-05 |
| Average diameter | 2023 | PT+PC | all | MLM | 1 | 167 | 0 | 6.0e-05 |
| Average diameter | 2024 | PT+PC | all | BLINK | 1 | 180 | 1 | 3.0e-11 |
| Average diameter | 2024 | PT+PC | all | FarmCPU | 1 | 180 | 0 | 9.5e-07 |
| Average diameter | 2024 | PT+PC | all | MLM | 1 | 180 | 0 | 3.4e-06 |
| Average diameter | combined | PT+PC | all | BLINK | 1 | 150 | 0 | 2.8e-06 |
| Average diameter | combined | PT+PC | all | FarmCPU | 1 | 150 | 0 | 2.8e-06 |
| Average diameter | combined | PT+PC | all | MLM | 1 | 150 | 0 | 1.3e-05 |
| Average hole size | 2023 | PT+PC | all | BLINK | 1 | 166 | 0 | 3.7e-06 |
| Average hole size | 2023 | PT+PC | all | FarmCPU | 1 | 166 | 0 | 3.7e-06 |
| Average hole size | 2023 | PT+PC | all | MLM | 1 | 166 | 0 | 1.1e-05 |
| Average hole size | 2024 | PT+PC | all | BLINK | 1 | 180 | 0 | 6.0e-06 |
| Average hole size | 2024 | PT+PC | all | FarmCPU | 1 | 180 | 0 | 6.0e-06 |
| Average hole size | 2024 | PT+PC | all | MLM | 1 | 180 | 0 | 2.2e-05 |
| Average hole size | combined | PT+PC | all | BLINK | 1 | 150 | 0 | 1.1e-05 |
| Average hole size | combined | PT+PC | all | FarmCPU | 1 | 150 | 0 | 1.1e-05 |
| Average hole size | combined | PT+PC | all | MLM | 1 | 150 | 0 | 2.3e-05 |
| Average orientation | 2023 | PT+PC | all | BLINK | 1 | 167 | 0 | 5.3e-06 |
| Average orientation | 2023 | PT+PC | all | FarmCPU | 1 | 167 | 0 | 5.3e-06 |
| Average orientation | 2023 | PT+PC | all | MLM | 1 | 167 | 0 | 2.4e-05 |
| Average orientation | 2024 | PT+PC | all | BLINK | 1 | 180 | 0 | 5.3e-06 |
| Average orientation | 2024 | PT+PC | all | FarmCPU | 1 | 180 | 0 | 5.3e-06 |
| Average orientation | 2024 | PT+PC | all | MLM | 1 | 180 | 0 | 9.7e-06 |
| Average orientation | combined | PT+PC | all | BLINK | 1 | 150 | 0 | 1.0e-06 |
| Average orientation | combined | PT+PC | all | FarmCPU | 1 | 150 | 0 | 1.0e-06 |
| Average orientation | combined | PT+PC | all | MLM | 1 | 150 | 0 | 5.7e-06 |
| Branching intensity | 2023 | PT+PC | all | BLINK | 1 | 167 | 0 | 7.9e-05 |
| Branching intensity | 2023 | PT+PC | all | FarmCPU | 1 | 167 | 0 | 7.9e-05 |
| Branching intensity | 2023 | PT+PC | all | MLM | 1 | 167 | 0 | 1.5e-04 |
| Branching intensity | 2024 | PT+PC | all | BLINK | 1 | 180 | 0 | 6.6e-06 |
| Branching intensity | 2024 | PT+PC | all | FarmCPU | 1 | 180 | 0 | 6.6e-06 |
| Branching intensity | 2024 | PT+PC | all | MLM | 1 | 180 | 0 | 1.8e-05 |
| Branching intensity | combined | PT+PC | all | BLINK | 1 | 150 | 0 | 5.9e-06 |
| Branching intensity | combined | PT+PC | all | FarmCPU | 1 | 150 | 0 | 5.9e-06 |
| Branching intensity | combined | PT+PC | all | MLM | 1 | 150 | 0 | 2.8e-05 |
| Circularity | 2023 | PT+PC | all | BLINK | 1 | 167 | 0 | 6.7e-06 |
| Circularity | 2023 | PT+PC | all | FarmCPU | 1 | 167 | 0 | 6.7e-06 |
| Circularity | 2023 | PT+PC | all | MLM | 1 | 167 | 0 | 2.4e-05 |
| Circularity | 2024 | PT+PC | all | BLINK | 1 | 180 | 0 | 5.9e-06 |
| Circularity | 2024 | PT+PC | all | FarmCPU | 1 | 180 | 0 | 5.9e-06 |
| Circularity | 2024 | PT+PC | all | MLM | 1 | 180 | 0 | 2.2e-05 |
| Circularity | combined | PT+PC | all | BLINK | 1 | 150 | 0 | 3.5e-06 |
| Circularity | combined | PT+PC | all | FarmCPU | 1 | 150 | 0 | 3.5e-06 |
| Circularity | combined | PT+PC | all | MLM | 1 | 150 | 0 | 1.5e-05 |
| Coarse-root length fraction | 2023 | PT+PC | all | BLINK | 1 | 167 | 0 | 2.5e-05 |
| Coarse-root length fraction | 2023 | PT+PC | all | FarmCPU | 1 | 167 | 0 | 2.5e-05 |
| Coarse-root length fraction | 2023 | PT+PC | all | MLM | 1 | 167 | 0 | 6.0e-05 |
| Coarse-root length fraction | 2024 | PT+PC | all | BLINK | 1 | 180 | 0 | 7.7e-05 |
| Coarse-root length fraction | 2024 | PT+PC | all | FarmCPU | 1 | 180 | 0 | 7.7e-05 |
| Coarse-root length fraction | 2024 | PT+PC | all | MLM | 1 | 180 | 0 | 1.1e-04 |
| Coarse-root length fraction | combined | PT+PC | all | BLINK | 1 | 150 | 0 | 2.8e-06 |
| Coarse-root length fraction | combined | PT+PC | all | FarmCPU | 1 | 150 | 0 | 2.8e-06 |
| Coarse-root length fraction | combined | PT+PC | all | MLM | 1 | 150 | 0 | 1.3e-05 |
| Convex area | 2023 | PT+PC | all | BLINK | 1 | 167 | 0 | 1.2e-06 |
| Convex area | 2023 | PT+PC | all | FarmCPU | 1 | 167 | 0 | 1.2e-06 |
| Convex area | 2023 | PT+PC | all | MLM | 1 | 167 | 0 | 6.1e-06 |
| Convex area | 2024 | PT+PC | all | BLINK | 1 | 180 | 0 | 1.4e-06 |
| Convex area | 2024 | PT+PC | all | FarmCPU | 1 | 180 | 0 | 1.4e-06 |
| Convex area | 2024 | PT+PC | all | MLM | 1 | 180 | 0 | 5.4e-06 |
| Convex area | combined | PT+PC | all | BLINK | 1 | 150 | 0 | 8.5e-07 |
| Convex area | combined | PT+PC | all | FarmCPU | 1 | 150 | 0 | 8.5e-07 |
| Convex area | combined | PT+PC | all | MLM | 1 | 150 | 0 | 4.3e-06 |
| Depth | 2023 | PT+PC | all | BLINK | 1 | 167 | 0 | 1.5e-05 |
| Depth | 2023 | PT+PC | all | FarmCPU | 1 | 167 | 0 | 1.5e-05 |
| Depth | 2023 | PT+PC | all | MLM | 1 | 167 | 0 | 3.8e-05 |
| Depth | 2024 | PT+PC | all | BLINK | 1 | 180 | 0 | 8.5e-07 |
| Depth | 2024 | PT+PC | all | FarmCPU | 1 | 180 | 0 | 8.5e-07 |
| Depth | 2024 | PT+PC | all | MLM | 1 | 180 | 0 | 3.7e-06 |
| Depth | combined | PT+PC | all | BLINK | 1 | 150 | 0 | 1.7e-05 |
| Depth | combined | PT+PC | all | FarmCPU | 1 | 150 | 0 | 1.7e-05 |
| Depth | combined | PT+PC | all | MLM | 1 | 150 | 0 | 5.7e-05 |
| Diameter diversity | 2023 | PT+PC | all | BLINK | 1 | 167 | 0 | 1.8e-06 |
| Diameter diversity | 2023 | PT+PC | all | FarmCPU | 1 | 167 | 0 | 1.8e-06 |
| Diameter diversity | 2023 | PT+PC | all | MLM | 1 | 167 | 0 | 8.7e-06 |
| Diameter diversity | 2024 | PT+PC | all | BLINK | 1 | 180 | 0 | 2.0e-06 |
| Diameter diversity | 2024 | PT+PC | all | FarmCPU | 1 | 180 | 0 | 2.0e-06 |
| Diameter diversity | 2024 | PT+PC | all | MLM | 1 | 180 | 0 | 3.4e-06 |
| Diameter diversity | combined | PT+PC | all | BLINK | 1 | 150 | 0 | 3.7e-06 |
| Diameter diversity | combined | PT+PC | all | FarmCPU | 1 | 150 | 0 | 3.7e-06 |
| Diameter diversity | combined | PT+PC | all | MLM | 1 | 150 | 0 | 3.1e-05 |
| Fine-root length fraction | 2023 | PT+PC | all | BLINK | 1 | 167 | 0 | 3.4e-06 |
| Fine-root length fraction | 2023 | PT+PC | all | FarmCPU | 1 | 167 | 0 | 3.4e-06 |
| Fine-root length fraction | 2023 | PT+PC | all | MLM | 1 | 167 | 0 | 1.4e-05 |
| Fine-root length fraction | 2024 | PT+PC | all | BLINK | 1 | 180 | 0 | 7.7e-06 |
| Fine-root length fraction | 2024 | PT+PC | all | FarmCPU | 1 | 180 | 0 | 7.7e-06 |
| Fine-root length fraction | 2024 | PT+PC | all | MLM | 1 | 180 | 0 | 2.4e-05 |
| Fine-root length fraction | combined | PT+PC | all | BLINK | 1 | 150 | 0 | 1.1e-06 |
| Fine-root length fraction | combined | PT+PC | all | FarmCPU | 1 | 150 | 0 | 1.1e-06 |
| Fine-root length fraction | combined | PT+PC | all | MLM | 1 | 150 | 0 | 1.1e-05 |
| Fixed-weight index | combined | PT+PC | all | BLINK | 1 | 150 | 0 | 1.1e-05 |
| Fixed-weight index | combined | PT+PC | all | FarmCPU | 1 | 150 | 0 | 1.1e-05 |
| Fixed-weight index | combined | PT+PC | all | MLM | 1 | 150 | 0 | 5.2e-05 |
| Fixed-weight index | combined Determinate | PC | Determinate | BLINK | 1 | 35 | 0 | 1.6e-06 |
| Fixed-weight index | combined Determinate | PC | Determinate | FarmCPU | 1 | 35 | 0 | 2.3e-06 |
| Fixed-weight index | combined Determinate | PC | Determinate | MLM | 1 | 35 | 0 | 1.0e-03 |
| Fixed-weight index | combined Indeterminate | PC | Indeterminate | BLINK | 1 | 115 | 0 | 1.0e-06 |
| Fixed-weight index | combined Indeterminate | PC | Indeterminate | FarmCPU | 1 | 115 | 0 | 1.0e-06 |
| Fixed-weight index | combined Indeterminate | PC | Indeterminate | MLM | 1 | 115 | 0 | 9.5e-06 |
| Gap index | 2023 | PT+PC | all | BLINK | 1 | 166 | 2 | 2.0e-14 |
| Gap index | 2023 | PT+PC | all | FarmCPU | 1 | 166 | 2 | 4.9e-11 |
| Gap index | 2023 | PT+PC | all | MLM | 1 | 166 | 0 | 3.6e-06 |
| Gap index | 2024 | PT+PC | all | BLINK | 1 | 180 | 0 | 9.2e-06 |
| Gap index | 2024 | PT+PC | all | FarmCPU | 1 | 180 | 0 | 9.2e-06 |
| Gap index | 2024 | PT+PC | all | MLM | 1 | 180 | 0 | 3.0e-05 |
| Gap index | combined | PT+PC | all | BLINK | 1 | 150 | 0 | 1.0e-05 |
| Gap index | combined | PT+PC | all | FarmCPU | 1 | 150 | 0 | 1.0e-05 |
| Gap index | combined | PT+PC | all | MLM | 1 | 150 | 0 | 5.8e-05 |
| Grain yield | 2023 | PT+PC | all | BLINK | 1 | 168 | 0 | 7.8e-06 |
| Grain yield | 2023 | PT+PC | all | FarmCPU | 1 | 168 | 0 | 7.8e-06 |
| Grain yield | 2023 | PT+PC | all | MLM | 1 | 168 | 0 | 1.6e-05 |
| Grain yield | 2024 | PT+PC | all | BLINK | 1 | 180 | 0 | 4.8e-06 |
| Grain yield | 2024 | PT+PC | all | FarmCPU | 1 | 180 | 0 | 4.8e-06 |
| Grain yield | 2024 | PT+PC | all | MLM | 1 | 180 | 0 | 1.4e-05 |
| Grain yield | combined | PT+PC | all | BLINK | 1 | 150 | 0 | 2.0e-05 |
| Grain yield | combined | PT+PC | all | FarmCPU | 1 | 150 | 0 | 2.0e-05 |
| Grain yield | combined | PT+PC | all | MLM | 1 | 150 | 0 | 1.0e-05 |
| Length:volume ratio | 2023 | PT+PC | all | BLINK | 1 | 166 | 0 | 1.8e-05 |
| Length:volume ratio | 2023 | PT+PC | all | FarmCPU | 1 | 166 | 0 | 1.8e-05 |
| Length:volume ratio | 2023 | PT+PC | all | MLM | 1 | 166 | 0 | 8.4e-05 |
| Length:volume ratio | 2024 | PT+PC | all | BLINK | 1 | 180 | 0 | 8.4e-06 |
| Length:volume ratio | 2024 | PT+PC | all | FarmCPU | 1 | 180 | 0 | 8.4e-06 |
| Length:volume ratio | 2024 | PT+PC | all | MLM | 1 | 180 | 0 | 1.9e-05 |
| Length:volume ratio | combined | PT+PC | all | BLINK | 1 | 150 | 0 | 8.0e-06 |
| Length:volume ratio | combined | PT+PC | all | FarmCPU | 1 | 150 | 0 | 8.0e-06 |
| Length:volume ratio | combined | PT+PC | all | MLM | 1 | 150 | 0 | 4.9e-05 |
| Lower allocation ratio | 2023 | PT+PC | all | BLINK | 1 | 166 | 0 | 6.0e-06 |
| Lower allocation ratio | 2023 | PT+PC | all | FarmCPU | 1 | 166 | 0 | 6.0e-06 |
| Lower allocation ratio | 2023 | PT+PC | all | MLM | 1 | 166 | 0 | 2.2e-05 |
| Lower allocation ratio | 2024 | PT+PC | all | BLINK | 1 | 179 | 0 | 2.3e-06 |
| Lower allocation ratio | 2024 | PT+PC | all | FarmCPU | 1 | 179 | 0 | 2.3e-06 |
| Lower allocation ratio | 2024 | PT+PC | all | MLM | 1 | 179 | 0 | 1.5e-05 |
| Lower allocation ratio | combined | PT+PC | all | BLINK | 1 | 150 | 0 | 7.5e-06 |
| Lower allocation ratio | combined | PT+PC | all | FarmCPU | 1 | 150 | 0 | 7.5e-06 |
| Lower allocation ratio | combined | PT+PC | all | MLM | 1 | 150 | 0 | 2.6e-05 |
| Lower root area | 2023 | PT+PC | all | BLINK | 1 | 166 | 0 | 2.9e-06 |
| Lower root area | 2023 | PT+PC | all | FarmCPU | 1 | 166 | 0 | 2.9e-06 |
| Lower root area | 2023 | PT+PC | all | MLM | 1 | 166 | 0 | 3.6e-05 |
| Lower root area | 2024 | PT+PC | all | BLINK | 1 | 180 | 0 | 4.8e-06 |
| Lower root area | 2024 | PT+PC | all | FarmCPU | 1 | 180 | 0 | 4.8e-06 |
| Lower root area | 2024 | PT+PC | all | MLM | 1 | 180 | 0 | 1.8e-05 |
| Lower root area | combined | PT+PC | all | BLINK | 1 | 150 | 0 | 4.5e-06 |
| Lower root area | combined | PT+PC | all | FarmCPU | 1 | 150 | 0 | 4.5e-06 |
| Lower root area | combined | PT+PC | all | MLM | 1 | 150 | 0 | 2.7e-05 |
| Maximum diameter | 2023 | PT+PC | all | BLINK | 1 | 167 | 0 | 1.5e-07 |
| Maximum diameter | 2023 | PT+PC | all | FarmCPU | 1 | 167 | 0 | 1.5e-07 |
| Maximum diameter | 2023 | PT+PC | all | MLM | 1 | 167 | 0 | 5.1e-06 |
| Maximum diameter | 2024 | PT+PC | all | BLINK | 1 | 180 | 0 | 6.4e-06 |
| Maximum diameter | 2024 | PT+PC | all | FarmCPU | 1 | 180 | 0 | 6.4e-06 |
| Maximum diameter | 2024 | PT+PC | all | MLM | 1 | 180 | 0 | 1.4e-05 |
| Maximum diameter | combined | PT+PC | all | BLINK | 1 | 150 | 0 | 1.5e-05 |
| Maximum diameter | combined | PT+PC | all | FarmCPU | 1 | 150 | 0 | 1.5e-05 |
| Maximum diameter | combined | PT+PC | all | MLM | 1 | 150 | 0 | 6.5e-05 |
| Maximum number of roots | 2023 | PT+PC | all | BLINK | 1 | 167 | 0 | 2.0e-05 |
| Maximum number of roots | 2023 | PT+PC | all | FarmCPU | 1 | 167 | 0 | 2.0e-05 |
| Maximum number of roots | 2023 | PT+PC | all | MLM | 1 | 167 | 0 | 4.6e-05 |
| Maximum number of roots | 2024 | PT+PC | all | BLINK | 1 | 180 | 0 | 1.4e-06 |
| Maximum number of roots | 2024 | PT+PC | all | FarmCPU | 1 | 180 | 0 | 1.4e-06 |
| Maximum number of roots | 2024 | PT+PC | all | MLM | 1 | 180 | 0 | 6.9e-06 |
| Maximum number of roots | combined | PT+PC | all | BLINK | 1 | 150 | 0 | 3.4e-05 |
| Maximum number of roots | combined | PT+PC | all | FarmCPU | 1 | 150 | 0 | 3.4e-05 |
| Maximum number of roots | combined | PT+PC | all | MLM | 1 | 150 | 0 | 5.6e-05 |
| Median diameter | 2023 | PT+PC | all | BLINK | 1 | 167 | 0 | 5.3e-07 |
| Median diameter | 2023 | PT+PC | all | FarmCPU | 1 | 167 | 0 | 5.3e-07 |
| Median diameter | 2023 | PT+PC | all | MLM | 1 | 167 | 0 | 4.7e-06 |
| Median diameter | 2024 | PT+PC | all | BLINK | 1 | 180 | 0 | 3.5e-05 |
| Median diameter | 2024 | PT+PC | all | FarmCPU | 1 | 180 | 0 | 3.5e-05 |
| Median diameter | 2024 | PT+PC | all | MLM | 1 | 180 | 0 | 5.9e-05 |
| Median diameter | combined | PT+PC | all | BLINK | 1 | 150 | 0 | 1.7e-06 |
| Median diameter | combined | PT+PC | all | FarmCPU | 1 | 150 | 0 | 1.7e-06 |
| Median diameter | combined | PT+PC | all | MLM | 1 | 150 | 0 | 9.1e-06 |
| Median number of roots | 2023 | PT+PC | all | BLINK | 1 | 167 | 0 | 1.8e-06 |
| Median number of roots | 2023 | PT+PC | all | FarmCPU | 1 | 167 | 0 | 1.8e-06 |
| Median number of roots | 2023 | PT+PC | all | MLM | 1 | 167 | 0 | 9.4e-06 |
| Median number of roots | 2024 | PT+PC | all | BLINK | 1 | 180 | 0 | 2.9e-07 |
| Median number of roots | 2024 | PT+PC | all | FarmCPU | 1 | 180 | 0 | 2.9e-07 |
| Median number of roots | 2024 | PT+PC | all | MLM | 1 | 180 | 0 | 2.3e-06 |
| Median number of roots | combined | PT+PC | all | BLINK | 1 | 150 | 0 | 4.8e-06 |
| Median number of roots | combined | PT+PC | all | FarmCPU | 1 | 150 | 0 | 4.8e-06 |
| Median number of roots | combined | PT+PC | all | MLM | 1 | 150 | 0 | 2.1e-05 |
| Medium angle frequency | 2023 | PT+PC | all | BLINK | 1 | 167 | 0 | 1.3e-05 |
| Medium angle frequency | 2023 | PT+PC | all | FarmCPU | 1 | 167 | 0 | 1.3e-05 |
| Medium angle frequency | 2023 | PT+PC | all | MLM | 1 | 167 | 0 | 2.9e-05 |
| Medium angle frequency | 2024 | PT+PC | all | BLINK | 1 | 179 | 0 | 1.2e-05 |
| Medium angle frequency | 2024 | PT+PC | all | FarmCPU | 1 | 179 | 0 | 1.2e-05 |
| Medium angle frequency | 2024 | PT+PC | all | MLM | 1 | 179 | 0 | 2.6e-05 |
| Medium angle frequency | combined | PT+PC | all | BLINK | 1 | 150 | 0 | 2.3e-06 |
| Medium angle frequency | combined | PT+PC | all | FarmCPU | 1 | 150 | 0 | 2.3e-06 |
| Medium angle frequency | combined | PT+PC | all | MLM | 1 | 150 | 0 | 9.7e-06 |
| Network area | 2023 | PT+PC | all | BLINK | 1 | 167 | 0 | 2.8e-06 |
| Network area | 2023 | PT+PC | all | FarmCPU | 1 | 167 | 0 | 2.8e-06 |
| Network area | 2023 | PT+PC | all | MLM | 1 | 167 | 0 | 2.2e-05 |
| Network area | 2024 | PT+PC | all | BLINK | 1 | 180 | 0 | 1.1e-06 |
| Network area | 2024 | PT+PC | all | FarmCPU | 1 | 180 | 0 | 1.1e-06 |
| Network area | 2024 | PT+PC | all | MLM | 1 | 180 | 0 | 3.7e-06 |
| Network area | combined | PT+PC | all | BLINK | 1 | 150 | 0 | 1.0e-05 |
| Network area | combined | PT+PC | all | FarmCPU | 1 | 150 | 0 | 1.0e-05 |
| Network area | combined | PT+PC | all | MLM | 1 | 150 | 0 | 4.3e-05 |
| Number of holes | 2023 | PT+PC | all | BLINK | 1 | 167 | 1 | 2.1e-09 |
| Number of holes | 2023 | PT+PC | all | FarmCPU | 1 | 167 | 0 | 3.3e-07 |
| Number of holes | 2023 | PT+PC | all | MLM | 1 | 167 | 0 | 2.4e-06 |
| Number of holes | 2024 | PT+PC | all | BLINK | 1 | 180 | 0 | 2.2e-07 |
| Number of holes | 2024 | PT+PC | all | FarmCPU | 1 | 180 | 0 | 2.2e-07 |
| Number of holes | 2024 | PT+PC | all | MLM | 1 | 180 | 0 | 2.0e-06 |
| Number of holes | combined | PT+PC | all | BLINK | 1 | 150 | 0 | 3.2e-06 |
| Number of holes | combined | PT+PC | all | FarmCPU | 1 | 150 | 0 | 3.2e-06 |
| Number of holes | combined | PT+PC | all | MLM | 1 | 150 | 0 | 1.7e-05 |
| Perimeter | 2023 | PT+PC | all | BLINK | 1 | 167 | 0 | 4.5e-07 |
| Perimeter | 2023 | PT+PC | all | FarmCPU | 1 | 167 | 0 | 4.5e-07 |
| Perimeter | 2023 | PT+PC | all | MLM | 1 | 167 | 0 | 3.7e-06 |
| Perimeter | 2024 | PT+PC | all | BLINK | 1 | 179 | 0 | 1.8e-06 |
| Perimeter | 2024 | PT+PC | all | FarmCPU | 1 | 179 | 0 | 1.8e-06 |
| Perimeter | 2024 | PT+PC | all | MLM | 1 | 179 | 0 | 9.3e-06 |
| Perimeter | combined | PT+PC | all | BLINK | 1 | 150 | 0 | 2.1e-05 |
| Perimeter | combined | PT+PC | all | FarmCPU | 1 | 150 | 0 | 2.1e-05 |
| Perimeter | combined | PT+PC | all | MLM | 1 | 150 | 0 | 4.8e-05 |
| Root tips | 2023 | PT+PC | all | BLINK | 1 | 167 | 0 | 1.1e-05 |
| Root tips | 2023 | PT+PC | all | FarmCPU | 1 | 167 | 0 | 1.1e-05 |
| Root tips | 2023 | PT+PC | all | MLM | 1 | 167 | 0 | 3.4e-05 |
| Root tips | 2024 | PT+PC | all | BLINK | 1 | 179 | 0 | 4.1e-06 |
| Root tips | 2024 | PT+PC | all | FarmCPU | 1 | 179 | 0 | 4.1e-06 |
| Root tips | 2024 | PT+PC | all | MLM | 1 | 179 | 0 | 1.7e-05 |
| Root tips | combined | PT+PC | all | BLINK | 1 | 150 | 0 | 7.1e-06 |
| Root tips | combined | PT+PC | all | FarmCPU | 1 | 150 | 0 | 7.1e-06 |
| Root tips | combined | PT+PC | all | MLM | 1 | 150 | 0 | 3.1e-05 |
| Screened index | combined | PT+PC | all | BLINK | 1 | 150 | 0 | 2.4e-06 |
| Screened index | combined | PT+PC | all | FarmCPU | 1 | 150 | 0 | 2.4e-06 |
| Screened index | combined | PT+PC | all | MLM | 1 | 150 | 0 | 1.2e-05 |
| Screened index | combined Determinate | PC | Determinate | BLINK | 1 | 35 | 0 | 8.1e-08 |
| Screened index | combined Determinate | PC | Determinate | FarmCPU | 1 | 35 | 0 | 1.2e-07 |
| Screened index | combined Determinate | PC | Determinate | MLM | 1 | 35 | 0 | 3.4e-04 |
| Screened index | combined Indeterminate | PC | Indeterminate | BLINK | 1 | 115 | 0 | 2.2e-06 |
| Screened index | combined Indeterminate | PC | Indeterminate | FarmCPU | 1 | 115 | 0 | 2.2e-06 |
| Screened index | combined Indeterminate | PC | Indeterminate | MLM | 1 | 115 | 0 | 2.0e-05 |
| Shallow angle frequency | 2023 | PT+PC | all | BLINK | 1 | 167 | 0 | 1.5e-05 |
| Shallow angle frequency | 2023 | PT+PC | all | FarmCPU | 1 | 167 | 0 | 1.5e-05 |
| Shallow angle frequency | 2023 | PT+PC | all | MLM | 1 | 167 | 0 | 3.3e-05 |
| Shallow angle frequency | 2024 | PT+PC | all | BLINK | 1 | 180 | 0 | 1.6e-05 |
| Shallow angle frequency | 2024 | PT+PC | all | FarmCPU | 1 | 180 | 0 | 1.6e-05 |
| Shallow angle frequency | 2024 | PT+PC | all | MLM | 1 | 180 | 0 | 4.2e-05 |
| Shallow angle frequency | combined | PT+PC | all | BLINK | 1 | 150 | 0 | 8.1e-07 |
| Shallow angle frequency | combined | PT+PC | all | FarmCPU | 1 | 150 | 0 | 8.1e-07 |
| Shallow angle frequency | combined | PT+PC | all | MLM | 1 | 150 | 0 | 5.6e-06 |
| Solidity | 2023 | PT+PC | all | BLINK | 1 | 166 | 0 | 6.8e-06 |
| Solidity | 2023 | PT+PC | all | FarmCPU | 1 | 166 | 0 | 6.8e-06 |
| Solidity | 2023 | PT+PC | all | MLM | 1 | 166 | 0 | 2.0e-05 |
| Solidity | 2024 | PT+PC | all | BLINK | 1 | 180 | 0 | 1.7e-05 |
| Solidity | 2024 | PT+PC | all | FarmCPU | 1 | 180 | 0 | 1.7e-05 |
| Solidity | 2024 | PT+PC | all | MLM | 1 | 180 | 0 | 3.2e-05 |
| Solidity | combined | PT+PC | all | BLINK | 1 | 150 | 0 | 1.6e-05 |
| Solidity | combined | PT+PC | all | FarmCPU | 1 | 150 | 0 | 1.6e-05 |
| Solidity | combined | PT+PC | all | MLM | 1 | 150 | 0 | 1.2e-05 |
| Steep angle frequency | 2023 | PT+PC | all | BLINK | 1 | 167 | 1 | 3.1e-10 |
| Steep angle frequency | 2023 | PT+PC | all | FarmCPU | 1 | 167 | 0 | 8.6e-07 |
| Steep angle frequency | 2023 | PT+PC | all | MLM | 1 | 167 | 0 | 5.6e-06 |
| Steep angle frequency | 2024 | PT+PC | all | BLINK | 1 | 180 | 0 | 1.3e-05 |
| Steep angle frequency | 2024 | PT+PC | all | FarmCPU | 1 | 180 | 0 | 1.3e-05 |
| Steep angle frequency | 2024 | PT+PC | all | MLM | 1 | 180 | 0 | 4.3e-05 |
| Steep angle frequency | combined | PT+PC | all | BLINK | 1 | 150 | 0 | 6.6e-06 |
| Steep angle frequency | combined | PT+PC | all | FarmCPU | 1 | 150 | 0 | 6.6e-06 |
| Steep angle frequency | combined | PT+PC | all | MLM | 1 | 150 | 0 | 2.8e-05 |
| Surface area | 2023 | PT+PC | all | BLINK | 1 | 167 | 0 | 6.5e-06 |
| Surface area | 2023 | PT+PC | all | FarmCPU | 1 | 167 | 0 | 6.5e-06 |
| Surface area | 2023 | PT+PC | all | MLM | 1 | 167 | 0 | 4.0e-05 |
| Surface area | 2024 | PT+PC | all | BLINK | 1 | 180 | 0 | 1.1e-06 |
| Surface area | 2024 | PT+PC | all | FarmCPU | 1 | 180 | 0 | 1.1e-06 |
| Surface area | 2024 | PT+PC | all | MLM | 1 | 180 | 0 | 3.2e-06 |
| Surface area | combined | PT+PC | all | BLINK | 1 | 150 | 0 | 1.9e-05 |
| Surface area | combined | PT+PC | all | FarmCPU | 1 | 150 | 0 | 1.9e-05 |
| Surface area | combined | PT+PC | all | MLM | 1 | 150 | 0 | 6.7e-05 |
| Total root length | 2023 | PT+PC | all | BLINK | 1 | 167 | 0 | 9.5e-07 |
| Total root length | 2023 | PT+PC | all | FarmCPU | 1 | 167 | 0 | 9.5e-07 |
| Total root length | 2023 | PT+PC | all | MLM | 1 | 167 | 0 | 5.4e-06 |
| Total root length | 2024 | PT+PC | all | BLINK | 1 | 180 | 1 | 1.4e-09 |
| Total root length | 2024 | PT+PC | all | FarmCPU | 1 | 180 | 0 | 1.2e-07 |
| Total root length | 2024 | PT+PC | all | MLM | 1 | 180 | 0 | 1.4e-06 |
| Total root length | combined | PT+PC | all | BLINK | 1 | 150 | 0 | 4.1e-05 |
| Total root length | combined | PT+PC | all | FarmCPU | 1 | 150 | 0 | 4.1e-05 |
| Total root length | combined | PT+PC | all | MLM | 1 | 150 | 0 | 1.0e-04 |
| Volume | 2023 | PT+PC | all | BLINK | 1 | 166 | 0 | 2.4e-05 |
| Volume | 2023 | PT+PC | all | FarmCPU | 1 | 166 | 0 | 2.4e-05 |
| Volume | 2023 | PT+PC | all | MLM | 1 | 166 | 0 | 1.6e-04 |
| Volume | 2024 | PT+PC | all | BLINK | 1 | 180 | 0 | 1.6e-06 |
| Volume | 2024 | PT+PC | all | FarmCPU | 1 | 180 | 0 | 1.6e-06 |
| Volume | 2024 | PT+PC | all | MLM | 1 | 180 | 0 | 6.7e-06 |
| Volume | combined | PT+PC | all | BLINK | 1 | 150 | 0 | 1.2e-05 |
| Volume | combined | PT+PC | all | FarmCPU | 1 | 150 | 0 | 1.2e-05 |
| Volume | combined | PT+PC | all | MLM | 1 | 150 | 0 | 5.0e-05 |
| Width | 2023 | PT+PC | all | BLINK | 1 | 167 | 0 | 9.7e-07 |
| Width | 2023 | PT+PC | all | FarmCPU | 1 | 167 | 0 | 9.7e-07 |
| Width | 2023 | PT+PC | all | MLM | 1 | 167 | 0 | 4.5e-06 |
| Width | 2024 | PT+PC | all | BLINK | 1 | 180 | 0 | 3.7e-06 |
| Width | 2024 | PT+PC | all | FarmCPU | 1 | 180 | 0 | 3.7e-06 |
| Width | 2024 | PT+PC | all | MLM | 1 | 180 | 0 | 1.2e-05 |
| Width | combined | PT+PC | all | BLINK | 1 | 150 | 0 | 2.3e-05 |
| Width | combined | PT+PC | all | FarmCPU | 1 | 150 | 0 | 2.3e-05 |
| Width | combined | PT+PC | all | MLM | 1 | 150 | 0 | 9.2e-05 |
| Width:depth ratio | 2023 | PT+PC | all | BLINK | 1 | 166 | 0 | 1.0e-06 |
| Width:depth ratio | 2023 | PT+PC | all | FarmCPU | 1 | 166 | 0 | 1.0e-06 |
| Width:depth ratio | 2023 | PT+PC | all | MLM | 1 | 166 | 0 | 7.2e-06 |
| Width:depth ratio | 2024 | PT+PC | all | BLINK | 1 | 180 | 0 | 5.2e-05 |
| Width:depth ratio | 2024 | PT+PC | all | FarmCPU | 1 | 180 | 5 | 2.5e-11 |
| Width:depth ratio | 2024 | PT+PC | all | MLM | 1 | 180 | 0 | 9.9e-06 |
| Width:depth ratio | combined | PT+PC | all | BLINK | 1 | 150 | 0 | 1.4e-05 |
| Width:depth ratio | combined | PT+PC | all | FarmCPU | 1 | 150 | 0 | 1.4e-05 |
| Width:depth ratio | combined | PT+PC | all | MLM | 1 | 150 | 0 | 2.3e-05 |

**(b) Lead SNPs**

| Trait | Data | Model | SNP | MAF | P | q | Carriers D/I | Sign 2023/2024 | LD block (kb) |
| --- | --- | --- | --- | --- | --- | --- | --- | --- | --- |
| Alkaloid status | 2023 | BLINK | Chr01_10993944 | 0.05 | 1.7e-12 | 1.6e-05 | 1/6 | -1/1 | 0 |
| Alkaloid status | 2023 | FarmCPU | Chr01_10993944 | 0.05 | 6.0e-12 | 1.1e-04 | 1/6 | -1/1 | 0 |
| Alkaloid status | 2023 | FarmCPU | Chr02_11846756 | 0.33 | 1.5e-09 | 3.3e-03 | 17/49 | -1/-1 | 6 |
| Alkaloid status | 2024 | BLINK | Chr02_1013604 | 0.05 | 2.6e-10 | 9.3e-04 | 0/7 | 1/1 | 42 |
| Alkaloid status | combined | BLINK | Chr01_3732211 | 0.05 | 4.8e-10 | 1.2e-03 | 2/8 | -1/-1 | 0 |
| Alkaloid status | combined | FarmCPU | Chr13_5362062 | 0.04 | 4.4e-10 | 1.6e-03 | 1/1 | -1/-1 | 0 |
| Alkaloid status | combined | FarmCPU | Chr20_14565980 | 0.45 | 8.2e-09 | 1.5e-02 | 33/58 | 1/1 | 0 |
| Average diameter | 2024 | BLINK | Chr05_7663839 | 0.08 | 3.0e-11 | 1.8e-04 | 1/11 | 1/1 | 1 |
| Gap index | 2023 | BLINK | Chr17_161460 | 0.08 | 2.0e-14 | 3.6e-07 | 2/12 | 1/1 | 17 |
| Gap index | 2023 | BLINK | Chr25_4700358 | 0.04 | 3.0e-10 | 9.3e-04 | 1/1 | -1/1 | 0 |
| Gap index | 2023 | FarmCPU | Chr17_161460 | 0.08 | 4.9e-11 | 3.0e-04 | 2/12 | 1/1 | 17 |
| Gap index | 2023 | FarmCPU | Chr24_338686 | 0.42 | 2.6e-10 | 1.2e-03 | 17/70 | 1/-1 | 0 |
| Number of holes | 2023 | BLINK | Chr20_2288449 | 0.04 | 2.1e-09 | 4.2e-03 | 0/1 | 1/-1 | 0 |
| Steep angle frequency | 2023 | BLINK | Chr22_215371 | 0.34 | 3.1e-10 | 9.3e-04 | 9/57 | -1/-1 | 199 |
| Total root length | 2024 | BLINK | Chr11_12890880 | 0.10 | 1.4e-09 | 3.1e-03 | 5/15 | 1/-1 | 0 |
| Width:depth ratio | 2024 | FarmCPU | Chr22_5634053 | 0.43 | 2.5e-11 | 2.3e-04 | 34/49 | -1/-1 | 0 |
| Width:depth ratio | 2024 | FarmCPU | Chr25_3130629 | 0.50 | 5.3e-10 | 1.6e-03 | 41/56 | 1/-1 | 0 |
| Width:depth ratio | 2024 | FarmCPU | Chr18_18486956 | 0.04 | 7.5e-10 | 2.0e-03 | 1/4 | 1/1 | 0 |
| Width:depth ratio | 2024 | FarmCPU | Chr22_10868661 | 0.44 | 7.0e-09 | 1.4e-02 | 15/69 | -1/-1 | 3665 |
| Width:depth ratio | 2024 | FarmCPU | Chr14_6030389 | 0.09 | 1.2e-08 | 2.0e-02 | 9/6 | -1/-1 | 1115 |

D/I, determinate/indeterminate carriers of the minor allele.

**Table S10.** Root trait screening: result of each criterion for the 31 root traits (a); number of traits passing under unadjusted and adjusted stability tests (b); traits passing at rG cutoffs from 0 to 0.7 (c).

**(a) Criteria**

| Trait | Stability (gate 1) | Grain yield (gate 2) | Not redundant (gate 3) | Literature rationale (gate 4) | Outcome |
| --- | --- | --- | --- | --- | --- |
| Maximum number of roots | true | true |  | false | Stable, no service rationale |
| Root tips | true | true |  | false | Stable, no service rationale |
| Number of holes | true | true |  | false | Stable, no service rationale |
| Total root length | false | true |  | true | Season-specific or weak |
| Perimeter | false | true |  | false | Season-specific or weak |
| Width:depth ratio | false | true |  | true | Not estimable (US), CS not significant |
| Shallow angle frequency | true | true | true | true | Passed screening |
| Median number of roots | false | true |  | false | Season-specific or weak |
| Solidity | false | true |  | false | Season-specific or weak |
| Network area | false | true |  | false | Season-specific or weak |
| Width | false | true |  | false | Season-specific or weak |
| Fine-root length fraction | false | true |  | true | Season-specific or weak |
| Convex area | false | true |  | false | Season-specific or weak |
| Average orientation | true | true |  | false | Stable, no service rationale |
| Surface area | false | true |  | false | Season-specific or weak |
| Circularity | false | true |  | false | Season-specific or weak |
| Median diameter | false | true |  | true | Season-specific or weak |
| Depth | false | true |  | false | Season-specific or weak |
| Maximum diameter | false | true |  | false | Season-specific or weak |
| Lower root area | false | true |  | false | Season-specific or weak |
| Medium angle frequency | false | true |  | false | Season-specific or weak |
| Steep angle frequency | false | true |  | false | Not estimable (US), CS not significant |
| Gap index | false | true |  | true | Not estimable (US), CS not significant |
| Average hole size | false | true |  | false | Season-specific or weak |
| Volume | false | true |  | false | Season-specific or weak |
| Lower allocation ratio | false | true |  | true | Season-specific or weak |
| Coarse-root length fraction | false | true |  | false | Season-specific or weak |
| Branching intensity | false | true |  | true | Season-specific or weak |
| Length:volume ratio | false | true |  | true | Season-specific or weak |
| Average diameter | false | true |  | false | Season-specific or weak |
| Diameter diversity | false | true |  | false | Season-specific or weak |

**(b) Multiplicity**

| Rule | Stable traits | Passing all gates | Traits |
| --- | --- | --- | --- |
| BH q < 0.05 | 0 | 0 |  |
| BH q < 0.10 | 0 | 0 |  |
| unadjusted p < 0.05 | 5 | 1 | shallow_freq |

**(c) rG cutoff**

| rG cutoff | Traits | Trait names |
| --- | --- | --- |
| 0.0 | 1 | Shallow angle frequency |
| 0.1 | 1 | Shallow angle frequency |
| 0.2 | 1 | Shallow angle frequency |
| 0.3 | 1 | Shallow angle frequency |
| 0.4 | 1 | Shallow angle frequency |
| 0.5 | 1 | Shallow angle frequency |
| 0.6 | 1 | Shallow angle frequency |
| 0.7 | 1 | Shallow angle frequency |

**Table S11.** Genetic (G, a) and phenotypic (P, b) (co)variance matrices, in SD units, of the nine AESPI traits, grain yield and 100-seed weight, used to compute the Smith–Hazel coefficients (Eq. 8). Off-diagonal genetic covariances that could not be estimated were set to zero.

**(a) G**

| Trait | Total root length | Branching intensity | Shallow angle frequency | Length:volume ratio | Gap index | Lower allocation ratio | Fine-root length fraction | Width:depth ratio | Median diameter | Grain yield | 100-seed weight |
| --- | --- | --- | --- | --- | --- | --- | --- | --- | --- | --- | --- |
| Total root length | 0.158 | -0.000 | 0.063 | -0.000 | 0.000 | 0.000 | -0.017 | 0.046 | 0.035 | -0.114 | 0.041 |
| Branching intensity | -0.000 | 0.043 | 0.000 | -0.000 | 0.000 | -0.000 | 0.000 | 0.000 | -0.000 | 0.000 | 0.000 |
| Shallow angle frequency | 0.063 | 0.000 | 0.166 | -0.000 | 0.000 | 0.000 | 0.029 | 0.047 | -0.032 | 0.110 | 0.058 |
| Length:volume ratio | -0.000 | -0.000 | -0.000 | 0.043 | 0.000 | 0.000 | 0.000 | -0.000 | 0.000 | -0.000 | -0.000 |
| Gap index | 0.000 | 0.000 | 0.000 | 0.000 | 0.043 | -0.000 | -0.000 | 0.000 | -0.000 | -0.000 | -0.000 |
| Lower allocation ratio | 0.000 | -0.000 | 0.000 | 0.000 | -0.000 | 0.043 | -0.000 | -0.000 | -0.000 | -0.000 | -0.000 |
| Fine-root length fraction | -0.017 | 0.000 | 0.029 | 0.000 | -0.000 | -0.000 | 0.077 | -0.024 | -0.026 | 0.028 | 0.012 |
| Width:depth ratio | 0.046 | 0.000 | 0.047 | -0.000 | 0.000 | -0.000 | -0.024 | 0.084 | 0.029 | 0.015 | -0.014 |
| Median diameter | 0.035 | -0.000 | -0.032 | 0.000 | -0.000 | -0.000 | -0.026 | 0.029 | 0.063 | -0.040 | -0.027 |
| Grain yield | -0.114 | 0.000 | 0.110 | -0.000 | -0.000 | -0.000 | 0.028 | 0.015 | -0.040 | 0.319 | 0.060 |
| 100-seed weight | 0.041 | 0.000 | 0.058 | -0.000 | -0.000 | -0.000 | 0.012 | -0.014 | -0.027 | 0.060 | 0.274 |

**(b) P**

| Trait | Total root length | Branching intensity | Shallow angle frequency | Length:volume ratio | Gap index | Lower allocation ratio | Fine-root length fraction | Width:depth ratio | Median diameter | Grain yield | 100-seed weight |
| --- | --- | --- | --- | --- | --- | --- | --- | --- | --- | --- | --- |
| Total root length | 1.000 | -0.254 | 0.118 | 0.104 | 0.447 | 0.164 | 0.132 | 0.504 | -0.222 | -0.154 | -0.070 |
| Branching intensity | -0.254 | 1.000 | -0.068 | -0.075 | -0.402 | -0.125 | -0.103 | -0.152 | 0.269 | -0.193 | 0.226 |
| Shallow angle frequency | 0.118 | -0.068 | 1.000 | -0.199 | -0.063 | -0.000 | -0.164 | 0.359 | 0.113 | 0.217 | 0.184 |
| Length:volume ratio | 0.104 | -0.075 | -0.199 | 1.000 | 0.629 | 0.277 | 0.742 | 0.084 | -0.809 | -0.124 | -0.551 |
| Gap index | 0.447 | -0.402 | -0.063 | 0.629 | 1.000 | 0.335 | 0.518 | 0.368 | -0.713 | -0.117 | -0.563 |
| Lower allocation ratio | 0.164 | -0.125 | -0.000 | 0.277 | 0.335 | 1.000 | 0.128 | 0.176 | -0.195 | -0.061 | -0.209 |
| Fine-root length fraction | 0.132 | -0.103 | -0.164 | 0.742 | 0.518 | 0.128 | 1.000 | 0.002 | -0.813 | -0.094 | -0.474 |
| Width:depth ratio | 0.504 | -0.152 | 0.359 | 0.084 | 0.368 | 0.176 | 0.002 | 1.000 | -0.154 | -0.124 | -0.182 |
| Median diameter | -0.222 | 0.269 | 0.113 | -0.809 | -0.713 | -0.195 | -0.813 | -0.154 | 1.000 | 0.055 | 0.505 |
| Grain yield | -0.154 | -0.193 | 0.217 | -0.124 | -0.117 | -0.061 | -0.094 | -0.124 | 0.055 | 1.000 | 0.171 |
| 100-seed weight | -0.070 | 0.226 | 0.184 | -0.551 | -0.563 | -0.209 | -0.474 | -0.182 | 0.505 | 0.171 | 1.000 |

**Table S12.** Expected genetic responses (SD units) in grain yield, 100-seed weight and AESPI value along the trade-off frontier, by relative weight on the AESPI, with grain yield, 100-seed weight and the nine root traits as index traits (a). Realized cross-season responses of each selection strategy (mean z of selected accessions in the other season), with 95% bootstrap CI, 2.5th to 97.5th percentiles of 1,000 random selections and percentage of determinate accessions selected (b).

**(a) Frontier**

| Weight on AESPI | Grain yield (SD) | 100-seed weight (SD) | AESPI value | % of yield-only gain |
| --- | --- | --- | --- | --- |
| 0.00 | 0.513 | 0.143 | 0.026 | 115 |
| 0.05 | 0.513 | 0.144 | 0.026 | 115 |
| 0.10 | 0.513 | 0.145 | 0.027 | 115 |
| 0.15 | 0.513 | 0.147 | 0.027 | 115 |
| 0.20 | 0.513 | 0.148 | 0.028 | 115 |
| 0.25 | 0.513 | 0.150 | 0.029 | 115 |
| 0.30 | 0.512 | 0.152 | 0.029 | 115 |
| 0.35 | 0.512 | 0.154 | 0.030 | 115 |
| 0.40 | 0.511 | 0.157 | 0.031 | 115 |
| 0.45 | 0.511 | 0.160 | 0.032 | 115 |
| 0.50 | 0.510 | 0.163 | 0.033 | 114 |
| 0.55 | 0.508 | 0.167 | 0.035 | 114 |
| 0.60 | 0.506 | 0.172 | 0.036 | 113 |
| 0.65 | 0.502 | 0.177 | 0.038 | 113 |
| 0.70 | 0.497 | 0.184 | 0.041 | 111 |
| 0.75 | 0.489 | 0.192 | 0.044 | 110 |
| 0.80 | 0.475 | 0.201 | 0.048 | 107 |
| 0.85 | 0.451 | 0.213 | 0.053 | 101 |
| 0.90 | 0.409 | 0.224 | 0.059 | 92 |
| 0.95 | 0.331 | 0.232 | 0.065 | 74 |
| 1.00 | 0.196 | 0.224 | 0.068 | 44 |

**(b) Realized responses**

| Selected | Measured | Strategy | Response | n | Mean z | 95% CI | Random 2.5-97.5% | Determinate selected (%) |
| --- | --- | --- | --- | --- | --- | --- | --- | --- |
| 2,023 | 2,024 | Grain yield | Grain yield | 160 | 0.46 | 0.11, 0.92 | -0.30, 0.31 | 25 |
| 2,023 | 2,024 | Grain yield | 100-seed weight | 160 | -0.03 | -0.33, 0.39 | -0.31, 0.30 | 25 |
| 2,023 | 2,024 | Grain yield | AESPI | 160 | 0.00 | -0.37, 0.41 | -0.33, 0.30 | 25 |
| 2,023 | 2,024 | AESPI | Grain yield | 160 | 0.07 | -0.22, 0.38 | -0.30, 0.31 | 16 |
| 2,023 | 2,024 | AESPI | 100-seed weight | 160 | 0.28 | -0.08, 0.58 | -0.31, 0.30 | 16 |
| 2,023 | 2,024 | AESPI | AESPI | 160 | 0.39 | -0.01, 0.65 | -0.33, 0.30 | 16 |
| 2,023 | 2,024 | Composite (0.6 / 0.4) | Grain yield | 160 | 0.37 | -0.01, 0.79 | -0.30, 0.31 | 19 |
| 2,023 | 2,024 | Composite (0.6 / 0.4) | 100-seed weight | 160 | 0.09 | -0.31, 0.47 | -0.31, 0.30 | 19 |
| 2,023 | 2,024 | Composite (0.6 / 0.4) | AESPI | 160 | 0.07 | -0.33, 0.46 | -0.33, 0.30 | 19 |
| 2,023 | 2,024 | Restricted index | Grain yield | 160 | 0.17 | -0.20, 0.42 | -0.30, 0.31 | 9 |
| 2,023 | 2,024 | Restricted index | 100-seed weight | 160 | 0.49 | 0.07, 0.77 | -0.31, 0.30 | 9 |
| 2,023 | 2,024 | Restricted index | AESPI | 160 | 0.43 | -0.01, 0.72 | -0.33, 0.30 | 9 |
| 2,024 | 2,023 | Grain yield | Grain yield | 160 | 0.58 | 0.13, 1.06 | -0.30, 0.32 | 25 |
| 2,024 | 2,023 | Grain yield | 100-seed weight | 160 | 0.06 | -0.26, 0.41 | -0.31, 0.29 | 25 |
| 2,024 | 2,023 | Grain yield | AESPI | 160 | 0.06 | -0.24, 0.40 | -0.29, 0.32 | 25 |
| 2,024 | 2,023 | AESPI | Grain yield | 160 | 0.17 | -0.23, 0.58 | -0.30, 0.32 | 22 |
| 2,024 | 2,023 | AESPI | 100-seed weight | 160 | 0.25 | -0.17, 0.63 | -0.31, 0.29 | 22 |
| 2,024 | 2,023 | AESPI | AESPI | 160 | 0.36 | -0.01, 0.69 | -0.29, 0.32 | 22 |
| 2,024 | 2,023 | Composite (0.6 / 0.4) | Grain yield | 160 | 0.66 | 0.20, 0.99 | -0.30, 0.32 | 25 |
| 2,024 | 2,023 | Composite (0.6 / 0.4) | 100-seed weight | 160 | 0.14 | -0.22, 0.51 | -0.31, 0.29 | 25 |
| 2,024 | 2,023 | Composite (0.6 / 0.4) | AESPI | 160 | 0.16 | -0.17, 0.49 | -0.29, 0.32 | 25 |
| 2,024 | 2,023 | Restricted index | Grain yield | 160 | 0.11 | -0.32, 0.47 | -0.30, 0.32 | 25 |
| 2,024 | 2,023 | Restricted index | 100-seed weight | 160 | 0.21 | -0.13, 0.70 | -0.31, 0.29 | 25 |
| 2,024 | 2,023 | Restricted index | AESPI | 160 | 0.35 | -0.09, 0.66 | -0.29, 0.32 | 25 |

**Table S13.** Genomic prediction of the AESPI: five-fold cross-validation (20 repeats) by model and subset, with mean accuracy (SD), accuracy divided by √H² and selection concordance (a); prediction of 2024 BLUEs from 2023 data (b); prediction of accessions tested in only one season (c).

**(a) Cross-validation**

| Subset | Model | n | r (SD) | r/√H² | Concordance top | Concordance bottom |
| --- | --- | --- | --- | --- | --- | --- |
| Determinate | Markers + plant type | 69 | 0.01 (0.07) | 0.03 | 0.27 | 0.18 |
| Determinate | Markers only | 69 | 0.01 (0.07) | 0.03 | 0.27 | 0.18 |
| Determinate | Plant type only | 69 | -0.04 (0.13) | -0.07 | 0.19 | 0.14 |
| Indeterminate | Markers + plant type | 128 | -0.05 (0.06) | -0.09 | 0.16 | 0.22 |
| Indeterminate | Markers only | 128 | -0.05 (0.06) | -0.09 | 0.16 | 0.22 |
| Indeterminate | Plant type only | 128 | -0.03 (0.13) | -0.05 | 0.20 | 0.21 |
| all | Markers + plant type | 197 | 0.04 (0.05) | 0.08 | 0.17 | 0.20 |
| all | Markers only | 197 | 0.09 (0.04) | 0.18 | 0.16 | 0.22 |
| all | Plant type only | 197 | -0.10 (0.06) | -0.19 | 0.18 | 0.15 |

**(b) 2023 to 2024**

| Model | n train | n test | r |
| --- | --- | --- | --- |
| GBLUP + plant type (trained 2023) | 164 | 146 | 0.07 |
| Plant type only | 164 | 146 | -0.02 |
| Own 2023 BLUE | 164 | 146 | 0.18 |

**(c) Accessions tested in one season**

| Direction | Model | n train | n test | r |
| --- | --- | --- | --- | --- |
| 2023 to 2024 | GBLUP + plant type | 164 | 33 | -0.14 |
| 2023 to 2024 | Plant type only | 164 | 33 | -0.29 |
| 2024 to 2023 | GBLUP + plant type | 179 | 18 | 0.24 |
| 2024 to 2023 | Plant type only | 179 | 18 | -0.18 |

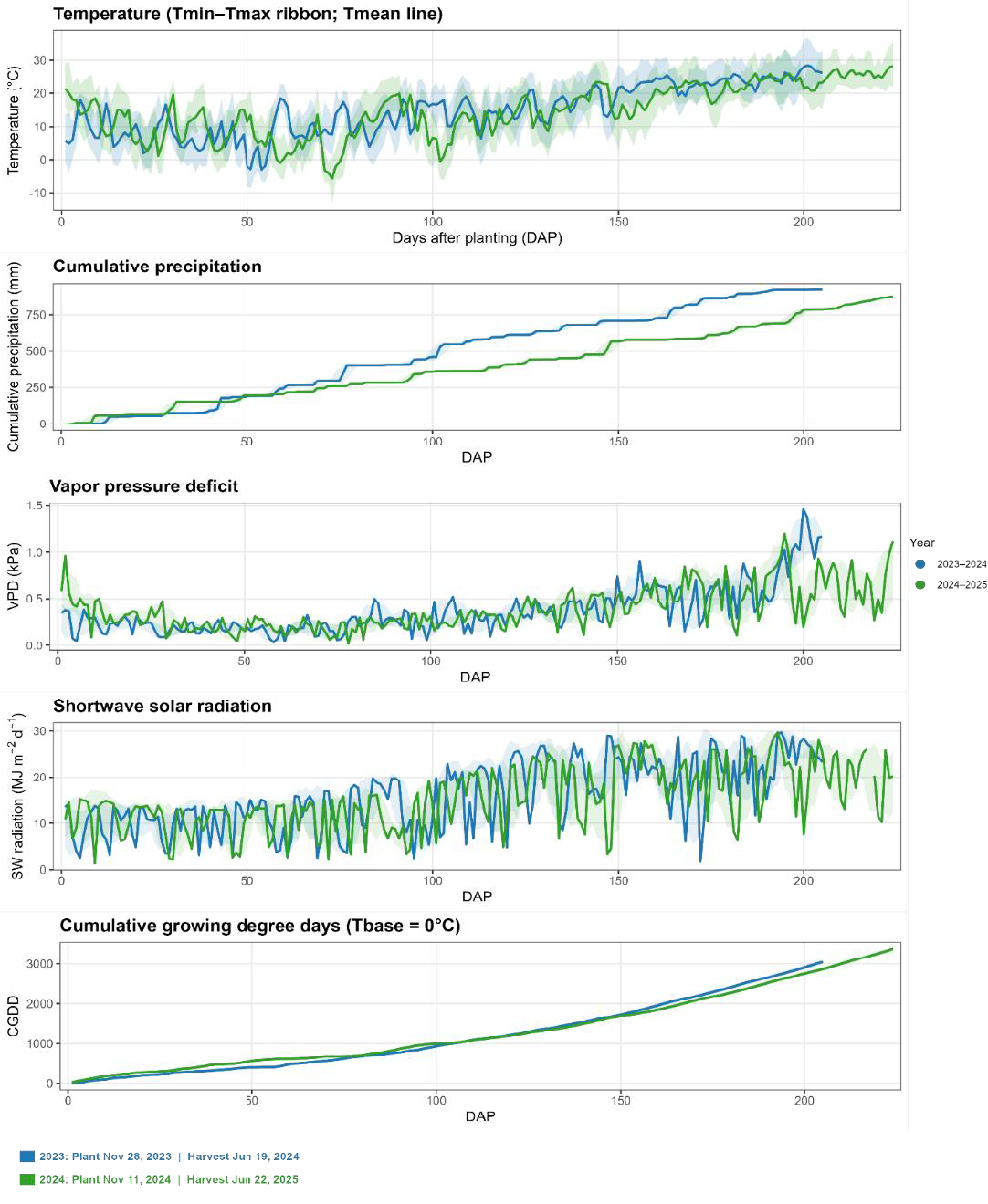

**Figure S1.** Weather at the field site during the 2023–2024 and 2024–2025 seasons from planting to harvest: daily temperature (minimum to maximum ribbon, mean line), cumulative precipitation, vapor pressure deficit, shortwave solar radiation and cumulative growing degree days (base 0 °C). Data from NASA POWER via EnvRtype (Costa-Neto et al., 2021).

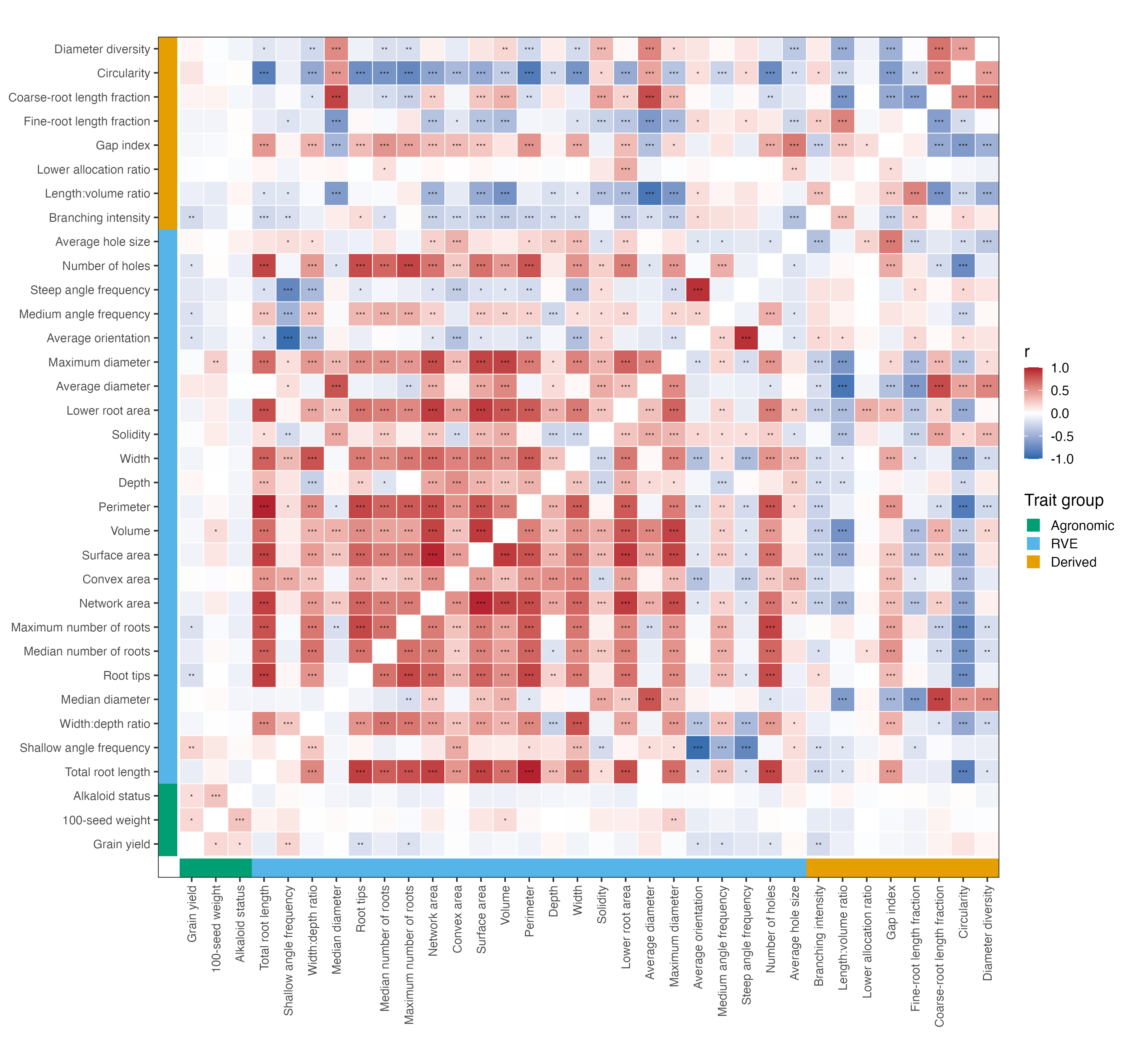

**Figure S2.** Pearson correlations among combined accession BLUEs after conditioning on plant type; layout as in Figure 3.

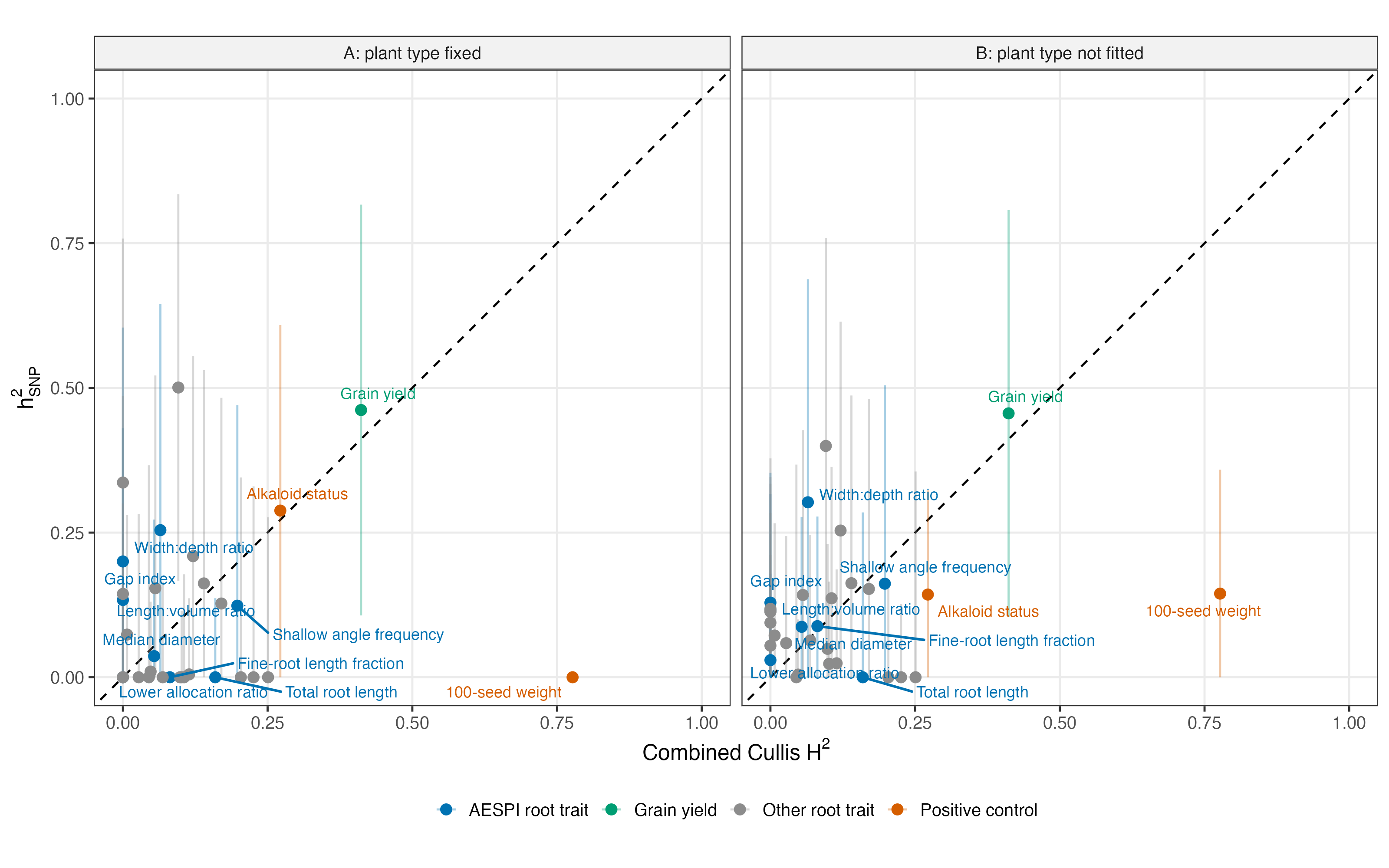

**Figure S3.** SNP-based heritability (with 95% CI) against combined Cullis H² for all traits, with plant type fixed (model A) and not fitted (model B). The dashed line is the 1:1 line.

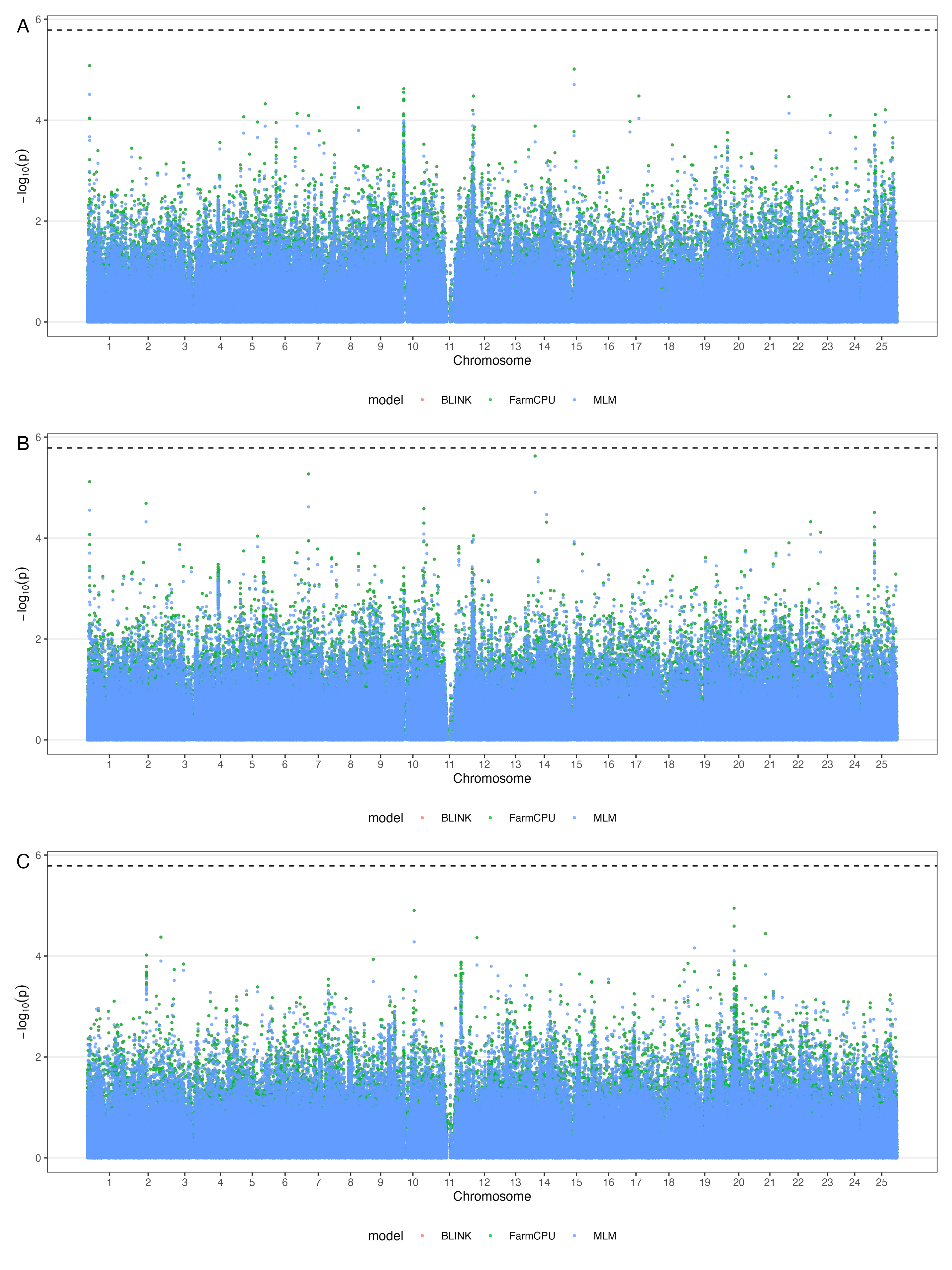

**Figure S4.** Manhattan plots of combined BLUEs for (A) the AESPI, (B) the screened index (shallow angle frequency) and (C) the earlier fixed-weight nine-trait index. Colors show the association model (MLM, FarmCPU, BLINK); the dashed line is the Meff-based Bonferroni threshold; black circles mark SNPs at q ≤ 0.05.

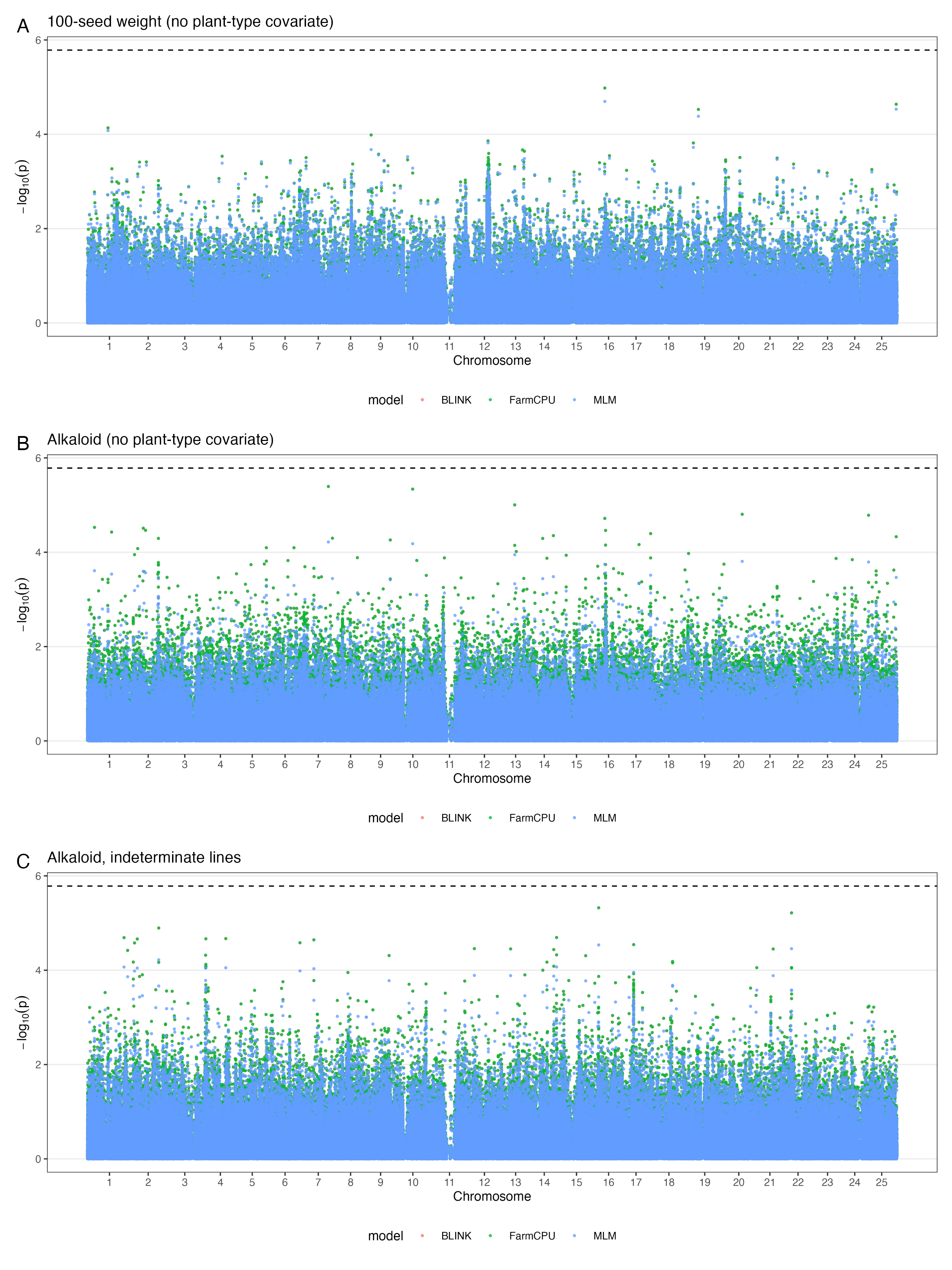

**Figure S5.** Manhattan plots of the positive-control traits: (A) 100-seed weight and (B) alkaloid status, combined BLUEs without the plant-type covariate, and (C) proportion of bitter plots within indeterminate accessions. Symbols as in Figure S4.

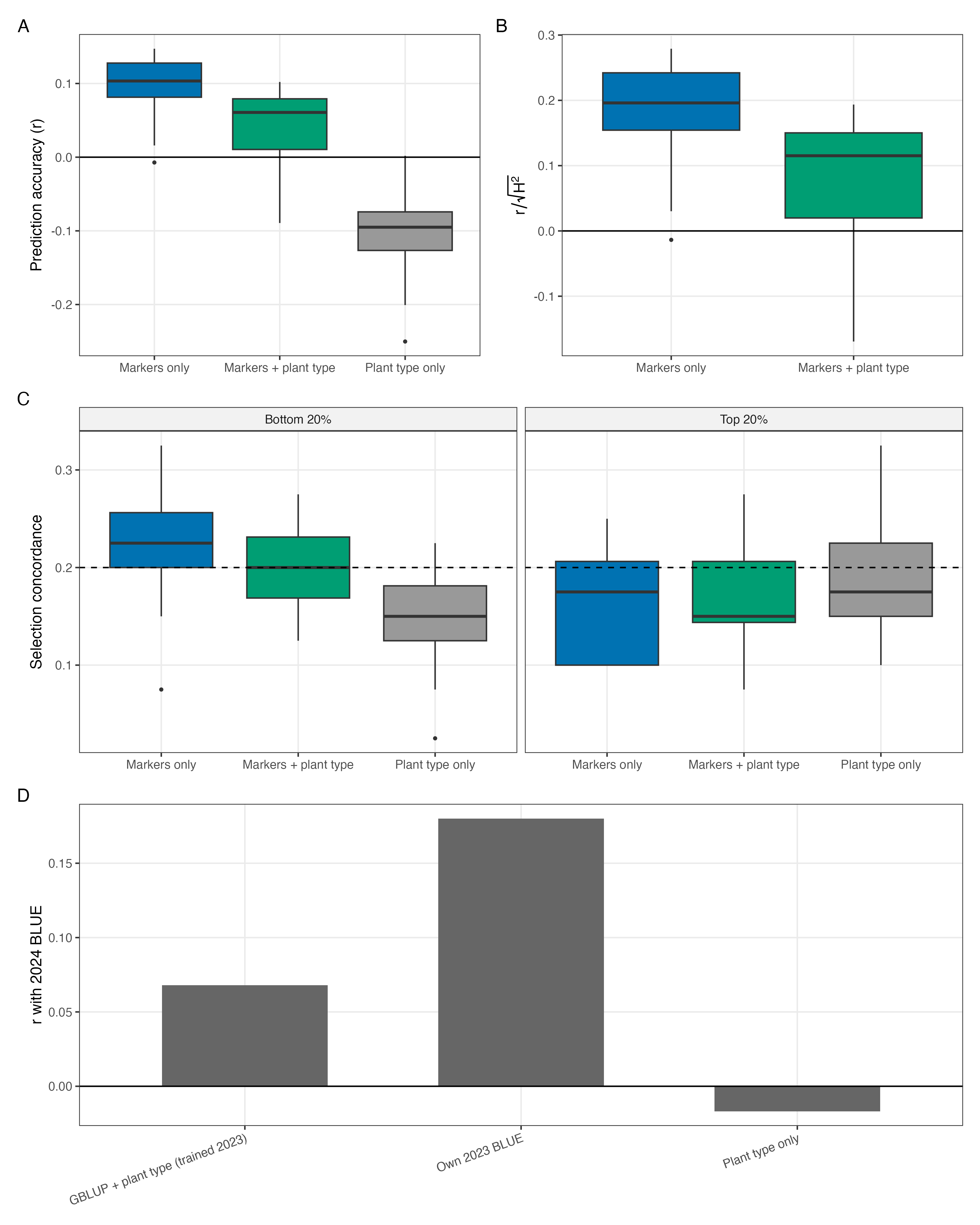

**Figure S6.** Genomic prediction of the AESPI by five-fold cross-validation (20 repeats): (A) prediction accuracy by model, (B) accuracy divided by √H², (C) selection concordance for the top and bottom 20%, with the dashed line at the 0.2 expected by chance, and (D) accuracy of predicting 2024 BLUEs from 2023 data.
